# Nanalogue-chat: executable natural-language specifications for genomics analysis

**DOI:** 10.64898/2026.12.18.775236

**Authors:** Sathish Thiyagarajan, Conrad A. Nieduszynski

## Abstract

Genomics exploration often begins with questions too tentative for dedicated tools. Nanalogue-chat translates natural-language specifications into programs combining approved genomic and file-processing operations. Programs run locally in a restricted sandbox; code and conversations are preserved. We demonstrate analyses of spliced-transcript coverage, chromatin architecture and DNA replication dynamics. With frontier models and a ∼100-fold smaller, cheaper open-weight large language model, also run locally, nanalogue-chat analyses data without invoking purpose-built software.

## Main text

Experimental data often supports questions beyond its original purpose, yet exploration frequently requires bespoke computational analyses. Even when software exists, the effort behind finding, understanding, and deploying it hinders exploration. As a result, scientifically valuable questions are left unanswered. Frontier large language models (LLMs) lower this barrier by writing code from plain-language requests, so that researchers can build bespoke analysis tools themselves^1^. But agentic exploration introduces new barriers around cost, privacy, security, reproducibility, and interpretability. The agentic era needs simple, auditable, composable, and open-source software tools which can be tailored by an agent on the fly to each user. The user must be free to choose LLMs and must not be required to know how to set up clusters or containers. After they develop and test a desired program, they must be able to execute it deterministically, i.e., without an agent. This is different from purpose-built software whose interfaces, algorithms, and outputs are well-optimised for a few use cases but do not adapt easily.

Nanalogue-chat addresses these challenges for genomic sequencing-based workflows. It exposes only basic genomic and file-processing operations, such as retrieving per-sequence modification calls or alignment metadata, rather than complete analyses. A researcher asks questions or describes analyses in a plain-language specification, and a remote or local LLM writes a new program that combines these operations—an approach in which the model acts by writing code rather than by calling tools one at a time^2,3^. Nanalogue-chat runs this program within a restricted local Monty sandbox that can reach only these operations and the user’s analysis directory, on an ordinary desktop or laptop computer (**Fig. 1A**; **Supplementary Figs. 1 and 2**; **Methods**). The generated program, execution record and conversation history are preserved, allowing analyses to be inspected, audited, shared and rerun without an LLM. When used with a locally-hosted LLM, data, derived results and generated programs do not leave the user’s computing environment (**Methods**).

**Fig. 1.**
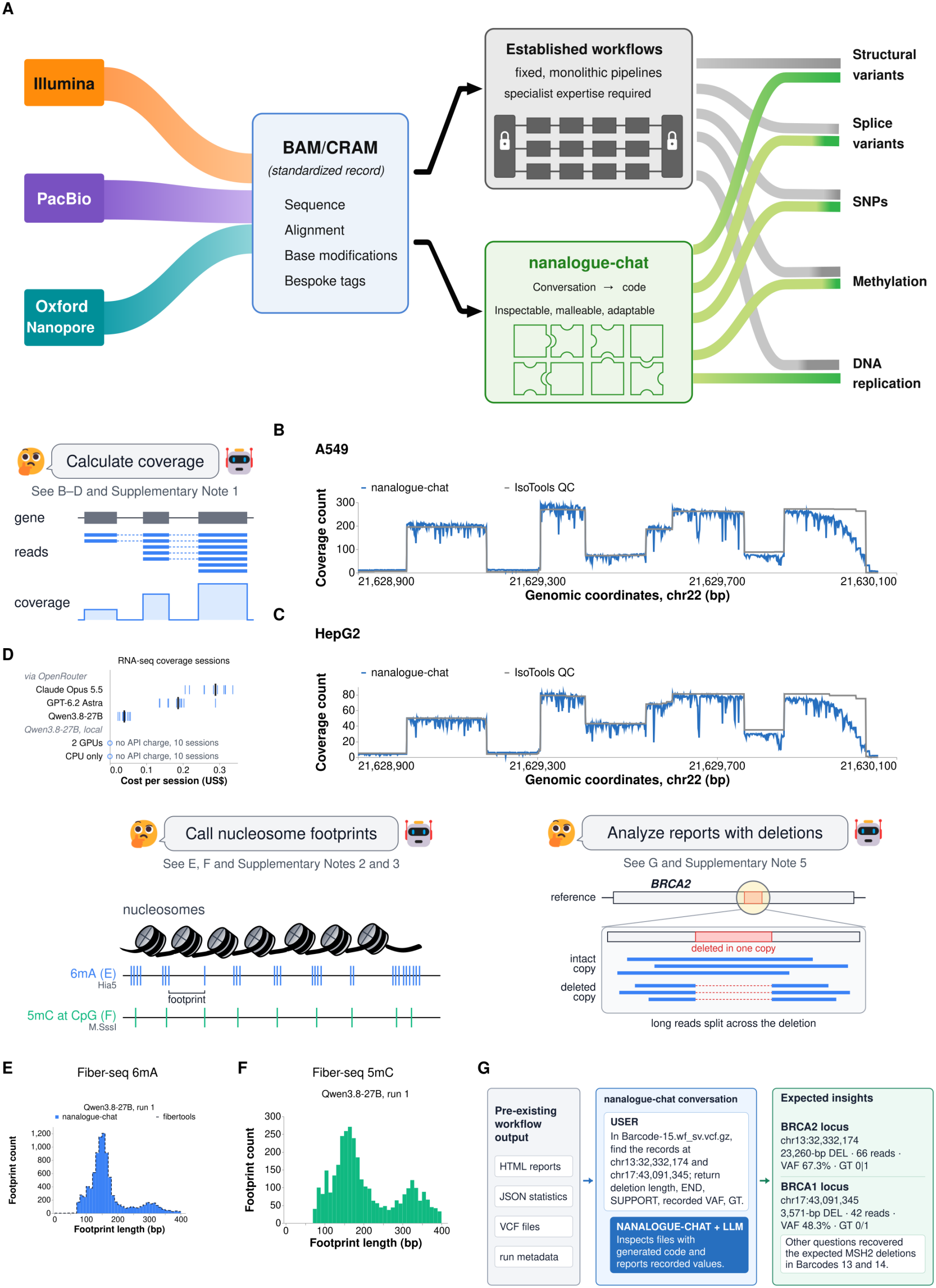
Nanalogue-chat enables natural-language exploration of sequencing data by using LLMs to compose basic genomic operations into programs that run locally in a restricted interpreter. Schematics introduce each task and cite its panels and the Supplementary Notes giving its prompts. **A**, Unlike conventional tools where interfaces, inputs and logic are fixed, nanalogue-chat allows these to be remixed by an LLM via Code Mode in a restricted sandbox, guided by a user’s instructions. The LLM is interchangeable: any capable model, remote or local, can be used. The generated code, execution results and conversational transcript are retained for inspection and independent assessment. **B**, Direct RNA-seq read coverage at the YDJC locus (chromosome 22) in A549 cells largely agrees with the IsoTools tutorial notebook^5^ exemplar. **C**, Coverage across the same locus in HepG2 cells. In B and C, solid blue and solid grey lines show coverage from nanalogue-chat-generated code and IsoTools after quality control, respectively. **D**, Cost per RNA-seq coverage session. Blue ticks show individual sessions run through OpenRouter and black ticks each model’s median, as in Supplementary Table 1. Qwen3.8-27B served locally, on a workstation with two GPUs or a virtual machine without a GPU, incurred no API charge (hollow blue circles). **E**, Distribution of footprint lengths inferred from Fiber-seq 6mA calls in a budding yeast dataset^9^ by nanalogue-chat and native fibertools on the same reads (n = 9,025 calls shorter than 400 bp for nanalogue-chat, Qwen3.8-27B-generated code; n = 9,056 for fibertools). **F**, Distribution of footprint lengths inferred from Fiber-seq 5mC calls in a budding yeast dataset^10^ by nanalogue-chat (3,423 of 4,835 calls shorter than 400 bp; Qwen3.8-27B-generated code). E and F show calls shorter than 400 bp. **G**, Summary of a nanalogue-chat session where the user interrogates compact outputs from a pre-existing hereditary-cancer workflow. In all 30 sessions across three LLMs, nanalogue-chat recovered expected deletions at the MSH2, BRCA2 and BRCA1 loci (see Supplementary Note 5).

We demonstrate how a user can guide nanalogue-chat to generate analyses comparable to pre-existing software workflows through detailed natural-language specifications. We achieve comparable performance using two frontier LLMs (GPT-6.2 Astra, Claude Opus 5.5) and a ∼100-fold smaller open-weight counterpart (Qwen3.8-27B), all used as released without fine-tuning (**Methods**; code runs, code errors, wall time and cost summarised by model and task in **Supplementary Table 1**). The tasks are: coverage across a spliced transcript, nucleosome footprinting, pre-existing workflow interrogation, single-molecule DNA-replication measurements, and, finally, DNA-methylation recovery post-replication, a task for which a purpose-built tool does not exist.

We started with calculation of sequence coverage, a fundamental operation that underlies many downstream analytical workflows, including the quantification and visualisation of transcript splicing. Using a detailed natural-language prompt, we instructed each LLM to derive coverage by directly counting aligned bases rather than invoke a dedicated coverage function (**Supplementary Note 1**). The resulting programs generated coverage profiles from A549 and HepG2 SG-NEx direct RNA-seq data that were similar to those calculated independently with IsoTools for the YDJC locus used in the SG-NEx IsoTools tutorial notebook^4–6^ (**Fig. 1B and 1C**; Pearson r = 0.942 for A549 and 0.928 for HepG2 across 1,160 positions each, GPT-6.2 Astra-generated code; cross-model results in **Supplementary Fig. 3**). Much of the remaining difference came from the quality-control step applied in the tutorial, which moved transcript start and end sites to common positions for each gene; without this step, r was 0.977 for A549 and 0.972 for HepG2 (**Methods**). Twenty-seven of thirty LLM sessions, including all ten Qwen3.8-27B sessions, reproduced the prompt-defined coverage exactly (**Supplementary Table 2**). Served locally with llama.cpp, Qwen3.8-27B reproduced the coverage exactly in nine of ten sessions on a workstation with two GPUs (median 1.7 min per session) and in ten of ten on a 16-vCPU virtual machine without a GPU (median 38.7 min). Neither local set incurred API charges, unlike sessions through OpenRouter (**Fig. 1D**). This example demonstrates how nanalogue-chat can generate inspectable, task-specific analyses from reusable functions.

Fiber-seq maps protein occupancy along individual DNA molecules by treating permeabilised nuclei with an adenine methyltransferase that marks accessible DNA with 6mA. Regions protected by nucleosomes and other DNA-bound proteins remain unmethylated and can therefore be identified as footprints in long-read sequencing data^7,8^. To assess whether nanalogue-chat could reproduce an established footprint-calling workflow without invoking a dedicated tool, we translated the fibertools nucleosome-calling procedure into a detailed natural-language prompt (**Supplementary Note 2**; **Supplementary Figs. 4 and 5**) and applied it to a 6mA-called CRAM file from a budding yeast PacBio Fiber-seq dataset^9^. The resulting footprint-length distribution was almost identical to that produced by fibertools on the same read subset, including a prominent peak near 150 bp, consistent with nucleosome-sized footprints (**Fig. 1E**). Of the generated calls, 98% were identical to a fibertools call on the same read (**Methods**). All 30 sessions across three LLMs generated code that produced identical footprint-length bin counts (**Supplementary Fig. 6**; **Supplementary Table 3**).

Natural-language analytical specifications are easily portable: we adapted the 6mA-based footprint-calling prompt to a 5mC-based Fiber-seq protocol by modifying the assay-specific methylation descriptions and probability threshold (**Supplementary Note 3**). When applied to a yeast 5mC Fiber-seq dataset^10^, labelled by M.SssI, which methylates only CpG and so marks DNA more sparsely than 6mA labelling, the generated analysis recovered a footprint-length distribution with a peak near 160 bp, consistent with nucleosome-sized footprints and with the peak obtained from 6mA-based Fiber-seq data (**Fig. 1E and 1F**; n = 3,423 calls shorter than 400 bp from 4,835 total calls over 300 reads). All 30 sessions across three LLMs again produced identical footprint-length bin counts (**Supplementary Table 3**, footnote b). For both Fiber-seq analyses, nanalogue-chat retained the generated code and complete session history (**Supplementary Note 4** and **Supplementary Figs. 4 and 7**), enabling analyses to be inspected and rerun without an LLM. Thus, exploration of data becomes accessible as the user can adapt a workflow between related sequencing assays by just editing the natural-language specification.

Nanalogue-chat exposes file-processing as well as genomic-analysis functions, so it can interrogate the outputs of existing workflows. We evaluated this capability using Oxford Nanopore Technologies’ public hereditary-cancer positive-control dataset^11^. We instructed nanalogue-chat to examine the workflow outputs, including summary reports, statistics files, variant calls and associated metadata, rather than raw sequence files. Querying these workflow products, all 30 sessions across three LLMs retrieved the expected deletions in *MSH2* and *BRCA1/2* (**Fig. 1G**; **Supplementary Note 5**; **Supplementary Table 4**).

Recent studies of DNA replication dynamics combine nucleotide-analogue labelling (BrdU/EdU) with long-read sequencing. The experimentalist tailors when and how rapidly analogues are added to cells. The goal is to analyse the ensuing patterns of analogue incorporation to reveal replication velocity, and sites of initiation and termination. There is no universal software package for this—each program is tailored to a specific experimentalist’s recipe^12–15^. The promise of LLMs is that experimentalists exploring other cell lines, organisms, growth conditions etc. are not burdened by a lack of software. We show that natural-language specifications in nanalogue-chat, written in a little more detail than a typical paper’s Methods section, produce outputs almost identical to those of these tools. This allows software adaptability.

We evaluated nanalogue-chat on a HeLa DNA replication assay in which BrdU was added to the medium in increasing steps, so later-replicated DNA carries more BrdU. Along each read, the direction of rising incorporation gives fork direction, and its minima and maxima mark initiation and termination^15^. Given a detailed natural-language specification of the analysis, all 30 independent sessions (ten per LLM) reproduced every reference call exactly (**Fig. 2A and 2B**; **Supplementary Table 5**; **Supplementary Note 6**).

**Fig. 2.**
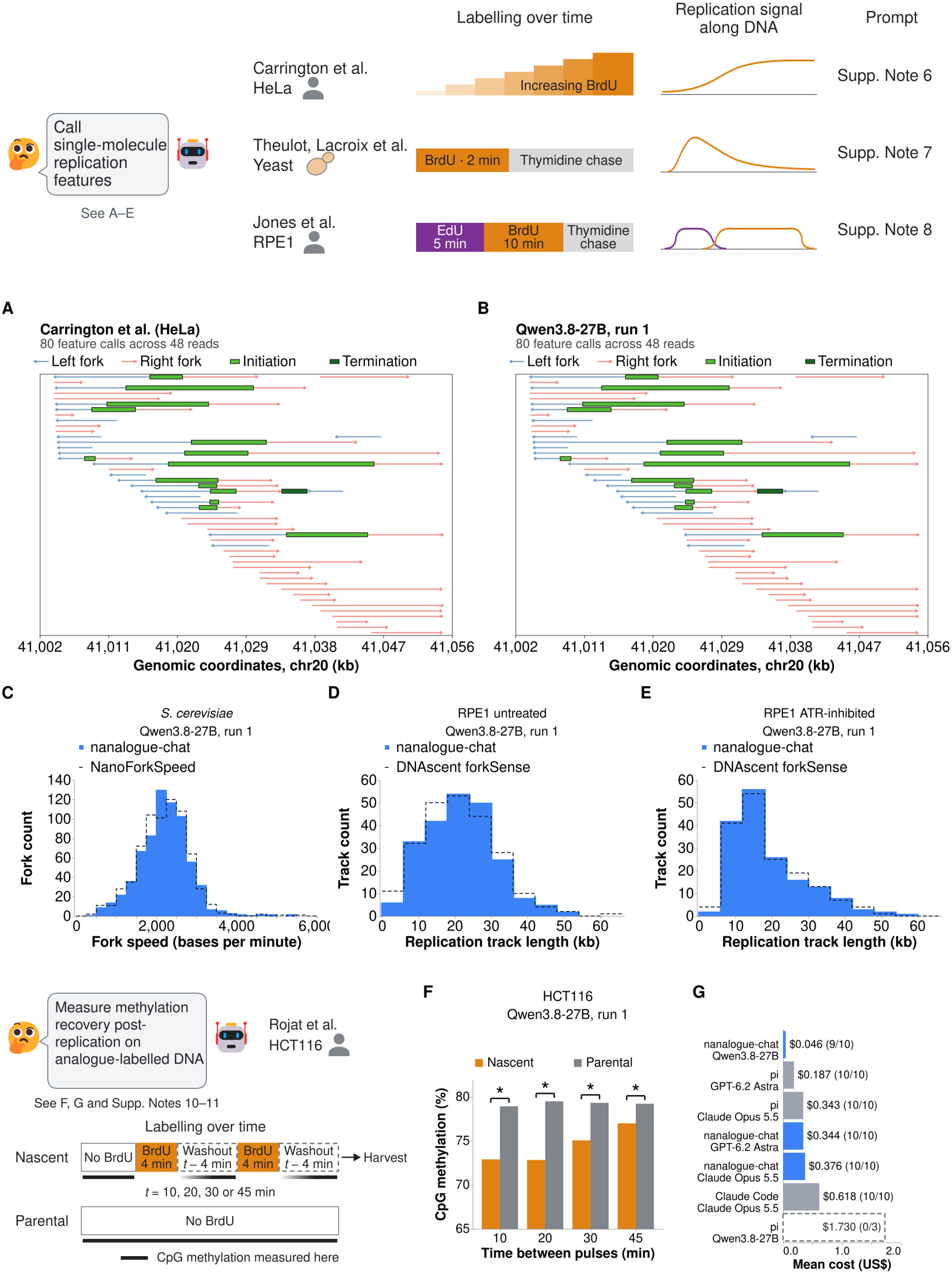
Nanalogue-chat reproduces replication-feature calls using a natural-language workflow and builds a new methylation-recovery analysis. Schematics show single-molecule replication patterns from various strategies that label newly replicated DNA; one of them allows analysis of post-replicative methylation recovery. Schematics introduce each task and cite its panels and the Supplementary Notes giving its prompts. **A**, Eighty replication features (initiations, terminations, fork tracks) at the chr20 locus in HeLa cells from Carrington *et al*.^15^. **B**, The corresponding calls produced by nanalogue-chat using a detailed prompt and Qwen3.8-27B are identical. **C**, Replication fork speeds from a simplified prompt (blue) approximating NanoForkSpeed (black dashed line) on its *S. cerevisiae* dataset^14^. Median called and reference speeds were similar (2,220 versus 2,231 bases per minute; n = 697 versus 705). Two called speeds (6,176 and 12,356 bases per minute) lie beyond the plotted range. Reference calls are the published NanoForkSpeed fork calls of Theulot, Lacroix *et al*. (Zenodo record 5958270). **D**, Replication fork track lengths from a similarly simplified nanalogue-chat prompt (blue) approximating DNAscent forkSense (black dashed line) fork calling on RPE1 cells treated with EdU/BrdU^13^. Median track lengths: called, 21.3 kb on 225 tracks using Qwen3.8-27B; reference, 21.2 kb on 235 tracks. **E**, As in D for ATR-inhibited RPE1 cells. Median track lengths: called, 15.8 kb on 169 tracks using Qwen3.8-27B; reference, 16.0 kb on 168 tracks. Reference calls are DNAscent forkSense calls on the subsampled modBAMs, restricted to alignments of at least 20 kb. **F**, Qwen3.8-27B run 1 methylation recovery in HCT116 cells. CpG methylation of nascent (orange) and parental (grey) reads from the BrdU pulse-pair dataset of Rojat *et al*.^19^, averaged over 50-kb tiles per strand and produced by nanalogue-chat, on a y-axis starting at 65%. Above each interval, a black bracket with an asterisk spans its nascent and parental bars. An asterisk marks an interval whose 95% bootstrap confidence interval of the nascent minus parental difference excludes zero; every interval does. The differences and their comparisons between intervals are shown in Supplementary Fig. 11A. **G**, Mean cost per session of each harness and model, ordered by cost. Labels show the number of sessions whose four differences lay within the 95% confidence intervals of the run in Fig. 2F. The unfilled dashed bar marks pi with Qwen3.8-27B, whose three sessions were stopped after 90 min without a result.

We next developed streamlined natural-language specifications for two additional analogue-labelling strategies used to study DNA replication dynamics. For a BrdU pulse followed by a thymidine chase in yeast, an approximate NanoForkSpeed specification was both reproducible and concordant: 29 of 30 sessions across the same three LLMs produced the same calls, which matched the reference calls^14^ with an F1 score of 0.924 (**Supplementary Fig. 8**; **Supplementary Note 7**; **Supplementary Tables 6 and 7**). The resulting fork-speed distribution was similar to that of the reference calls, with median fork speeds of 2,220 and 2,231 bases per minute, respectively (**Fig. 2C**).

We then examined sequential EdU and BrdU pulses followed by a thymidine chase in human RPE1 cells, originally analysed using DNAscent forkSense^13^. A simplified natural-language specification (**Supplementary Note 8**) identified leftward- and rightward-moving replication forks in subsampled untreated and ATR-inhibited datasets. Fifty-eight of sixty sessions across the same three LLMs produced identical calls within each condition—these yielded pooled F1 scores of 0.961 for untreated cells and 0.955 for ATR-inhibited cells when compared with DNAscent forkSense run on the same subsampled data (**Supplementary Fig. 9, Supplementary Table 8**). Median replication-track lengths from LLM-generated calls closely matched those from forkSense (untreated cells: 21.3 kb generated versus 21.2 kb; ATR-inhibited cells: 15.8 versus 16.0 kb; **Fig. 2D and 2E**). Both call sets showed a similar shortening of median track length after ATR inhibition (25.7% and 24.5%; **Supplementary Table 10**). Because the generated code is retained, it can be rerun without an LLM in the sandbox, as is or with minor edits, for example on the complete datasets (**Supplementary Note 9, Supplementary Tables 9 and 10** and **Supplementary Fig. 10**).

Together, these results demonstrate that natural-language analytical specifications can be adapted across distinct analogue-labelling schemes while maintaining high concordance with the reference software calls.

Finally, we demonstrate how nanalogue-chat can create custom tools to reuse published genomic data for a novel purpose. After replication of a section of DNA, cells re-establish CpG methylation to restore epigenetic memory. This consists of a rapid phase, in which most methylation is restored within minutes to tens of minutes, followed by a slower phase lasting hours^16,17^. Recently, this has been measured on single analogue-labelled molecules^18^. We reasoned that a published HCT116 dataset, in which cells were harvested 10–45 min after BrdU pulses, may exhibit this recovery^19^ (**Fig. 2F**).

No dedicated tool exists for this methylation-recovery analysis, so we compared the performance of three agents. We ran nanalogue-chat and pi, another model-agnostic harness, with each of the three LLMs, and Claude Code with Claude Opus 5.5. We wrote two prompts: a detailed specification for nanalogue-chat that names its functions and analytical steps (**Supplementary Note 10**), and a shorter task description for the others, which lack nanalogue-chat’s functions but can write and run code in an environment with standard bioinformatics tools (**Supplementary Note 11**). Both asked the model to classify reads as nascent or parental by their BrdU content, to measure methylation on nascent reads only in windows with less than 10% BrdU, and to compare the two read classes within 50-kb genomic tiles.

Nascent DNA was less methylated than parental DNA at every time interval (**Fig. 2F**). The difference tended to decline with time, but only at 45 minutes did it differ significantly from the difference at each of the other three intervals (**Supplementary Fig. 11A**). All results of every nanalogue-chat session with Claude Opus 5.5 or GPT-6.2 Astra, of nine of ten with Qwen3.8-27B, and of all thirty Claude Code and pi sessions with these two models lay within the 95% confidence intervals of the run in **Fig. 2F** (**Supplementary Table 11**; **Supplementary Fig. 11**). Pi with Qwen3.8-27B was the most expensive, and all three of its sessions were stopped after 90 min without a result; nanalogue-chat with the same model was the cheapest, at about a quarter of the cost of the next-cheapest configuration (**Fig. 2G**). With unrestricted code execution in their containers, models in harnesses other than nanalogue-chat chose and executed their coding strategies freely: most runs used pysam, but a pi session with GPT-6.2 Astra wrote, compiled, and ran a C++ program correctly although the prompt did not ask for this. Thus, through detailed specifications, nanalogue-chat created a new analytical tool, combining the low cost of a small open-weight model with control over how the analysis is performed.

Traditionally, exploratory analysis of genomic sequencing data has required both scientific insight and programming expertise. Exploratory questions remain constrained by the availability and accessibility of specialised software. LLMs allow analytical programs to be generated directly from natural-language descriptions. Across transcriptomic, chromatin and DNA replication datasets, nanalogue-chat produced custom analyses without invoking dedicated analysis tools and preserved code for LLM-free reruns in its sandbox. This demonstrates that users can remix and tailor specifications to their real analytical needs.

Nanalogue-chat asks users for a detailed specification rather than a loosely defined request. As a consequence, users can control as many analytical steps as they wish rather than leaving them to the agent’s discretion. This let the much smaller, cheaper open-weight Qwen3.8-27B produce the same outputs as frontier models in almost all sessions. Served locally, the Qwen model powered nanalogue-chat even without a GPU, although inference speeds are higher with one. This flexibility allows interchanging frontier and local LLMs. Such a model-agnostic approach frees users from being locked to one provider of either the LLM or the software harness around it, and institutions can run open-weight models themselves, which may lower costs and keep data on site. We anticipate that natural-language analytical specifications will become a useful complement to conventional bioinformatics software, accelerating the exploration of genomic datasets and lowering barriers to computational discovery.

## Methods

### Nanalogue-chat software and interfaces

Nanalogue-chat (*N*ucleotide and *Analogue*) comprises a Rust analytical core (https://github.com/DNAReplicationLab/nanalogue; https://crates.io/crates/nanalogue), a Node.js bridge (https://github.com/sathish-t/nanalogue-node; https://www.npmjs.com/package/@nanalogue/node) and a desktop graphical interface (https://github.com/sathish-t/nanalogue-gui); project information is available at https://www.nanalogue.com. The core package reads BAM, CRAM and SAM files and provides operations for alignment-file inspection and molecule-level modification analysis. It is intended to complement, rather than replace, established tools such as samtools and modkit. `nanalogue-node` exposes these operations to JavaScript and TypeScript applications, and `nanalogue-gui` provides a graphical interface around these functions. All reported sessions used nanalogue-gui commit `8fb5b7d`, which locks `nanalogue-node` 0.2.1 and, through it, the `nanalogue` Rust crate 0.2.0. `nanalogue-gui` also provides a chat function in which an LLM chosen by the user writes Python programs that call a fixed set of functions, and the Monty sandbox described below executes them (Supplementary Fig. 2). The LLM can be any model served through an OpenAI-compatible v1 chat-completions API, hosted remotely or locally; the reported sessions used OpenRouter or a local llama.cpp server (see Language models and providers). The functions are:

- `peek`: inspects contigs and modification types in an alignment file.
- `read_info`: retrieves per-read alignment metadata, lengths and modification counts.
- `bam_mods`: retrieves per-read modification positions and probabilities.
- `window_reads`: calculates sliding-window modification densities or their gradients.
- `seq_table`: retrieves sequences and base qualities for a genomic region, marking indels and modifications.
- `ls`: lists files in the permitted analysis directory, optionally filtered by a glob pattern.
- `read_file`: reads text files, with pagination for larger files.
- `write_file`: saves text files, overwriting only files written earlier in the same session.
- `plot_histogram`: renders pre-binned histogram data as an SVG.
- `plot_series`: renders numeric x/y data as a line or scatter SVG.
- `minimap2`: aligns query sequences to a reference and returns PAF output.
- `continue_thinking`: requests another execution round before returning the final answer to the user.

The same chat interface can also be run in the terminal using the `nanalogue-chat` command. For further details on code execution, see the *Restricted execution and capability grants* subsection below.

The graphical interface also offers workflows invoked through buttons and input fields, without using an LLM. Users can inspect sequence-level quality, view read distributions and individual reads, accept or reject per-read features and locate reads by genomic coordinate (Supplementary Fig. 1). Users may run their own programs through the same restricted runtime.

### Restricted execution and capability grants

Nanalogue-chat embeds Monty 0.0.18 (https://github.com/pydantic/monty), an experimental interpreter from Pydantic implementing a restricted subset of Python, as its execution engine for generated and user-supplied programs. In both the graphical AI Chat interface and the `nanalogue-chat` terminal command, model-generated programs are passed directly to Monty and execution results are returned to the same conversational session. Each program execution is limited in duration, memory and the number of objects the Monty interpreter allocates (sandbox allocations); a program that exceeds a limit stops with an error that is returned to the model, which can then revise its code. By default, the nanalogue-chat build used for the reported sessions (see Language models and providers) allows each execution 1,800 s, 512 MB of memory and 100 million allocations, and all executions for one user message 30 minutes in total. It allows each `read_file()` call 1 MB and each `write_file()` call 50 MB, and returns at most 200,000 records per `read_info()` call and 5,000 per `bam_mods()`, `window_reads()` or `seq_table()` call; a call that reaches its record limit returns the records read so far without an error. The footnotes of Supplementary Tables 2–8 give the limits changed for each task. Limits were raised for tasks whose inputs needed it, such as larger workflow reports or more alignment records; the human replication-feature and yeast fork-speed tasks kept allocation limits, below the current default, that had been set when the default was lower. Nanalogue-chat also uses Monty in the `nanalogue-sandbox-exec` command, which runs retained programs directly without an LLM or graphical interface.

Core Monty has no ordinary file-system, environment-variable or network access; generated programs can use only the values and functions that the host application supplies, which in nanalogue-chat are the analysis, file-processing and session-control functions listed above. Within nanalogue-chat, only files within the user-supplied analysis directory are readable and writable, and host environment variables, networking, arbitrary host executables and optional Python or JavaScript runtimes are not exposed. When using a hosted LLM, the provider can see all messages exchanged with the model, including user requests and code-execution results. If privacy is a concern, open-weight models deployed on premises can be used instead.

Nanalogue-chat’s guarantees are limited to these capability restrictions. Generated programs can read and create files only within the analysis directory, and cannot overwrite or delete files that existed before the session. The `minimap2` function runs a WebAssembly build of minimap2 inside the host application on input files that must lie within the analysis directory, rather than launching a host executable. These restrictions do not prevent prompt injection: instructions embedded in files that a program reads, such as third-party workflow outputs, reach the LLM and can influence the code it writes next, but that code remains subject to the same restrictions. Within them, injected instructions could still alter an analysis, overwrite files written earlier in the same session or, with a hosted LLM, have a program print other files from the analysis directory into messages sent to the provider, so generated code, results and transcripts still need human review. Monty’s developers have tested the interpreter through public sandbox-escape bounty rounds (https://pydantic.dev/hack-monty).

### Sessions, transcript export and code reuse

Each session comprises a fixed system prompt, an optional appended task prompt, messages from the user, code returned by the LLM and executed in the sandbox, results of that code and visible final answers. There can be several turns of code execution before a final answer is shown. The `/dump_llm_instructions` command exports this record as both HTML and plain text, including code and results shown to the model. Code can be copied from the transcript and rerun with `nanalogue-sandbox-exec` from the command line or with `/exec` in nanalogue-chat’s chat interfaces, without invoking an LLM (Supplementary Note 4 and Supplementary Fig. 7). The fixed system prompt, generated by `nanalogue-gui`, is reproduced verbatim as the first message of every retained transcript; across the OpenRouter sessions, it differed between tasks only in resource-limit values, such as the maximum bytes per file read and the code-execution time limit. It documents each function’s parameters and return values, with examples, and the Python subset that the sandbox supports. Programs can import only the `re` and `json` modules, so numerical routines that the functions do not provide, such as the total-variation-regularized derivative of Supplementary Note 6, must be written in plain Python; the statistical tests reported here were run outside nanalogue-chat. Retained code runs under the sandbox limits set for each run, including record limits per call of alignment functions such as `window_reads()` and a size limit per file read, so code written for a subsample may need minor edits, such as reading one contig at a time, and larger limits to run on a complete dataset (Supplementary Note 9).

### Language models and providers

Three models were tested in every demonstration: GPT-6.2 Astra (`openai/gpt-6.2-astra`), Claude Opus 5.5 (`anthropic/claude-opus-5.5`) and the open-weight Qwen3.8-27B (`qwen/qwen3.8-27b`), all accessed through the OpenRouter API. All models were used as released, without fine-tuning or additional training. Each model ran each task in ten independent sessions with nanalogue-chat (commit `8fb5b7d`) and, unless stated otherwise, a 262,000-token context window, a 1,800-s response timeout, at most 50 code-execution rounds per user message, provider-default sampling and the default sandbox limits given above; the footnotes of Supplementary Tables 2–8 state the settings of each task. Supplementary Table 1 gives the code runs, code errors, wall time and cost of the sessions of each model and task; per-task outcomes are reported in Supplementary Tables 2–8. When code returned an error, nanalogue-chat passed the error back to the model automatically, without user involvement. The model corrected every code error within a few attempts, usually the next one, and no session came close to the limit of code-execution rounds per user message. Few code errors came from sandbox limits; most were ordinary coding mistakes or Python features that Monty does not yet support, and most of the rest were responses that were not valid Python; Qwen3.8-27B usually wrote prose around or instead of the code, while those of the other two models were malformed code.

Qwen3.8-27B also ran the RNA-seq coverage task in ten sessions on each of two local machines, with the same nanalogue-chat build and messages, served by llama.cpp (release b12723) with speculative decoding from the model’s multi-token-prediction head and server sampling settings (temperature 1.0, top-p 0.95, top-k 20, min-p 0). One machine was a workstation with two NVIDIA RTX 5090 GPUs serving 8-bit (Q8_0) weights; the other was a 16-vCPU virtual machine with 44 GB of memory and no GPU serving 4-bit-class (Q4_K_M) weights with a 65,536-token server context and a 3,600-s response timeout. Sessions ran one at a time.

Independent sessions began with the same task specification for a given demonstration. No continuation or corrective messages were sent; a session that stopped early was recorded as it stood.

### RNA-seq coverage from natural-language prompts and comparison with IsoTools

Six SG-NEx direct RNA-seq BAM files and indexes, comprising three replicates each for A549 and HepG2 cells, were obtained from the `sg-nex-data` AWS S3 tutorial bucket^4,5^. The chromosome 22 FASTA and GTF tutorial references were obtained from the same bucket. These are from the Ensembl release 91 GRCh38 primary-assembly reference and annotation; the GTF records GRCh38.p10 (GCA_000001405.25).

Each model received the same three-message procedure in an independent session (Supplementary Note 1). First, it was asked to find the BAM files recursively, count reads overlapping the specified approximately 1.2-kb YDJC interval and write the counts to a tab-separated file. It was then asked to calculate per-base coverage for the A549 replicates by retrieving sequence in 10-bp genomic segments, discarding lowercase insertion characters and counting only A, C, G or T at each reference position; deletion characters were not counted. The segments were kept short because `seq_table` returns sequence only from reads that span the whole queried region, so a longer segment would drop every read that starts or ends inside it. Reads that start or end inside a 10-bp segment are still dropped from that segment, so coverage is undercounted near read ends. The requested outputs were a coverage TSV and SVG plot. The model repeated the calculation for HepG2 with cell-line-specific output names. Thus, each completed run generated separate coverage tables and plots for the two cell lines shown in Fig. 1B and 1C; the cross-model results are shown in Supplementary Fig. 3. Coverage was pooled across the replicates of each cell line, and one replicate supplied most of the reads in each trace: in the read counts from the first message, A549 sample 2 contributed 232 of 321 reads and HepG2 sample 1 contributed 76 of 93 reads.

RNA-seq coverage was separately calculated from the same six SG-NEx BAM files with IsoTools 0.3.4^6^. Reads were imported with `fuzzy_junction=5`, `min_mapqual=0`, `min_align_fraction=0.75`, `chimeric_mincov=2` and `min_exonic_ref_coverage=0.25`. For each cell line, support across the YDJC segment graph was summed over its three replicates. As in the SG-NEx tutorial^5^, we then added IsoTools quality-control metrics with the chromosome 22 FASTA; with its default `unify_ends=True`, this step moves transcript start and end sites to common positions within each gene. Fig. 1B and 1C show these post-QC traces; coverage computed before this step was used only to explain the remaining differences (Results).

### 6mA Fiber-seq footprint calling from natural-language prompts and comparison with fibertools

We used a budding-yeast Fiber-seq dataset that used 6mA methylation^9^. The same natural-language specification was issued to each model (Supplementary Note 2). It required three execution rounds: inspection and creation of a task record; extraction of 6mA positions; and footprint calling, validation and output. The model was required to save intermediate results and call `continue_thinking()` after each of the first two rounds.

The specification set the parameter labelled minimum nucleosome length to 75 bp, minimum combined length to 100 bp, minimum added distance to 25 bp and exclusion distance from read ends to 45 bp. In the extraction round, `bam_mods(tag=“a”)` was used to sample 0.2% of records with seed 42 and a 300-record cap. Calls with modification code `a` on adenines, or on thymidines for calls recorded on the opposite strand, and a probability of at least 128 were retained; positions not aligned to a reference position were discarded. In the calling round, the generated program applied the four priority-ordered merge cases defined verbatim in Supplementary Note 2, walked the resulting footprint calls to reject negative starts, non-positive lengths and overlaps, called MSPs between intervals labelled as nucleosomes by the algorithm and removed calls within 45 bp of either alignment boundary. Output was capped at 50,000 lines across the nucleosome and MSP BED files. Footprint-length histograms included lengths up to 400 bp in 10-bp bins (Fig. 1E; Supplementary Fig. 6).

Native fibertools footprint calls were generated from the same CRAM with fibertools-rs v0.10.1 (release binary, git commit `e9da7f8`)^8^. To align the native comparator with the prompt-derived run, read IDs were collected from the first column of the prompt-derived `m6a_data.tsv` (236 alignment records), deduplicated to 228 reads, and used to subset fibertools output after `ft add-nucleosome --ml 128`, matching the prompt’s probability threshold. `ft extract -n` was then run on the subset BAM, and the 11th-column footprint lengths, in reference coordinates, were binned into a histogram from 0–400 bp in 10-bp bins, omitting the 0-bp first and 1-bp last padding blocks that `ft extract` adds to each BED12 record. Fibertools applies a 75-bp minimum length of a nucleosome along each molecule by default, which our prompt respects as well. The resulting native distribution is overlaid with the Qwen3.8-27B run 1 histogram in Fig. 1E. Agreement in Fig. 1E was summarised as the sum of absolute per-bin count differences between the Qwen3.8-27B-derived and native histograms, expressed as a percentage of native fibertools calls. Calls were also compared read by read, counting generated intervals with the same reference start and end as a native call on the same read. On the same 228 reads, the generated program made 9,025 calls shorter than 400 bp and fibertools made 9,056. Summed over the 40 bins, the absolute differences in count totalled 59 (0.7% of fibertools calls), and 8,831 of the 9,025 generated calls (97.9%) were identical to a fibertools call on the same read.

### 5mC Fiber-seq footprint calling from natural-language prompts

We also used a 5mC Fiber-seq dataset from budding yeast. We made minor edits to the prompt above to account for this modification type change (Supplementary Note 3): modification tag `a` was changed to `m`, base and modification symbols `A`/`a` to `C`/`m`, the probability threshold from 128 to 130 and 6mA-specific file and variable names to 5mC equivalents. The input `merged_wt.bam` was derived from per-molecule methylation TSVs for 15 wild-type samples from Boltengagen *et al*.^10^, downloaded from GEO. Per-sample files were expanded and converted to modBAM with the retained scripts `expand_mod_CG_bed.py` and `convert_fiber_seq_bed_to_modBAM.sh`, using `convert_bed_to_modBAM.py` from DNAscentTools (https://github.com/DNAReplicationLab/DNAscentTools), and then sorted, indexed and merged. The adapted prompt produced the 5mC distribution shown in Fig. 1F.

### Natural-language interrogation of workflow outputs

The `hereditary_cancer_positive_control_2025.11` release from Oxford Nanopore Technologies was used in the workflow-interrogation demonstration^11^. Sixty compact analysis objects (53.9 MB) were downloaded from the public `ont-open-data` S3 analysis prefix. They comprised alignment, SNP and structural-variant reports; coverage tables; JSON statistics and parameters; VCFs and indexes; annotations; and workflow-execution metadata. Raw signal, basecalls, BAMs, methylation files and large read-level tables were excluded. The downloaded products identified the workflow as `wf-hereditary-cancer` (EPI2ME Labs agent: `epi2melabs/5.2.5`; script identifier: `70b6bf5177458beabd916e106eb0d9d1`).

Each model independently received the same 11 questions in sequence (Supplementary Note 5). Questions progressed from sequencing yield, read N50, mapping, depth, read quality, substitution and indel properties and structural-variant counts to interrogation of specific VCF records. The final questions asked the model to recover deletions documented in the ONT positive-control release: a 19,884-bp MSH2 exons 1–6 deletion in barcode 13, a 15,376-bp MSH2 exons 1–2 deletion in barcode 14, and 23,260-bp BRCA2 and 3,571-bp BRCA1 deletions in barcode 15. Each question gave the chromosome and start position of the deletion. Models were asked to report deletion sizes, supporting-read counts, variant allele fractions and genotypes. Answers were graded against the values recorded in the workflow’s statistics files and VCFs. No alignment or raw-signal file was available to the model in this demonstration (Fig. 1G).

### Replication-feature calling from a BrdU-gradient dataset in human cells

We retrieved the `HeLa.BrdU.TE.nascent.mod.bam` alignment file and, as the reference calls, the published `HeLa_TE_*.bed` calls of Carrington *et al*. from Zenodo record 10827586^15^, and indexed the BAM file with samtools. These files hold the HeLa sample that Carrington *et al*. sequenced after nCATS enrichment of four ∼50-kb regions near the *TOP1, MYC, AFF2* and *HBB* genes. We wrote the detailed procedure (Supplementary Note 6) by reverse-engineering the replication-feature analysis of Carrington *et al*., so this demonstration tests whether a model within `nanalogue-chat` can faithfully implement a published algorithm from its natural-language description. The detailed natural-language procedure had the model calculate BrdU density along each read, differentiate that density with total-variation regularization, classify fork direction, and call leftward forks, rightward forks, initiations and terminations, writing each class as a six-column BED file. The model obtained per-thymidine BrdU probabilities with `bam_mods()` and wrote the windowed densities, the total-variation-regularized derivative and its preconditioned conjugate-gradient solver in plain Python. Every model session started with the same request. We compared each generated BED file with the matching reference file by requiring exact six-column row identity within each feature class.

To build Fig. 2, we plotted every call that overlapped the half-open interval chr20:41,002,000–41,056,000 and grouped features by read. Panels A and B share one read order: reads are ordered by their leftmost call in the detailed-prompt output. BAM alignment spans were not used for ordering.

### Replication-feature calling from a BrdU pulse-chase dataset in budding yeast

We used the BT1_run4 BrdU modBAM and, as the reference calls, the published calls of Theulot, Lacroix *et al*. from Zenodo record 5958270^14^. We coordinate-sorted and indexed the megalodon `mod_mappings.bam` file. To build the reference calls, we converted the four tables in `BT1_run4_merged_NFS_data.rds` into six-column BED files of leftward forks, rightward forks, initiations and terminations, with each fork row carrying its published speed in the score column.

The simplified procedure (Supplementary Note 7) approximated NanoForkSpeed with fewer and simpler steps. In place of NanoForkSpeed’s per-thymidine signal extraction, box and Gaussian smoothing and gap masking, it computed BrdU density in sliding windows of 200 thymidines (step 100) and kept only candidate reads with at least one window at or above 0.10 and one at or below 0.02. It then excluded mitochondrial reads, smoothed across three consecutive windows, trimmed 1,250 bases from each alignment end, simplified each profile with Ramer-Douglas-Peucker (tolerance 0.10), matched background-to-rise-to-fall segment patterns and computed fork speeds with the published two-minute-pulse formula. We chose these parameters by comparing calls with the NanoForkSpeed reference calls.

Each of the three models ran the procedure in ten independent sessions, using the same initial request in every session. The reference calls contain nothing on the rDNA-10R contig, an extra contig in the mapping reference, so the evaluation, not the prompt, excluded the 74 generated calls each completed session made there (7% of its 1,046 calls), which could not be scored. Simplified window boundaries need not reproduce the coordinates of the reference calls exactly, so we matched the remaining calls to them by overlap rather than by identity. A generated call and a reference call could be paired if they belonged to the same feature class, shared contig and read identifier and overlapped by at least one base. Candidate pairs were then assigned one-to-one, greedily, in descending order of interval Jaccard index. For each feature class we computed precision, recall and F1, and we summarised each session as the unweighted mean of per-class F1 (Supplementary Tables 6 and 7). For Fig. 2C, we binned fork speeds from the displayed Qwen3.8-27B run 1 session and the reference fork speeds into 250-bases-per-minute bins. Two generated fork speeds (6,176 and 12,356 bases per minute) lay outside the displayed range.

### Replication-fork calling from an EdU/BrdU dual-pulse dataset in human cells

We used the untreated and ATR-inhibited RPE1 nanopore runs of Jones *et al*.^13^ (GEO GSE216926, ENA PRJEB80561; runs ERR13726353 and ERR13726352). In that study, cells were labelled with 50 µM EdU for 5 min and then 50 µM BrdU for 10 min before a 20-min chase with 100 µM thymidine, and the ATR-inhibited cells were treated with 10 µM VE-821 for 30 min. We basecalled each run with dorado 0.7.2 (model dna_r10.4.1_e8.2_400bps_fast@v5.0.0), which also aligned reads to the T2T-CHM13v2.0 reference genome (`GCF_009914755.1_T2T-CHM13v2.0_genomic.fna`), called analogues with DNAscent 4.0.3^13^, and randomly subsampled each condition to approximately 1 GB with samtools 1.18 (`samtools view -s` with seed 0, keeping a fraction of 0.02 of untreated and 0.04 of ATR-inhibited alignment records).

The simplified prompt (Supplementary Note 8) worked on alignments of at least 20 kb. It computed EdU and BrdU densities in non-overlapping windows of 100 thymidines, smoothed them with a 3-window moving average and labelled a window dense when its smoothed net density reached 0.4. It kept dense segments spanning at least 1,000 bases and, in segments spanning at least 5,000 bases, removed edge windows whose within-segment smoothed net density fell below 0.95 of the mean over the segment’s middle third. It then stitched same-analogue segments separated by less than 3,000 bases, paired adjacent unlike segments separated by less than 5,000 bases and split segments shared by opposing forks at their midpoint. We chose these parameters by comparing calls with the forkSense reference calls on these subsamples and on the complete datasets.

Each of the three models ran the procedure in ten independent sessions per condition, using the same initial request in every session. To produce the reference calls, we ran DNAscent 4.2.1 forkSense (commit e830fe7, `--order EdU,BrdU --markForks`) on each complete subsampled modBAM and then kept forks on alignments of at least 20 kb, the length threshold used by the prompt. We matched generated calls to these reference calls by the same-read interval-overlap pairing described above and summarised each session as F1 from counts pooled over leftward and rightward forks (Supplementary Table 8). For Fig. 2D and 2E, we computed replication track lengths as fork call end minus start and binned the Qwen3.8-27B run 1 calls and the reference calls into 11 bins of 6 kb between 0 and 66 kb. For each call set, we estimated a 95% confidence interval for the relative change in median track length between untreated and ATR-inhibited cells from 2,000 bootstrap resamples of reads.

For the complete datasets (Supplementary Note 9 and Supplementary Fig. 10), we copied the two code blocks of Qwen3.8-27B untreated session 1 verbatim into one script (its last block only printed a summary). Under the session’s sandbox limits (at most 20,000 records per `window_reads()` call and 50 MB per file read), the saved code fetches all records in a single whole-file `window_reads()` call. We therefore edited it to read one contig at a time, raise its record limit, free each contig’s records after processing and drop the unused whole-file fetch from its first block, leaving the fork-calling logic unchanged. We ran the edited script once on each complete modBAM (686,157 untreated and 310,559 ATR-inhibited alignment records) with `nanalogue-sandbox-exec`, raising its record, memory, allocation and time limits. The reference was DNAscent 4.0.3 forkSense (`--order EdU,BrdU --markOrigins --markTerminations --markForks`) run on each complete modBAM and restricted afterwards to alignments of at least 20 kb.

### Methylation recovery on BrdU-labelled nascent DNA in human cells

We used run `HCT116_IPD_R9` of Rojat et al.^19^ (ENA ERR15289397, project PRJEB90580; R9.4.1 flow cell), listed in their Supplementary Data 1. In that run, HCT116 cells received two 4-min pulses of 10 µM BrdU whose starts were 10, 20, 30 or 45 min apart and were collected the same interval after the second pulse began; after each pulse the cells were washed twice with PBS and kept in BrdU-free conditioned medium, without added thymidine; we assigned barcodes 06, 10, 11 and 12 to these intervals in the order of the two lists of Supplementary Data 1. We converted the FAST5 files to POD5, basecalled them with dorado 0.7.2 (model dna_r9.4.1_e8_sup@v3.3 with 5mCG_5hmCG@v0 modification calling), which also aligned reads to the GRCh38 no-alt analysis set, and called BrdU with DNAscent 2.0.2 `detect` on primary alignments with mapping quality at least 20 and at least 1,000 bp long, converting its output to a modBAM with BrdU under modification code T.

The nanalogue-chat prompt (Supplementary Note 10) worked on primary alignments of at least 5,000 bp on chr1–chr22, chrX and chrY, which it read one contig at a time in pages of 20,000 records. It computed BrdU density in consecutive windows of 300 BrdU calls with `window_reads()` on the BrdU modBAM and called a read nascent when its densest window reached 0.30 and at least one window was below 0.10, and parental when every window was below 0.10. It assigned each read to the 50-kb tile containing its alignment midpoint and its alignment strand, and kept parental reads only from such groups that also held nascent reads. From the methylation modBAM (`bam_mods()`, mapping quality at least 20, same alignment strand as in the BrdU modBAM), it added the 5mC and 5hmC probabilities at each CpG and counted a call as methylated at a sum of at least 192 of 255 and unmethylated below 64, skipping calls in between; in nascent reads it counted only calls inside windows of BrdU density below 0.10. Groups with at least 10 calls in both read classes were kept and weighted equally. The gap was the mean over groups of the nascent minus parental methylated fraction, with a 95% confidence interval from 2,000 bootstrap resamples of groups drawn with a linear congruential generator given in the prompt. For Supplementary Fig. 11A, we recomputed these gaps with the opposite sign from the per-tile counts that Qwen3.8-27B run 1 saved, and compared each pair of intervals by the 99.17% interval of the difference between their resampled gaps, paired by resample number (a 95% interval with Bonferroni correction for the six pairs). Each model ran the prompt in ten nanalogue-chat sessions through OpenRouter, with an 8-GB sandbox memory limit.

The coding agents received a shorter prompt (Supplementary Note 11) with the same read classes, windows, thresholds, tiles and minimum call counts, written as percentages, naming the installed software but no function or random-number generator. We ran Claude Code 2.1.332 with Claude Opus 5.5 and pi 1.6.1 with Claude Opus 5.5 or GPT-6.2 Astra through the providers’ own APIs, ten sessions each, and pi with Qwen3.8-27B through OpenRouter in three sessions stopped after 90 min. Each session ran in a fresh Docker container with Python 3.11, pysam 0.24.1, numpy, pandas, samtools 1.16.1 and modkit 0.6.4 but without nanalogue-chat, with the BAM files mounted read-only and a quota of four CPUs. Each harness kept its own system prompt, and its local state was discarded after every session.

We computed a reference table without an LLM by running the nanalogue-chat procedure as a script with `nanalogue-sandbox-exec`. A session was scored correct when each of its four gaps lay inside the reference 95% confidence interval. Token counts and costs were taken from the OpenRouter traces for nanalogue-chat and pi with Qwen3.8-27B, and from each harness’s own usage records otherwise (Supplementary Table 11).

## Data availability

Public datasets analysed in this study were obtained from their original sources: SG-NEx direct RNA-seq data from the `sg-nex-data` AWS S3 bucket^4^; budding-yeast 5mC Fiber-seq data from GEO GSE224713^10^; Oxford Nanopore Technologies’ `hereditary_cancer_positive_control_2025.11` release from the `ont-open-data` S3 bucket^11^; HeLa BrdU data and replication-feature calls from Zenodo record 10827586^15^; budding-yeast BrdU data and fork calls from Zenodo record 5958270^14^; RPE1 EdU/BrdU data from GEO GSE216926 and ENA PRJEB80561^13^; and HCT116 data from ENA project PRJEB90580^19^. The budding-yeast 6mA Fiber-seq alignment file^9^ was obtained from its authors on request; it is held in restricted-access Zenodo record 7686305. Several inputs were produced from these sources by format conversion, basecalling, modification calling, subsampling, merging etc.; these, as CRAM archives where applicable, and the source data underlying the figures are being uploaded to Zenodo (https://doi.org/10.5281/zenodo.25319231). LLM session transcripts, files written during each session, OpenRouter request traces and coding-harness event streams are available at Hugging Face (https://doi.org/10.57967/hf/12555; https://huggingface.co/datasets/hfofsat/nanalogue-chat-genomics-traces) under a CC BY 4.0 licence.

## Code availability

Nanalogue-chat is distributed as part of nanalogue-gui (https://github.com/sathish-t/nanalogue-gui), built on nanalogue-node (https://github.com/sathish-t/nanalogue-node; https://www.npmjs.com/package/@nanalogue/node) and the nanalogue Rust crate (https://github.com/DNAReplicationLab/nanalogue; https://crates.io/crates/nanalogue), all under the MIT licence. All reported sessions used nanalogue-gui commit `8fb5b7d`. This commit, together with the code used for analyses, benchmark evaluation and figure generation, is being uploaded to Zenodo (https://doi.org/10.5281/zenodo.25319231).

## Generative AI usage

Generative AI tools assisted in writing the analysis and figure-generation code, including the code that draws the schematics, and were used to write and edit text. The authors reviewed and approved these changes.

## Acknowledgements

We thank Julian Blow, Eduardo de la Vega, Wilfried Haerty, Angela Man, Nerea Murugarren, Jasmine Percival and Łukasz Sitko for helpful discussions. This work was supported by the Biotechnology and Biological Sciences Research Council (BBSRC), part of UK Research and Innovation, through the Core Capability Grant BB/CCG2220/1 at the Earlham Institute and the Earlham Institute Strategic Programme Grant Cellular Genomics BBX011070/1 and its constituent work packages BBS/E/ER/230001B (CellGen WP2 Consequences of somatic genome variation on traits). The work was also supported by the following response-mode project grants: BB/W006014/1 (Single molecule detection of DNA replication errors) and BB/Y00549X/1 (Single molecule analysis of Human DNA replication). This research was supported in part by NBI Research Computing through use of the High-Performance Computing system and Isilon storage. The thinking-face and robot emoji in Figs. 1 and 2 are Microsoft Fluent Emoji (https://github.com/microsoft/fluentui-emoji), copyright Microsoft Corporation, used under the MIT License.

## Author contributions

ST and CAN conceived and designed the study, analysed the data, and prepared figures. ST wrote the software. ST and CAN wrote the draft.

## References

1. Medina, N. D. & Kornfeld, J. M. R. Disruption of the research software landscape through AI software generation. Nature Methods 23, 1675–1677 (2026).

2. Wang, X. et al. Executable code actions elicit better LLM agents. in Proceedings of the 41st International Conference on Machine Learning vol. 235 50208–50232 (PMLR, 2024).

3. Varda, K. & Pai, S. Code Mode: The better way to use MCP. https://blog.cloudflare.com/code-mode/ (2025).

4. Chen, Y. et al. A systematic benchmark of Nanopore long-read RNA sequencing for transcript-level analysis in human cell lines. Nature Methods 22, 801–812 (2025).

5. Goeke Lab. SG_NEx_IsoTools_tutorial.ipynb: Transcript reconstruction and quantification of SG-NEx samples with IsoTools. https://github.com/GoekeLab/sg-nex-data/blob/0c3b03941a0fb89846322709fed34292a96c674d/docs/SG_NEx_IsoTools_tutorial.ipynb (2023).

6. Lienhard, M. et al. IsoTools: A flexible workflow for long-read transcriptome sequencing analysis. Bioinformatics 39, btad364 (2023).

7. Stergachis, A. B., Debo, B. M., Haugen, E., Churchman, L. S. & Stamatoyannopoulos, J. A. Single-molecule regulatory architectures captured by chromatin fiber sequencing. Science 368, 1449–1454 (2020).

8. Jha, A. et al. DNA-m6A calling and integrated long-read epigenetic and genetic analysis with fibertools. Genome Research 34, 1976–1986 (2024).

9. Dubocanin, D. et al. Conservation of dichromatin organization along regional centromeres. Cell Genomics 5, 100819 (2025).

10. Boltengagen, M. et al. A single fiber view of the nucleosome organization in eukaryotic chromatin. Nucleic Acids Research 52, 166–185 (2024).

11. Oxford Nanopore Technologies. Hereditary cancer panel positive control. https://epi2me.nanoporetech.com/hereditary_cancer_positive_control_2025.11/ (2025).

12. Müller, C. A. et al. Capturing the dynamics of genome replication on individual ultra-long nanopore sequence reads. Nature Methods 16, 429–436 (2019).

13. Jones, M. J. K. et al. A high-resolution, nanopore-based artificial intelligence assay for DNA replication stress in human cancer cells. Nature Communications 16, 7732 (2025).

14. Theulot, B. et al. Genome-wide mapping of individual replication fork velocities using nanopore sequencing. Nature Communications 13, 3295 (2022).

15. Carrington, J. T. et al. Most human DNA replication initiation is dispersed throughout the genome with only a minority within previously identified initiation zones. Genome Biology 26, 122 (2025).

16. Ming, X. et al. Kinetics and mechanisms of mitotic inheritance of DNA methylation and their roles in aging-associated methylome deterioration. Cell Research 30, 980–996 (2020).

17. Charlton, J. et al. Global delay in nascent strand DNA methylation. Nature Structural & Molecular Biology 25, 327–332 (2018).

18. Trinh, A. et al. Methylation pseudotime analysis for label-free profiling of the temporal chromatin landscape with long-read sequencing. Preprint at bioRxiv 10.1101/2025.03.03.641287 (2025).

19. Rojat, V. et al. Automated mapping of DNA replication fork progression in human cells with ForkML. Nature Communications 17, 1975 (2026).

