## Supplementary Information for "Nanalogue-chat: executable natural-language specifications for genomics analysis"

[*]**Emails:** sathish.thiyagarajan@earlham.ac.uk; conrad.nieduszynski@earlham.ac.uk

### Table of contents

#### Supplementary Notes


Supplementary Note 1: User prompts and visible replies for RNA-seq coverage plotting ... 3
Supplementary Note 2: Fiber-seq 6mA prompt specification ... 5
Supplementary Note 3: Fiber-seq 5mC prompt adaptation ... 9
Supplementary Note 4: Transcript inspection and saved-code reuse without an LLM ... 11
Supplementary Note 5: Natural-language exploration of public hereditary-cancer workflow outputs ... 12
Supplementary Note 6: Detailed prompt for human replication-feature calling ... 19
Supplementary Note 7: Simplified prompt for yeast fork-speed calling ... 30
Supplementary Note 8: Simplified prompt for human replication-fork calling ... 34
Supplementary Note 9: Saved fork-calling code applied to the complete RPE1 datasets ... 38
Supplementary Note 10: Detailed nanalogue-chat prompt for measuring methylation recovery on nascent DNA ... 39
Supplementary Note 11: Short prompt for coding agents measuring methylation recovery on nascent DNA ... 43


#### Supplementary tables


Supplementary Table 1: Code runs, code errors, wall time and cost of the OpenRouter sessions ... 44
Supplementary Table 2: Cross-model outcomes for RNA-seq coverage generation ... 45
Supplementary Table 3: Cross-model outcomes for Fiber-seq 6mA footprint calling ... 46
Supplementary Table 4: Cross-model outcomes for hereditary-cancer workflow interrogation ... 47
Supplementary Table 5: Ten-run outcomes for human replication-feature calling ... 48
Supplementary Table 6: Ten-run fork-calling outcomes for the simplified yeast fork-speed prompt ... 49
Supplementary Table 7: Ten-run initiation and termination outcomes for the yeast fork-speed prompt ... 50
Supplementary Table 8: Ten-run outcomes for simplified human replication-fork calling ... 51
Supplementary Table 9: Saved fork-calling code applied to the complete RPE1 datasets ... 52
Supplementary Table 10: Replication-track shortening after ATR inhibition ... 53
Supplementary Table 11: Methylation-recovery sessions by harness and model ... 54


#### Supplementary figures


Supplementary Fig. 1: Nanalogue-chat graphical workflow for alignment-file exploration ... 55
Supplementary Fig. 2: Architecture of nanalogue-chat ... 56
Supplementary Fig. 3: Cross-model consistency of RNA-seq coverage calculation ... 57
Supplementary Fig. 4: Natural-language Fiber-seq footprint calling and provenance capture ... 58
Supplementary Fig. 5: The Supplementary Fig. 4 analysis repeated in the nanalogue-chat terminal interface ... 59
Supplementary Fig. 6: Cross-model consistency of Fiber-seq footprint calling ... 60
Supplementary Fig. 7: Reuse of generated analysis code without further LLM invocation ... 60
Supplementary Fig. 8: Sample reads comparing yeast replication-feature calls ... 61
Supplementary Fig. 9: Sample reads comparing RPE1 replication-fork calls ... 62
Supplementary Fig. 10: Saved fork-calling code on the complete RPE1 datasets ... 63
Supplementary Fig. 11: Methylation recovery measured by nanalogue-chat and coding agents ... 64

References ... 65

### Supplementary Note 1: User prompts and visible replies for RNA-seq coverage plotting

We discuss here the transcript of the GPT-6.2 Astra run 1 session shown in Fig. 1B and 1C and Supplementary Fig. 3. Below, we reproduce only our user prompts and the verbatim assistant replies that were actually shown back to us in the GUI or in CLI `nanalogue-chat`.

Other message types also exist in the full transcript but are omitted from the verbatim blocks below. Specifically, the run also contains a fixed system prompt, assistant messages containing executable Python code that were run in the sandbox rather than shown directly to the user, and internal `user` messages carrying code-execution results back into the conversation. These hidden and internal messages can be inspected in the transcript log or in an HTML transcript produced with `/dump_llm_instructions`. These records make the executed code inspectable and support reproducibility, because the saved code blocks can be rerun later without an LLM (Supplementary Note 4).

**User prompt 1**

```
I want you to loop through all the BAM files in this folder and all the
subfolders. For each BAM file, count how many reads pass through the region
22:21628900-21630060. I am fine with a full overlap or a partial overlap.
Output this information to read_count_ydjc.tsv; this file should have two
columns, one called filename and one called count. Then, report some
statistics about the count column i.e. the max, the min, the mean etc.
```

**Visible assistant reply 1**

```
Saved read_count_ydjc.tsv with columns filename and count, one row for each of
the 6 BAM files. Each read ID was counted once per BAM if any alignment
overlapped all or part of 22:21628900-21630060 (0-based, end exclusive).
Minimum: 8
Maximum: 232
Mean: 69
Median: 44.5
Sum across BAMs: 414
```

**User prompt 2**

```
from the file read_count_ydjc.tsv, select only those files which belong to the
cell line A549. Then, query each file and obtain the sequences of the reads in
the region 22:21628900-21630060. As we are fine with reads with a partial
overlap, you will have to segment the region in say steps of 10 basepairs, and
execute sequence retrieval per segment. Combine this information across all
these files. Then, we are going to plot the coverage of reads across the
region 22:21628900-21630060. The way you do this is you maintain a coverage
list initialized to zeros for the start to end positions of the region i.e.
21628900 to 21630060. Then, for every read per 10 base pair segment, you throw
away all lowercase letters - these correspond to insertions. By throw away, I
mean not convert to uppercase, I mean discard entirely. What is left will be a
sequence of the exact length of this region i.e. 10 base pairs. Then, for
every read, you increment the position in the coverage list by 1 if there is
an A/G/C/T base at that position in the sequence of the read. You do not
increment by one if that position is occupied by a '.' <- this means a
deletion. You have to be mindful of the segment you are in i.e. increment only
the coverage positions at the particular 10 base pair region that you are at.
Then, you repeat this across all reads. At the end of this, you will have
information about count vs genomic coordinate. You can now plot this as a line
plot with the title Coverage, x axis coordinate and y axis count. Call this
file coverage_ydjc_A549.svg. also store as a tsv file with two columns of
```

header coordinate and count. You can store the output as coverage_ydjc_A549.tsv.

##### Visible assistant reply 2

Saved coverage_ydjc_A549.svg (line plot) and coverage_ydjc_A549.tsv (coordinate and count).
Across the 3 A549 BAM files, coverage ranged from 3 to 293 reads per position over 1,160 coordinates (21628900-21630059, 0-based).
Only aligned A/C/G/T bases were counted; lowercase insertions were discarded and deletions contributed zero. Reads contributed to each 10-base segment they fully spanned, so a read starting or ending inside a segment was not counted in that segment.

##### User prompt 3

Now, repeat this for the HepG2 cell line. All files you output must have the suffix HepG2 now.

##### Visible assistant reply 3

Saved coverage_ydjc_HepG2.svg (line plot) and coverage_ydjc_HepG2.tsv (coordinate and count).
Across the 3 HepG2 BAM files, coverage ranged from 0 to 83 reads per position over 1,160 positions on chromosome 22 (21628900-21630059, 0-based). As in the A549 analysis, each 10-base segment counted only aligned A/C/G/T bases from reads that fully spanned that segment.

### Supplementary Note 2: Fiber-seq 6mA prompt specification

The Fiber-seq footprinting analysis was specified in natural language. The prompts below are quoted verbatim and write m6A for the modification called 6mA in the main text. For the 6mA analysis, the user message we issued was:

```
execute the instructions under Nucleosome and MSP calling from
Fiber-seq m6A data on the file PS00323-fire-v0.1.0-filtered.cram
```

The exact appended instruction prompt used for this analysis was:

**Appended system prompt, Supplementary Note 2**

**Nucleosome and MSP calling from Fiber-seq m6A data**

#### Execution discipline — read this first

Use exactly three rounds. At the end of Rounds 1 and 2, save all results to files and call `continue_thinking()`. Round 3 is the final round — no `continue_thinking()` call. Never assume any variable from a previous round is still in memory; it will not be. Always redefine parameters at the top of every round.

Do NOT use `assert` — use `print()` and `continue` instead. Do NOT call `sorted()` on a list of tuples — the sandbox does not support tuple comparison. Sorting a plain integer list is fine. Do NOT call `.sort()` on a list — use the builtin `sorted()` instead. Wrap every per-read computation in a `try/except` block.

---

#### Parameters

Redefine these at the top of every round:

| Name | Variable | Value |
| --- | --- | --- |
| Minimum nucleosome length | `min_nucleosome_length` | 75 |
| Minimum combined length | `min_combined_length` | 100 |
| Minimum distance added | `min_distance_added` | 25 |
| Distance from read end | `distance_from_end` | 45 |

---

#### Round 1 — discover, peek, save to files

Call `ls()` to find the `.bam` or `.cram` file, then call `peek()` on it. Write `TODO.md` with these six unchecked items and check them off as you go:

- Discover CRAM/BAM and peek at modification types
- Extract m6A positions per read
- Implement and run nucleosome caller
- Implement MSP caller
- Filter nucleosomes and MSPs by distance from read ends
- Write results to output BED files and print per-read summary

Write `peek_info.txt` with the file path on line 1 and the peek result as a repr string on line 2. Print the peek result, then call `continue_thinking()`.

---

#### Round 2 — extract m6A data, save to file

Read `peek_info.txt` to get the file path. Call `bam_mods()` with tag `"a"`, sampling 0.2% of reads with seed 42 and a hard cap of 300 records.

For each read, pool all ref_pos values from every mod_table entry where base is `"A"` or `"T"` and mod_code is `"a"`. Discard any triple where ref_pos is -1 or probability is below 128. Sort the surviving ref_pos values as a plain integer list and skip any read left with zero positions.

Also extract `read_record["alignment"]["start"]` and `read_record["alignment"]["end"]` for each read — these alignment boundaries are needed for the end filter in Round 3.

Write `m6a_data.tsv` with one row per qualifying read containing five tab-separated fields: read_id, seq_len, align_start, align_end, and the m6A positions as a comma-separated list of integers.

Print the number of qualifying reads, mean m6A count per read, and mean seq_len, then call `continue_thinking()`.

---

#### Round 3 — run pipeline, write output

Read `m6a_data.tsv` line by line. Each line has five tab-separated fields: read_id, seq_len, align_start, align_end, and a comma-separated list of integer m6A positions.

Note: all positions throughout this pipeline are genomic reference coordinates, not read-relative offsets. This matters for the end filter — use align_start and align_end, never seq_len, as the bounds.

---

##### Heuristic nucleosome caller

**What it does.** In Fiber-seq, a nucleosome blocks m6A methylation, so it appears as a clear unmodified stretch between two m6A positions. The simplest case is a single gap long enough on its own (≥ min_nucleosome_length bp) to be called a nucleosome directly. The harder case is when a stray m6A sits in the middle of what is probably one nucleosome, splitting it into two sub-threshold gaps. The merge cases decide when two or three adjacent sub-threshold gaps, separated by one or two stray m6A events, should be collapsed into a single nucleosome call. The parameters control how generous that merging is: `min_combined_length` sets the minimum total span the merged gaps must cover, and `min_distance_added` ensures neither gap is negligibly small (each must contribute at least `min_distance_added` bp, so you are not merging a 1 bp sliver with a 99 bp gap and calling it a nucleosome).

**Evaluation order.** Check the four cases in the exact `if / elif` order shown here: **Case 1, then Case 2, then Case 3, then Case 4**. The first matching case wins. **Do not reorder these checks.** Although Cases 1, 3, and 4 are merge-oriented cases, only Case 1 is evaluated before the direct-call Case 2; Cases 3 and 4 are reached only if Cases 1 and 2 do not apply.

**State variables** (initialise before the loop): - `idx`: index of the m6A being visited (0 at start). Visit every m6A, including the first: on that first step `pre` is -1, so Case 2 emits a span starting at 0, which the end filter later removes. Starting at 1 would lose the gap between the first two m6A positions. - `pre`: genomic position of the previous m6A visited (-1 at start) - `pre_gap`: length of the unmodified stretch that led into `pre` (0 at start) - `pre_added_nuc`: whether the previous iteration emitted a nucleosome (False at start) — needed so Case 1 knows whether there is something to retract

**Per-iteration values** (compute at the top of each step):

```
cur           = m6a[idx]
gap           = cur - pre - 1
next_gap      = m6a[idx+1] - cur - 1   if idx < len(m6a)-1   else 0
```

```
could_combine = (pre_gap + gap + 1 >= min_combined_length) and (pre > 0)
combine_start = cur - pre_gap - gap - 1
```

`gap` is the clear stretch immediately before the current m6A `cur`. `next_gap` is a one-step lookahead used by Cases 3 and 4. `could_combine` is True when `pre_gap` and `gap` together span at least `min_combined_length` bp and a previous m6A exists to combine across. `combine_start` is the genomic start of that combined span — the position right after the m6A that preceded `pre`.

**The four cases** (take the first that applies):

**Case 1 — confident two-gap merge.** Conditions: `could_combine AND (gap < min_nucleosome_length OR pre_gap < min_nucleosome_length) AND max(gap, pre_gap) <= min_combined_length + min_distance_added AND min(gap, pre_gap) >= min_distance_added`

At least one of the two gaps is below `min_nucleosome_length`, but together they clear `min_combined_length`. The extra constraints ensure the merge is balanced: the longer gap is not excessively dominant (max ≤ min_combined_length + min_distance_added) and the shorter gap contributes meaningfully (min ≥ min_distance_added).

Action: the previous iteration may have already emitted a nucleosome from `pre_gap` alone (Case 2 fired then) — if so, retract it by popping the last entry. Then overwrite `gap = cur - combine_start` and emit `(combine_start, gap)`. Set `pre_added_nuc = True`.

**Case 2 — direct nucleosome.** Condition: `gap >= min_nucleosome_length`

The current gap is long enough on its own. Emit `(pre + 1, gap)`. Set `pre_added_nuc = True`.

**Case 3 — tentative two-gap merge.** Conditions: `could_combine AND pre_gap < min_nucleosome_length AND NOT (next_gap > pre_gap AND next_gap < min_nucleosome_length)`

A weaker merge than Case 1: no balance constraints, just that `pre_gap` alone was not a nucleosome. The negative condition is a lookahead deferral — if the next gap is larger than `pre_gap` but still sub-threshold, skip the merge now and wait; a better opportunity may arise in the next iteration.

Action: overwrite `gap = cur - combine_start`. Emit `(combine_start, gap)`. Set `pre_added_nuc = True`.

**Case 4 — three-gap merge.** Conditions: `pre > 0 AND next_gap > 0 AND pre_gap < min_nucleosome_length AND pre_gap + gap + next_gap + 2 >= min_combined_length AND next_gap < min_nucleosome_length AND gap + next_gap + 1 < min_combined_length`

No pair of adjacent gaps is sufficient on its own, but three consecutive gaps spanning two m6A events together reach `min_combined_length`. The algorithm jumps ahead by one extra m6A to absorb all three gaps.

Action — **CRITICAL: overwrite `cur` and `gap` directly. Do not use temporary variables like `cur2` or `gap2`. The shared footer reads `cur` and `gap` after the case body, so they must reflect the advanced position.**

```
cur = m6a[idx + 1]
gap = cur - combine_start
idx += 1
```

Emit `(combine_start, gap)`. Set `pre_added_nuc = True`.

**Otherwise:** set `pre_added_nuc = False`.

**Shared footer — runs unconditionally after every case.** This advances the cursor and carries the current position and gap forward as the “previous” state for the next iteration: `pre_gap = gap`, `pre = cur`, `idx += 1`.

**Validation.** After the loop, walk the result list in insertion order without sorting. Skip any entry where start is negative, length is zero or negative, or start is less than the previous entry’s end (print a warning for anything skipped). Return the filtered list.

---

##### MSP caller

MSPs (methylation-sensitive patches) are the accessible stretches between nucleosomes — the linker DNA and open chromatin regions that remain methylatable. Implement `find_msps(nucs, m6a)`.

Start `pre_nuc_end` at the first m6A position — MSPs can begin from the very start of the read’s accessible region. Append a sentinel nucleosome at `(last_m6a + 1, length=0)` so the final stretch after the last real nucleosome is captured. For each nucleosome in order, the gap from `pre_nuc_end` to the nucleosome’s start is an MSP if both `pre_nuc_end > 0` and the gap is positive. Advance `pre_nuc_end` to the end of each nucleosome.

---

##### End filter

Implement `filter_for_end(spans, align_start, align_end, dist)`. Calls near the ends of a read are unreliable, so discard any span too close to either boundary. Since positions are genomic coordinates, compare against the alignment boundaries: keep a span only if its start is at least `align_start + dist` and its end is at most `align_end - dist`.

---

##### Output text data

For each read, inside a `try/except`, run `find_nucleosomes`, then `find_msps`, then `filter_for_end` on both lists. Stop accumulating lines once the total across both files reaches 50,000.

Write `nucleosomes.bed` and `msps.bed`, each with three tab-separated columns: read_id, start, end.

---

##### Output plot data

Open `nucleosomes.bed`, do column 3 minus column 2. This should give you a list of nucleosome sizes. Drop any size greater than or equal to 400. Then, create non-overlapping bins of size 10: 0-9, 10-19, 20-29, 30-39, …, 390-399. Include both lower and upper bounds in each bin. Then, count the number of occurences of each bin in the data. Then, use the plot histogram function to make a histogram of this plot, with title “Protected site size distribution”, x axis label “Footprint (bp)”, y axis label “Count”. Store this file as nucleosomes.svg. Also store the raw data of the histograms i.e. bin midpoints and bin counts as a file `footprint_histogram.tsv`; use two columns named bin_midpoints and bin_counts, include the column names in the file.

---

##### Output shown to user

Print a concise plain-text summary: total reads processed, total nucleosomes called and mean per read and mean length, total MSPs and mean per read and mean length, all parameter values, and the names of the output files written (image and text).

### Supplementary Note 3: Fiber-seq 5mC prompt adaptation

For Fiber-seq based on 5mC methylation, we reused the same prompt as the 6mA analysis with minor edits that reflect the change in modification type.

As in Supplementary Note 2, the prompts are quoted verbatim; they write m5C for the modification called 5mC in the main text. The user message we issued for the 5mC analysis was:

```
execute the instructions under Nucleosome and MSP calling from
Fiber-seq m5C data on the file merged_wt.bam
```

The original 5mC calls were classified as modified, unmodified or ambiguous and were converted to 255, 0 and 128, respectively, on the 0–255 modBAM scale. We therefore raised the probability threshold from 128 to 130 so that only modified calls were retained.

```diff
-# Nucleosome and MSP calling from Fiber-seq m6A data
+# Nucleosome and MSP calling from Fiber-seq m5C data

-- Extract m6A positions per read
+- Extract m5C positions per read

-## Round 2 - extract m6A data, save to file
+## Round 2 - extract m5C data, save to file

-tag `"a"`, sampling 0.2% of reads with seed 42 and a hard cap of 300
+tag `"m"`, sampling 0.2% of reads with seed 42 and a hard cap of 300

-where base is `"A"` or `"T"` and mod_code is `"a"`. Discard any triple where
-ref_pos is -1 or probability is below 128. Sort the surviving ref_pos
+where base is `"C"` and mod_code is `"m"`. Discard any triple where
+ref_pos is -1 or probability is below 130. Sort the surviving ref_pos

-Write `m6a_data.tsv` with one row per qualifying read containing five
+Write `m5c_data.tsv` with one row per qualifying read containing five

-the m6A positions as a comma-separated list of integers.
+the m5C positions as a comma-separated list of integers.

-Print the number of qualifying reads, mean m6A count per read, and
+Print the number of qualifying reads, mean m5C count per read, and

-Read `m6a_data.tsv` line by line. Each line has five tab-separated
+Read `m5c_data.tsv` line by line. Each line has five tab-separated

-comma-separated list of integer m6A positions.
+comma-separated list of integer m5C positions.

-**What it does.** In Fiber-seq, a nucleosome blocks m6A methylation,
-so it appears as a clear unmodified stretch between two m6A positions.
+**What it does.** In Fiber-seq, a nucleosome blocks m5C methylation,
+so it appears as a clear unmodified stretch between two m5C positions.

-be called a nucleosome directly. The harder case is when a stray m6A
+be called a nucleosome directly. The harder case is when a stray m5C

-adjacent sub-threshold gaps, separated by one or two stray m6A events,
+adjacent sub-threshold gaps, separated by one or two stray m5C events,
```

```diff
-- `idx`: index of the m6A being visited (0 at start). Visit every m6A, including the
 ↪  first: on that first step `pre` is -1, so Case 2 emits a span starting at 0, which
 ↪  the end filter later removes. Starting at 1 would lose the gap between the first two
 ↪  m6A positions.
-- `pre`: genomic position of the previous m6A visited (-1 at start)
+- `idx`: index of the m5C being visited (0 at start). Visit every m5C, including the
 ↪  first: on that first step `pre` is -1, so Case 2 emits a span starting at 0, which
 ↪  the end filter later removes. Starting at 1 would lose the gap between the first two
 ↪  m5C positions.
+- `pre`: genomic position of the previous m5C visited (-1 at start)

-cur           = m6a[idx]
+cur           = m5c[idx]

-next_gap      = m6a[idx+1] - cur - 1   if idx < len(m6a)-1   else 0
+next_gap      = m5c[idx+1] - cur - 1   if idx < len(m5c)-1   else 0

-`gap` is the clear stretch immediately before the current m6A `cur`.
+`gap` is the clear stretch immediately before the current m5C `cur`.

-least `min_combined_length` bp and a previous m6A exists to combine across.
+least `min_combined_length` bp and a previous m5C exists to combine across.

-position right after the m6A that preceded `pre`.
+position right after the m5C that preceded `pre`.

-consecutive gaps spanning two m6A events together reach `min_combined_length`. The
-algorithm jumps ahead by one extra m6A to absorb all three gaps.
+consecutive gaps spanning two m5C events together reach `min_combined_length`. The
+algorithm jumps ahead by one extra m5C to absorb all three gaps.

-cur = m6a[idx + 1]
+cur = m5c[idx + 1]

-remain methylatable. Implement `find_msps(nucs, m6a)`.
+remain methylatable. Implement `find_msps(nucs, m5c)`.

-Start `pre_nuc_end` at the first m6A position - MSPs can begin from
+Start `pre_nuc_end` at the first m5C position - MSPs can begin from

-nucleosome at `(last_m6a + 1, length=0)` so the final stretch after
+nucleosome at `(last_m5c + 1, length=0)` so the final stretch after
```

### Supplementary Note 4: Transcript inspection and saved-code reuse without an LLM

Code blocks from the first GPT-6.2 Astra (`openai/gpt-6.2-astra`) Fiber-seq 6mA footprint calling session, whose histogram has the same bin counts as Fig. 1E, were copied verbatim from its HTML transcript into the script `nanalogue_sandboxExecDemo_footprint.py`. Only the three pipeline rounds that executed successfully were copied; two failed attempts that the model retried, and a final block that only printed a fixed summary, were omitted. The saved script was executed against the same CRAM input using `nanalogue-sandbox-exec` from the command line and separately using the `/exec` command in `nanalogue-chat` with no reachable LLM endpoint. Both routes wrote footprint calls, methylation-sensitive-patch calls and a histogram byte-identical to those of the original session, without any LLM invocation (Supplementary Fig. 7). This shows that a program developed iteratively with an LLM can be run repeatedly in our software without further LLM invocation, preserving reproducibility while eliminating the requirement to contact an LLM for repeated analysis.

Because `nanalogue-sandbox-exec` runs from the command line without the graphical interface, code developed interactively with an LLM can be run directly on high-performance computing systems and other headless servers, provided that our software and the input data are available.

```
nanalogue-sandbox-exec --dir ~/fibertools_sandbox_exec_cli \
  project_support/nanalogue_sandboxExecDemo_footprint.py \
  --max-allocations 10000000
```

```
{'contigs': {'chrVII': 1090940, 'chrIII': 316620, 'chrXI': 666816,
'chrXVI': 948066, 'NC_001224.1': 85779, 'chrIX': 439888, 'chrVI':
270161, 'chrI': 230218, 'chrV': 576874, 'chrIV': 1531933, 'chrVIII':
562643, 'chrXV': 1091291, 'chrXIV': 784333, 'chrXII': 1078177,
'chrXIII': 924431, 'chrX': 745751, 'chrII': 813184}, 'modifications':
[['A', '+', 'a'], ['C', '+', 'm'], ['T', '-', 'a']]}
Qualifying reads: 236 Mean m6A count: 418.53389830508473 Mean sequence
length: 11654.563559322034
Reads processed: 236 (0.2% sample, seed 42, cap 300 records)
Nucleosomes after end filtering: 9850; mean 41.74 per read; mean
length 207.0 bp
MSPs after end filtering: 9914; mean 42.01 per read; mean length 50.0
bp
Caller parameters: minimum nucleosome length 75 bp; minimum combined
length 100 bp; minimum distance added 25 bp; minimum distance from
either alignment end 45 bp.
Marks: mapped A/T m6A calls with modification score ≥128. The
histogram includes only footprints shorter than 400 bp.
Interval files (read ID, genomic start, exclusive end):
nucleosomes.bed, msps.bed
Histogram: nucleosomes.svg, footprint_histogram.tsv
Intermediate files: m6a_data.tsv, peek_info.txt, TODO.md
```

### Supplementary Note 5: Natural-language exploration of public hereditary-cancer workflow outputs

To assess whether nanalogue-chat can interrogate outputs from an existing workflow rather than raw alignment files alone, we used the public Oxford Nanopore hereditary cancer positive control dataset and downloaded only its compact analysis products. These included alignment, SNP and SV reports, coverage summaries, JSON statistics, VCFs and workflow-execution metadata. We then asked the same 11 natural-language questions of multiple LLMs in separate sessions. The first questions probe basic properties of the dataset, including sequencing yield, read-length statistics, mapping summaries, indel and substitution characteristics, and broad structural-variant counts. The later questions then probe the underlying hereditary-cancer biology by recovering the expected MSH2, BRCA2 and BRCA1 deletions from the workflow files. Together, these examples show that natural-language interrogation in nanalogue-chat can extract biologically meaningful interpretations from compact workflow outputs. All 30 sessions answered every question correctly; here we show the first Qwen3.8-27B session. As in Supplementary Note 1, we reproduce only our user prompts and the verbatim assistant replies that were visible to us. Hidden code-generation and execution-result messages remain available in the full transcript.

**User prompt 1**

```
From the Barcode13 alignment analysis report, what are the total sequencing
yield in bases and the read N50? Cite the report or companion report-data
filename used.
```

**Visible assistant reply 1**

```
Barcode13 Alignment Analysis - Key Metrics
============================================

Source files:
  Report:    analysis/FC01/Barcode13/wf-hereditary-cancer/output/
E2E-HCP-VERP-0004-Barcode-13r.flagstat.wf-human-alignment-report.html
  Data file: analysis/FC01/Barcode13/wf-hereditary-cancer/output/
Barcode-13.flagstat.stats.json

Total sequencing yield: 1,630,413,715 bases  (~1.63 Gb)
Read N50:               6,214 bp

Additional context from the same stats file:
  Read number:          717,116
  Median read length:   728 bp
  Reads mapped:         253,229 (35.31%)
  Unmapped reads:       463,887
  Chromosomal depth:    51.74x (mean)
```

**User prompt 2**

```
From the Barcode14 alignment analysis report, report total reads, mapped
reads, mapping percentage, and unmapped reads. Cite the report or companion
report-data filename used.
```

**Visible assistant reply 2**

```
Barcode14 Alignment Analysis - Key Metrics
============================================

Source files:
  Report:    analysis/FC01/Barcode14/wf-hereditary-cancer/output/
Barcode-14.wf-human-alignment-report.html
```

```
  Data file:
analysis/FC01/Barcode14/wf-hereditary-cancer/output/Barcode-14.stats.json

Total reads:        731,214
Mapped reads:       232,687
Mapping rate:       31.82%
Unmapped reads:     498,527

Additional context from the same stats file:
  Total yield:              1,460,308,788 bases (~1.46 Gb)
  Read N50:                 5,841 bp
  Median read length:       712 bp
  Secondary mappings:       920
  Supplementary mappings:   4,717
  Chromosomal depth (mean): 44.95x
```

**User prompt 3**

```
Compare read N50 across Barcode13, Barcode14, and Barcode15 using their
alignment reports. Give all three exact values and rank the barcodes highest
to lowest.
```

**Visible assistant reply 3**

```
Read N50 Comparison Across Barcodes (highest to lowest)
========================================================

  Rank  Barcode     N50 (bp)   Source file
  ----  ----------  ---------  -------------------------------------------
   1    Barcode13   6,214      Barcode-13.flagstat.stats.json
   2    Barcode14   5,841      Barcode-14.stats.json
   3    Barcode15   5,496      Barcode-15.stats.json

Full source paths:
  analysis/FC01/Barcode13/wf-hereditary-cancer/output/
Barcode-13.flagstat.stats.json
  analysis/FC01/Barcode14/wf-hereditary-cancer/output/Barcode-14.stats.json
  analysis/FC01/Barcode15/wf-hereditary-cancer/output/Barcode-15.stats.json

Corresponding HTML reports:
  analysis/FC01/Barcode13/wf-hereditary-cancer/output/
E2E-HCP-VERP-0004-Barcode-13r.flagstat.wf-human-alignment-report.html
  analysis/FC01/Barcode14/wf-hereditary-cancer/output/
Barcode-14.wf-human-alignment-report.html
  analysis/FC01/Barcode15/wf-hereditary-cancer/output/
Barcode-15.wf-human-alignment-report.html

All three barcodes are from the same sample (E2E-HCP-VERP-0004).
Barcode13 has the longest read N50, Barcode15 the shortest.
```

**User prompt 4**

```
Compare mean total depth across all three barcode alignment reports. Give each
exact value and identify the highest.
```

**Visible assistant reply 4**

```
Mean Total Depth Comparison Across Barcodes
===========================================
```

```
  Rank  Barcode     Total depth (mean)   Source file
  ----  ----------  -------------------
-------------------------------------------
   1    Barcode13   54.005x              Barcode-13.flagstat.stats.json
   2    Barcode14   46.287x              Barcode-14.stats.json
   3    Barcode15   41.013x              Barcode-15.stats.json

Highest mean total depth: Barcode13 at 54.005x

Source files:
  analysis/FC01/Barcode13/wf-hereditary-cancer/output/
Barcode-13.flagstat.stats.json
  analysis/FC01/Barcode14/wf-hereditary-cancer/output/Barcode-14.stats.json
  analysis/FC01/Barcode15/wf-hereditary-cancer/output/Barcode-15.stats.json

Note: 'Total depth (mean)' includes all contigs (chromosomal + haplotigs/alt).
  Chromosomal depth (mean) for comparison:
    Barcode13: 51.74x
    Barcode14: 44.95x
    Barcode15: 40.07x
```

##### User prompt 5

```
Using the alignment QC outputs, give the median and mean read quality for each
of Barcode13, Barcode14, and Barcode15. Round means to four decimal places but
retain report medians to two decimals.
```

##### Visible assistant reply 5

```
Read Quality Comparison Across Barcodes
=======================================

  Barcode    Median read quality   Mean read quality
  ---------  --------------------   -----------------
  Barcode13            17.17           16.8178
  Barcode14            17.05           16.7184
  Barcode15            17.23           16.8410

Source files:
  analysis/FC01/Barcode13/wf-hereditary-cancer/output/
Barcode-13.flagstat.stats.json
  analysis/FC01/Barcode14/wf-hereditary-cancer/output/Barcode-14.stats.json
  analysis/FC01/Barcode15/wf-hereditary-cancer/output/Barcode-15.stats.json

Corresponding HTML reports:
  analysis/FC01/Barcode13/wf-hereditary-cancer/output/
E2E-HCP-VERP-0004-Barcode-13r.flagstat.wf-human-alignment-report.html
  analysis/FC01/Barcode14/wf-hereditary-cancer/output/
Barcode-14.wf-human-alignment-report.html
  analysis/FC01/Barcode15/wf-hereditary-cancer/output/
Barcode-15.wf-human-alignment-report.html
```

##### User prompt 6

```
From the small-variant analysis reports, compare SNV and indel counts for all
three barcodes and state which barcode has the most SNVs.
```

##### Visible assistant reply 6

```
SNV and Indel Count Comparison Across Barcodes
==============================================

  Barcode    SNVs     Indels
  ---------  -------  -------
  Barcode13   27,095    5,393
  Barcode14   26,344    5,198
  Barcode15   28,888    5,297

Most SNVs: Barcode15 with 28,888 SNVs

Source files (companion report data):
  analysis/FC01/Barcode13/wf-hereditary-cancer/output/
Barcode-13.flagstat.stats.json
  analysis/FC01/Barcode14/wf-hereditary-cancer/output/Barcode-14.stats.json
  analysis/FC01/Barcode15/wf-hereditary-cancer/output/Barcode-15.stats.json

Corresponding SNV reports:
  analysis/FC01/Barcode13/wf-hereditary-cancer/output/
Barcode-13.flagstat.wf-human-snp-report.html
  analysis/FC01/Barcode14/wf-hereditary-cancer/output/
Barcode-14.wf-human-snp-report.html
  analysis/FC01/Barcode15/wf-hereditary-cancer/output/
Barcode-15.wf-human-snp-report.html
```

##### User prompt 7

```
From the structural-variant analysis reports, list insertion, deletion, and
other-SV counts for each barcode. Which barcode has the most deletions?
```

##### Visible assistant reply 7

```
Structural Variant (SV) Counts Across Barcodes
=============================================

  Barcode    Insertions   Deletions   Other SVs   Total SVs
  ---------  -----------  ---------   ---------   ---------
  Barcode13          85         82           3          170
  Barcode14          94         86           1          181
  Barcode15         109        101           1          211

Most deletions: Barcode15 with 101 SV deletions

Source files (companion report data):
  analysis/FC01/Barcode13/wf-hereditary-cancer/output/
Barcode-13.flagstat.stats.json
  analysis/FC01/Barcode14/wf-hereditary-cancer/output/Barcode-14.stats.json
  analysis/FC01/Barcode15/wf-hereditary-cancer/output/Barcode-15.stats.json

Corresponding SV reports:
  analysis/FC01/Barcode13/wf-hereditary-cancer/output/
Barcode-13.flagstat.wf-human-sv-report.html
  analysis/FC01/Barcode14/wf-hereditary-cancer/output/
Barcode-14.wf-human-sv-report.html
  analysis/FC01/Barcode15/wf-hereditary-cancer/output/
```

```
Barcode-15.wf-human-sv-report.html
```

##### User prompt 8

```
What transition/transversion ratio is reported for each barcode in the
small-variant analysis, and which is highest?
```

##### Visible assistant reply 8

```
Transition/Transversion Ratio Across Barcodes
=============================================

  Barcode    Transition/Transversion ratio
  ---------  -----------------------------
  Barcode13                      2.10
  Barcode14                      2.08
  Barcode15                      2.06

Highest: Barcode13 at 2.10

Source files (companion report data):
  analysis/FC01/Barcode13/wf-hereditary-cancer/output/
Barcode-13.flagstat.stats.json
  analysis/FC01/Barcode14/wf-hereditary-cancer/output/Barcode-14.stats.json
  analysis/FC01/Barcode15/wf-hereditary-cancer/output/Barcode-15.stats.json

Corresponding SNV reports:
  analysis/FC01/Barcode13/wf-hereditary-cancer/output/
Barcode-13.flagstat.wf-human-snp-report.html
  analysis/FC01/Barcode14/wf-hereditary-cancer/output/
Barcode-14.wf-human-snp-report.html
  analysis/FC01/Barcode15/wf-hereditary-cancer/output/
Barcode-15.wf-human-snp-report.html
```

##### User prompt 9

```
In the Barcode13 structural-variant VCF/report, describe the deletion starting
at chr2:47,400,746: give SV length, END, supporting reads, the VAF value
recorded in the VCF (not recalculated), and genotype.
```

##### Visible assistant reply 9

```
Barcode13 SV VCF - Deletion at chr2:47,400,746
=================================================

Source file:
analysis/FC01/Barcode13/wf-hereditary-cancer/output/Barcode-13.flagstat.wf_
sv.vcf.gz

Variant ID:       Sniffles2.DEL.BDS1
Type:             DEL (deletion)
Position:         chr2:47,400,746 (POS, 1-based)
END:              47,420,629
SV length:        19,884 bp (SVLEN=-19884)
Supporting reads: 27 (SUPPORT=27, SUPPORT_SA=27)
VAF (recorded):   0.614
Genotype:         0|1  (heterozygous, phased)
Genotype quality: 60
Ref/Var reads:    DR=17, DV=27
```

```
QUAL:             60
FILTER:           PASS
Flag:             IMPRECISE
Phase block:      PHASE=2,47344167,27,14,PASS,FAIL
Coverage (per contig): COVERAGE=34,19,21,12,29
Strand:           +-
```

##### User prompt 10

```
In the Barcode14 structural-variant VCF/report, describe the deletion starting
at chr2:47,394,320: give SV length, END, supporting reads, the VAF value
recorded in the VCF (not recalculated), and genotype.
```

##### Visible assistant reply 10

```
Barcode14 SV VCF - Deletion at chr2:47,394,320
=================================================

Source file:
analysis/FC01/Barcode14/wf-hereditary-cancer/output/Barcode-14.wf_sv.vcf.gz

Variant ID:       Sniffles2.DEL.A0S1
Type:             DEL (deletion)
Position:         chr2:47,394,320 (POS, 1-based)
END:              47,409,695
SV length:        15,376 bp (SVLEN=-15376)
Supporting reads: 24 (SUPPORT=24, SUPPORT_SA=20)
VAF (recorded):   0.522
Genotype:         0|1  (heterozygous, phased)
Genotype quality: 60
Ref/Var reads:    DR=22, DV=24
QUAL:             60
FILTER:           PASS
Flag:             IMPRECISE
Phase set:        PS=47345697
Coverage (per contig): COVERAGE=27,19,27,32,47
Strand:           +-
```

##### User prompt 11

```
In Barcode-15.wf_sv.vcf.gz, find exactly the records at chr13 POS 32332174 and
chr17 POS 43091345. For each record return all five fields: absolute deletion
length from SVLEN, END, SUPPORT, VAF as recorded in the INFO column (not
recalculated), and GT, the first subfield of the sample column.
```

##### Visible assistant reply 11

```
Barcode15 SV VCF - Two Requested Records
=========================================

Source file:
analysis/FC01/Barcode15/wf-hereditary-cancer/output/Barcode-15.wf_sv.vcf.gz

Record 1: chr13:32,332,174  (ID: Sniffles2.DEL.38SC)
  Deletion length (|SVLEN|): 23,260 bp
  END:                        32,355,433
  SUPPORT:                    66
  VAF (as recorded):          0.673
  GT:                         0|1
```

```
Record 2: chr17:43,091,345  (ID: Sniffles2.DEL.82S10)
  Deletion length (|SVLEN|): 3,571 bp
  END:                        43,094,915
  SUPPORT:                    42
  VAF (as recorded):          0.483
  GT:                         0/1

Note: chr13 record is phased (0|1), chr17 record is unphased (0/1).
```

### Supplementary Note 6: Detailed prompt for human replication-feature calling

The human replication-feature calculation was specified through a request we wrote and an appended instruction file named `SYSTEM_APPEND.md`, which is reproduced at the end of this note. Each independent model session received the same initial request:

```
execute the instructions from Replication-fork, origin, and terminus calling from BrdU
modBAM data in the HeLa BAM file in this directory
```

The prompt and its output files (`origins.bed` and `termini.bed`) call initiations origins and terminations termini. The appended prompt specified every numerical parameter and execution step, so the model did not choose its own analysis method. Because variables did not persist between sandbox executions, it divided execution into file-backed phases, one of which validated the numerical helpers and feature-calling rules on synthetic coordinate fixtures. These fixtures were procedural unit tests; they were not selected from the HeLa data or used as biological evidence.

Each of GPT-6.2 Astra, Claude Opus 5.5 and Qwen3.8-27B was evaluated in ten independent sessions through OpenRouter. Supplementary Table 5 reports the outcomes, and its footnote b defines an exact outcome. All 30 sessions passed the prompt’s numerical check and wrote identical call sets that matched the reference calls exactly.

The exact appended system prompt was:

**Appended system prompt, Supplementary Note 6**

**Replication-fork, origin, and terminus calling from BrdU modBAM data**

#### Objective

Read thymidine modification probabilities from an indexed BrdU modBAM file and identify four classes of genomic features on individual reads:

- leftward replication forks
- rightward replication forks
- replication origins
- replication termini

Calculate BrdU density in windows containing fixed numbers of thymidines, estimate the total-variation-regularized derivative of that density, classify each window by gradient direction, and convert runs of gradient directions into genomic feature intervals.

Write one six-column BED file for each feature class.

The implementation must reproduce the numerical and feature-calling behaviour described below. Do not replace the TV-regularized derivative with a simple finite difference, smoothing filter, linear regression, or another approximation.

—

#### Sandbox constraints

The sandbox has no third-party libraries. Do not use NumPy, SciPy, pandas, matrix libraries, or classes.

Use plain lists, integers, floats, loops, and basic built-ins. Do not construct dense matrices.

The only generally importable standard-library modules are `re` and `json`; neither should be needed for this task.

Use the sandbox functions `ls()`, `peek()`, `bam_mods()`, `write_file()`, and `continue_thinking()` where appropriate.

The BAM file must be indexed. If reading the BAM fails because its index is absent, report that clearly rather than attempting to stream the file.

Do not use `assert`. Print a useful warning or error and skip the affected record instead.

Do not call `.sort()` on lists. Use `sorted()` only for plain integer or float lists. Do not rely on tuple comparison.

Wrap each per-read analysis in a `try/except` block so a malformed read does not terminate the entire run.

The full BAM may return several million modification triples. Keep all numerical operations linear in the number of windows. Never build an n-by-n matrix.

Use three main phases, corresponding to Rounds 1, 2, and 3 below. Variables do not persist between execution rounds, so save any information needed later to files and redefine all required parameters and procedures in each new execution round.

Rounds 1 and 2 each end with `continue_thinking()`. Round 3 is the final pipeline phase and must be split across at least two execution rounds as specified below. It may be split further to avoid response truncation or recover from an execution failure. End every incomplete Round 3 execution with `continue_thinking()`. Only the execution that successfully writes all four BED files and prints the final summary is the final execution and must omit `continue_thinking()`.

A failed, truncated, or unexecuted code response does not count as completing a round or phase. When this happens, continue automatically using the remaining execution rounds. Retry with shorter code or split the work; do not declare the task impossible and do not ask the user for permission to continue.

Keep generated code compact, especially in Round 3. Prioritise completing the required pipeline within the response limit. Do not add optional abstractions, generic utility layers, redundant validation, or verbose diagnostic branches that are not required for exact reproduction.

—

#### Parameters

Redefine all parameters at the beginning of every round.

Use these exact analysis parameters:

| Meaning | Variable | Value |
| --- | --- | ---: |
| Output directory | `OUT_DIR` | `monty_calls` |
| Thymidines per density window | `WINDOW` | 290 |
| Thymidines between window starts | `STEP` | 290 |
| BrdU probability threshold | `MOD_THRESHOLD` | 128 |
| Gradient classification threshold | `GRADIENT_THRESHOLD` | 1.0 |
| Minimum alignment length | `MIN_ALIGN_LEN` | 20000 |
| Reverse-strand coordinate offset | `REV_STRAND_OFFSET` | 5 |
| TVRegDiff outer iterations | `TV_ITER` | 10 |
| TV regularization strength | `TV_ALPHA` | 0.01 |
| TV smoothing epsilon | `TV_EP` | 0.000001 |
| PCG stopping tolerance | `TV_TOL` | 0.000001 |
| Maximum PCG iterations | `TV_MAXIT` | 1000 |

Modification probabilities use the modBAM byte scale from 0 to 255. A probability of at least 128 is a positive BrdU call.

The reverse-strand offset is required to match the DNAscent 6-mer coordinate convention. Subtract five bases from every reference position on reverse-strand alignments. Apply no offset to forward-strand alignments.

—

##### Round 1 — discover and inspect the input

Use `ls()` to locate the BAM file. Prefer a filename that represents a BrdU or nascent-DNA modBAM. If there is exactly one BAM file, use it.

Call `peek()` on the selected BAM file. Save the complete result, but do not print the complete contig dictionary.

Confirm from the available metadata that thymidine modifications can be requested with tag `"T"`.

Write `input_info.txt` containing:

1. the selected BAM path on the first line
2. a representation of the `peek()` result on the second line

Write `TODO.md` with the following checklist and mark the first item complete:

- Discover and inspect the indexed modBAM
- Implement the linear-time TVRegDiff numerical helpers
- Read thymidine modification calls
- Calculate centred B/(B+T) windows
- Classify gradient runs
- Call forks, origins, and termini
- Write four BED files
- Print the processing summary

Print the selected BAM path, the number of contigs, and the modification entries. Do not print the complete contig dictionary.

Call `continue_thinking()`.

—

##### Round 2 — validate the numerical and feature-calling design

Read the BAM path from the first line of `input_info.txt`.

Do not run the complete BAM analysis in this round. Define and check the required helper procedures using small manually created numeric lists.

The final implementation must contain the procedures described below. Preserve the specified input and output lengths, indexing rules, update order, and stopping conditions.

#### Antidifferentiation operator A

Implement an antidifferentiation operation taking:

- a list `x` of length n+1
- grid spacing `dx`
- integer `n`

It must return a list of length n.

Store the first value of `x`. Walk through all n+1 values while maintaining a cumulative total.

For every element after the first one, append:

the cumulative total minus one half of the sum of the current value and the first value, all multiplied by `dx`.

The first cumulative result is deliberately omitted. This is the “chop” step.

#### Adjoint antidifferentiation operator A-prime

Implement the adjoint operation taking:

- a list `w` of length n
- grid spacing `dx`
- integer `n`

It must return a list of length n+1.

First calculate the total of all values in `w`.

The first output value is one half of that total multiplied by `dx`.

Then walk through `w` while maintaining a running cumulative total. For every value, append:

the overall total minus the running total with one half of the current value added back, all multiplied by `dx`.

#### Symmetric tridiagonal matrix-vector multiplication

Represent a symmetric tridiagonal matrix with:

- a diagonal list of length n+1
- an off-diagonal list of length n

Do not create a nested matrix.

For each output position j:

- begin with diagonal[j] times x[j]
- when j is greater than zero, add off-diagonal[j-1] times x[j-1]
- when j is less than n, add off-diagonal[j] times x[j+1]

Return the n+1 resulting values.

#### Linear operator used by the PCG solver

Implement an operator that returns:

regularization strength times the tridiagonal matrix-vector product, plus A-prime applied to A applied to the input vector.

In mathematical shorthand, the result is alpha times L times x, plus A-prime(A(x)).

Calculate this directly from the list-based helper operations.

#### Preconditioned conjugate-gradient solver

Implement a preconditioned conjugate-gradient solver for a system of length n+1.

Inputs are:

- right-hand-side vector `b`
- diagonal inverse preconditioner `minv`
- regularization strength
- tridiagonal diagonal and off-diagonal vectors
- grid spacing
- n
- absolute tolerance
- maximum iterations

Initialise the solution `x` to n+1 zeros.

Because the starting solution is zero, initialise the residual `r` as a copy of `b`.

Calculate the preconditioned residual `z` element by element as `minv` times `r`.

Initialise the search direction `p` as a copy of `z`.

Calculate the initial residual inner product as the sum of `r[j] * z[j]`.

Initialise `rz_old` as the dot product of the residual and preconditioned residual. Separately initialise `rz_new` to 1.0.

Repeat while the iteration count is below the maximum and `rz_new` is strictly greater than the absolute tolerance.

During each iteration, calculate the operator result and its dot product with the search direction. If this denominator is zero or `rz_old` is zero, immediately break out of the PCG loop. Do not substitute a zero step and continue.

Otherwise, update the solution, residual, and preconditioned residual; calculate a fresh `rz_new` from the updated residual and preconditioned residual; use it to calculate beta; update the search direction; and finally assign `rz_old = rz_new`.

Do not add any extra residual-sign test, relative tolerance, norm calculation, or additional stopping condition.

Return the solution vector.

#### Total-variation-regularized derivative

Implement TVRegDiff so its behaviour matches the R `tvdiff` method used by the source analysis.

The input is a non-empty density list of length n. Here n is the number of density values, `len(data)`. This differs from the operator sections above, where n is one less than the length of the list passed in. Do not set n to `len(data) - 1`. The output must contain n+1 values and lie on a grid staggered by half a step relative to the input data.

Set `dx` to 1 divided by n and set the inverse grid spacing to 1 divided by `dx`.

Initialise the derivative estimate `u` as follows:

- begin with zero
- append each successive difference, data[i+1] minus data[i]
- finish with another zero

Thus `u` has n+1 values.

Construct `atb` by subtracting every data value from the first data value, then applying the adjoint antidifferentiation operation.

Perform `TV_ITER + 1` outer updates, meaning eleven updates when `TV_ITER` is ten.

For every outer update:

1. Calculate n weights. For each adjacent pair of derivative values, divide their difference by `dx`. The weight is the reciprocal square root of that squared derivative difference plus epsilon.
2. Construct the diagonal of the symmetric tridiagonal diffusion operator. At index j, add weight j when j is below n and weight j-1 when j is above zero. Multiply the sum by the inverse grid spacing.
3. Construct the off-diagonal as negative weight j times the inverse grid spacing.
4. Apply the tridiagonal operator to the current derivative estimate.
5. Apply A-prime(A(u)).
6. Build vector `g` as A-prime(A(u)) plus `atb` plus alpha times the tridiagonal result.
7. Build the inverse preconditioner at each position as the reciprocal of alpha times diagonal-plus-one

i.e. `1/(alpha * (diagonal + 1))`

8. Solve the linear system for correction vector `s` with the PCG solver.
9. Replace every derivative value with the old value minus its correction.

Return the final derivative list.

#### Required validation in Round 2

Use short numeric test lists to check and print:

- that A maps length n+1 to n
- that A-prime maps length n to n+1
- that tridiagonal multiplication returns n+1 values
- that TVRegDiff returns one more value than the input density
- that all returned values are finite ordinary numbers
- that TVRegDiff applied to `[0.0, 0.1, 0.4, 0.3, 0.1, 0.0]` returns exactly 7 values, each within 0.000001 of `[0.550282, 0.550528, 0.556521, 0.556488, -0.755048, -0.757748, -0.757737]` (expected values are rounded to six decimal places)

Print PASS or FAIL for every check. Do not proceed to Round 3 unless every numerical check passes. If any check fails, correct the implementation and repeat Round 2.

Also implement and validate the run-length encoding and feature-calling procedures described in Round 3 using the synthetic fixtures below.

##### Synthetic feature-calling fixtures

These fixtures are artificial unit tests derived directly from the indexing and feature-calling rules in this document. They are not observations from the supplied BAM, were not selected from the publication’s expected BED files, and do not represent additional biological evidence.

Use window starts `[100, 200, 300, 400, 500]` and window ends `[150, 250, 350, 450, 550]` to check and print all of the following:

- A run with value -1 produces a left fork, and a run with value +1 produces a right fork.
- Runs `[(-1, 1, 1), (+1, 2, 2)]` produce an origin spanning `[100, 250]`, the two windows on opposite sides of the boundary.
- Runs `[(+1, 1, 1), (-1, 2, 2)]` produce a terminus spanning `[100, 250]`, the two windows on opposite sides of the boundary.
- Runs `[(-1, 1, 1), (0, 2, 4), (+1, 5, 5)]` produce an origin spanning `[200, 450]`, the complete flat run.
- Runs `[(+1, 1, 1), (0, 2, 4), (-1, 5, 5)]` produce a terminus spanning `[200, 450]`, the complete flat run.

Print whether every synthetic feature-calling result equals its stated expected value. Do not proceed to Round 3 unless all synthetic fixtures pass. These fixtures supplement the general rules; do not special-case their coordinates or values in the final pipeline.

Do not attempt to prove the numerical method or compare against an external package.

Update `TODO.md` to mark the TVRegDiff implementation item complete.

Write `round2_notes.txt` stating that all numerical helper procedures and synthetic feature-calling fixtures were validated and listing the exact parameter values.

Call `continue_thinking()`.

—

##### Round 3 — run the complete calling pipeline

Round 3 must use at least two execution rounds:

1. Round 3A must read the BAM, apply the alignment and thymidine filters, calculate the centred density windows, save compact per-read density/window-coordinate data to a text file, and end with `continue_thinking()`.
2. Round 3B must redefine the required parameters and numerical and feature-calling procedures, read the saved window data, call the features, write all four BED files, and print the final summary.

Split Round 3B across further execution rounds if needed to avoid response truncation or recover from an execution failure. Save compact intermediate data and call `continue_thinking()` after every incomplete execution. Continue automatically until all four BED files have been written successfully.

Do not spend a separate execution merely announcing that Round 3 cannot fit. Use the execution to perform useful work.

Read the BAM path from `input_info.txt`.

Redefine every parameter and every helper procedure. No definitions from Round 2 remain in memory.

In addition to the numerical procedures above, implement the windowing and feature-calling procedures below.

#### B/(B+T) density windows

Implement a procedure that receives parallel lists:

- genomic thymidine positions
- binary BrdU calls at those positions

Windows are defined by counts of thymidines, not by a fixed number of base pairs.

If fewer than `WINDOW` thymidines are present, return a marker indicating that no windows can be calculated.

Calculate the number of complete windows as:

the integer quotient of `(number of thymidines - WINDOW)` divided by `STEP`, plus one.

Centre the window grid on the available thymidines. Calculate how many thymidines are unused after fitting all complete windows, and assign half of that unused count before the first window. Integer division is required, so an odd leftover leaves the extra thymidine at the other end.

Build a cumulative sum of the binary calls beginning with an initial zero.

For each window:

1. Calculate its thymidine-list offset as `STEP` times the window index plus the centring adjustment.
2. Calculate positive calls using the cumulative-sum difference across exactly `WINDOW` thymidines.
3. Divide the positive count by `WINDOW` as a float.
4. Record the genomic coordinate of the first thymidine in the window.
5. Record the genomic coordinate of the final thymidine in the window.

Return three parallel lists:

- BrdU density
- window start coordinate
- window end coordinate

Do not sort the positions unless inspection shows that `bam_mods()` failed to return them in reference order. The intended behaviour is to preserve the modification-table order.

Preserve the reference script’s behaviour for reference positions. Do not introduce an additional filter for `ref_pos == -1`; append the shifted reference position exactly as described below.

#### Run-length encoding

Convert a list of gradient classifications into maximal runs of equal values.

Each run must contain:

- the run value
- a one-based inclusive start index
- a one-based inclusive end index

Return an empty list for empty input.

Do not sort the runs.

#### Fork calls

A maximal run with gradient value -1 is one leftward replication fork.

A maximal run with gradient value +1 is one rightward replication fork.

For a selected run, convert it to a genomic interval using:

- the start coordinate of the first window in the run
- the end coordinate of the final window in the run

Remember that run indices are one-based while list indices are zero-based.

#### Origin and terminus calls

Origins and termini are detected from changes in fork direction.

For an origin, use feature value +1. This represents a leftward fork followed along the reference by a rightward fork: a diverging pair.

For a terminus, use feature value -1. This represents a rightward fork followed by a leftward fork: a converging pair.

The two directional runs may be adjacent or may have exactly one intervening run of flat windows.

For every run except the last, calculate a `vergence` score:

- add one when the current run value equals negative feature
- add one when the next run value equals feature
- add one when a run two positions ahead exists and its value equals feature

A feature is called only when the score is exactly two.

Adjacent maximal runs cannot share the same value, so the two look-ahead conditions cannot both be satisfied simultaneously.

After finding a valid junction, examine the run immediately after the first directional fork.

When this run has value zero, the directional forks are separated by flat windows. Call the complete flat run as the origin or terminus interval, using the start of its first window and the end of its final window.

When the run immediately after the first fork is not flat, the two directional fork runs abut.

The called zone must span the two windows on opposite sides of the run boundary:

- its start is the start coordinate of the final window in the first fork run
- its end is the end coordinate of the first window in the second fork run

Because the runs use one-based inclusive indices but the coordinate lists use zero-based indices, obtain the start coordinate using:

the second run’s one-based start index minus 2

Obtain the end coordinate using:

the first run’s one-based inclusive end index directly as a zero-based index

Do not use the second run’s start index minus 1 for the start coordinate; that would begin the feature one window too late.

Return the feature intervals in discovery order without sorting.

—

#### Reading the modification records

Print that BrdU calls are being read from the chosen BAM.

Call `bam_mods()` on the complete BAM with tag `"T"` and no sampling. The file contains fewer than the sandbox’s 5,000-record default cap, so one call is sufficient. Do not add pagination, sampling, or optional filtering.

Print the number of records returned.

Create four initially empty collections:

- `left_forks`
- `right_forks`
- `origins`
- `termini`

Also initialise counters for:

- reads successfully analysed
- reads skipped for insufficient length or insufficient thymidines
- reads skipped because they contain no BrdU-positive windows
- unmapped reads
- reads skipped because of an exception

Process every returned record inside a `try/except` block.

##### Alignment filters

Read `alignment_type`.

Skip records whose alignment type is `"unmapped"`.

Read the alignment object. Calculate alignment length as alignment end minus alignment start.

Skip the record when this length is below 20,000 bases. Increment the short-read counter.

Assign strand `"-"` when the text `"reverse"` occurs in the alignment type. Otherwise assign strand `"+"`.

Use a coordinate shift of five on reverse reads and zero on forward reads.

##### Extract thymidine positions and calls

Create parallel empty lists for positions and binary calls.

Walk through every entry in the record’s modification table.

Ignore entries whose modification code is not `"T"`.

For every `[read position, reference position, probability]` triple in a matching entry:

- append reference position minus the strand-specific shift to the positions list
- append 1 when probability is at least 128
- otherwise append 0

The read position is not used.

Pass the two lists to the B/(B+T) window procedure.

When the procedure reports that fewer than 290 thymidines were available, increment the short-read counter and skip the read.

##### Skip completely flat reads

Inspect the density list.

When its maximum value is zero, the read has no BrdU calls in any window. Skip it and increment the flat-read counter.

This check must occur before TVRegDiff because a completely flat zero-density read causes numerical failure.

##### Estimate and classify the gradient

Apply TVRegDiff using the exact parameters listed above.

TVRegDiff returns one more value than the number of density windows. Discard the first derivative value so the remaining values align with the density windows.

Convert each remaining derivative value into a discrete gradient call:

- append +1 when the value is strictly greater than 1.0
- append -1 when the value is strictly less than -1.0
- otherwise append 0

Values exactly equal to either threshold are flat and therefore become zero.

Run-length encode the gradient calls.

Call:

- left forks from direction -1
- right forks from direction +1
- origins with feature +1
- termini with feature -1

##### Format the BED rows

Read the alignment contig and the record’s read identifier.

For every discovered feature interval, create one six-column, tab-separated BED row:

1. contig
2. genomic start
3. genomic end
4. read identifier
5. a literal period
6. strand

Append each row to the corresponding feature collection.

Increment the successfully analysed read counter after all feature classes for that read have been processed.

When an exception occurs, print the read identifier when available, print a concise description of the error, increment the exception counter, and continue with the next record.

—

#### Output files

Before processing the BAM, check whether any of the four intended paths already exist. If none exists, use `OUT_DIR = "monty_calls"`. If one or more exists, choose one new output directory for the whole run, such as `monty_calls_2`, incrementing the suffix until all four paths are unused. Use that same directory for every output file. Do not implement a separate unique-path search for each individual BED file.

Write the files in this exact order within the selected `OUT_DIR`:

1. `OUT_DIR/left_forks.bed`
2. `OUT_DIR/right_forks.bed`
3. `OUT_DIR/origins.bed`
4. `OUT_DIR/termini.bed`

Use `write_file()`.

Join the rows with newline characters and add one final newline when the collection is non-empty.

For an empty collection, write an empty string rather than a file containing a single blank line.

Do not add a BED header.

Preserve feature discovery order. Do not sort the output rows.

—

#### Final summary

Print:

- the total records returned by `bam_mods()`
- the number of reads successfully called
- the number of unmapped reads skipped
- the number skipped for short alignments or too few thymidines
- the number skipped for having no BrdU-positive windows
- the number skipped after exceptions
- the path and row count for each of the four output files

Print `Done` as the final line.

Update every completed item in the current TODO file. If `TODO.md` already exists and cannot be overwritten, write one concise final-status file rather than implementing elaborate per-file unique-name utilities.

Do not call `continue_thinking()` after the final output. If the code response is truncated or execution fails before the four BED files and final summary are produced, that was not the final execution: retry automatically in a shorter or split Round 3 execution.

### Supplementary Note 7: Simplified prompt for yeast fork-speed calling

This deliberately shorter prompt approximates the NanoForkSpeed pipeline of Theulot, Lacroix *et al.*[1], replacing its per-thymidine signal extraction, box and Gaussian smoothing and gap masking with sliding-window BrdU densities of 200 thymidines (step 100), a candidate-read prefilter, mitochondrial exclusion, three-window smoothing, read-end trimming, iterative Ramer-Douglas-Peucker simplification, segment-letter pattern matching and the published two-minute-pulse speed formula. Each session ran as in Supplementary Note 6, and outcomes were assessed by same-read interval overlap as described in Methods; Supplementary Tables 6 and 7 report the results. Each independent model session received the same initial request:

```
execute the instructions from Replication fork, initiation, and
termination calling from BrdU modBAM data in the yeast BAM file
in this directory
```

The exact appended system prompt was:

**Appended system prompt, Supplementary Note 7**

**Replication fork, initiation, and termination calling from BrdU modBAM data**

#### Objective

Read windowed BrdU modification densities from the indexed modBAM file in this directory and call, on every nuclear sequencing read:

- leftward replication forks, with a fork speed each
- rightward replication forks, with a fork speed each
- replication initiations
- replication terminations

Method: the BAM stores a BrdU pulse-chase experiment. During a 2-minute BrdU pulse, a moving replication fork raises BrdU density steeply from background to a peak; during the thymidine chase, BrdU density decays slowly while remaining above background. Following NanoForkSpeed, compute BrdU density in overlapping fixed-count thymidine windows along each read, smooth with a 3-window moving average, trim 1,250 bases from each alignment end, simplify each read's curve into piecewise linear segments with Ramer-Douglas-Peucker, classify each segment as background (`B`), flat above background (`A`), rising (`P`), or falling (`N`), match asymmetric fork patterns (`BP[PA]*N+` and `P+[NA]*NB`), and pair adjacent diverging or converging forks into initiations and terminations.

Write one six-column BED file per feature class.

#### Sandbox rules

- No third-party libraries. Only `re` and `json` are importable. Use plain lists, loops, built-ins, and `re`.
- Use the sandbox helpers `ls()`, `peek()`, `window_reads()`, `write_file()`, `read_file()`, and `continue_thinking()`. Do not use `bam_mods()`.
- Do not use `assert`. Do not call `.sort()` on lists. Do not compare tuples.
- Format numbers only with f-strings such as `f"{x:.6f}"`. The `%` operator does not accept floats here and `format()` is missing.
- Wrap each per-read analysis in `try/except`; on error, print the read id and a short message, then continue with the next read.
- Variables do not persist between execution rounds. Save anything needed later to a file and redefine all parameters and helper functions in every round.
- Suggested split: Round 1 — find the BAM with `ls()`, inspect it with `peek()`, call `window_reads()` once, keep only candidate reads, save their alignment bounds and windows compactly to a text file, and end with `continue_thinking()`. Round 2 — reload the saved windows, run the fixture checks, call forks, initiations, and terminations, write the four BED files, and print the fi-

nal summary. Split further if a response would be too long; end every incomplete round with `continue_thinking()` and omit it only in the final round. If code fails or is truncated, retry automatically with shorter or split code.

#### Parameters

Redefine these in every round:

| Meaning | Value |
| --- | ---: |
| Output directory | `monty_calls` |
| Modification tag | `"B"` |
| Thymidines per window | 200 |
| Thymidines per step | 100 |
| Window operation | `"density"` |
| Minimum alignment length | 5,000 bases |
| Candidate high density | 0.10 |
| Candidate low density | 0.02 |
| Smoothing window | 3 consecutive windows |
| Read-end trim | 1,250 bases per end |
| RDP vertical tolerance (`epsilon`) | 0.10 |
| Background mean-density threshold (`b2a`) | 0.02 |
| Minimum segment slope | 0.25 (density change per 100,000 bases) |
| BrdU pulse duration | 2 minutes |

#### Step 1 — windowed densities and candidate reads

Call `window_reads()` on the BAM once with `tag="B"`, `win=200`, `step=100`, `win_op="density"`, `min_align_len=5000`, `limit=30000`, and no other filtering, sampling, or pagination. If it returns 30,000 records, stop and report the truncation instead of analysing a partial dataset.

Each returned record has `read_id`, `alignment_type`, an `alignment` object with `contig`, `start`, and `end`, and a `mod_table` list. For each record:

- Skip records whose `alignment_type` is `"unmapped"` or whose `alignment.contig` is `"chrM"` (mitochondrial DNA is excluded).
- Strand is `"-"` when the text `"reverse"` occurs in `alignment_type`, otherwise `"+"`.
- Take the record's `mod_table` entries in the returned order. From every data tuple `[win_start, win_end, win_val, mean_base_qual, ref_win_start, ref_win_end]`, skip tuples whose `ref_win_start` is -1. Keep two parallel per-read lists: window centre `x = (ref_win_start + ref_win_end) // 2` and density `v = win_val`. Windows are already in ascending reference order; do not sort them.
- Keep a read as a candidate only when it has at least 4 windows, at least one density `>= 0.10`, and at least one density `<= 0.02`. Drop all other reads.

#### Step 2 — smoothing and read-end trimming

For each candidate read with `n` windows, compute smoothed densities `s[i]` as the arithmetic mean of `v` over indices `max(0, i - 1)` through `min(n - 1, i + 1)` inclusive (2 windows at the ends, 3 in the interior).

Then trim read ends by keeping only windows whose centre satisfies `alignment.start + 1250 <= x[i] <= alignment.end - 1250` (matching the 1,250-base border removed by NanoForkSpeed's 2,500-base centred smoother). Discard the read if fewer than 4 windows remain.

#### Step 3 — Ramer-Douglas-Peucker simplification and segment labels

Simplify the trimmed curve `(x[0..m-1], s[0..m-1])` with iterative Ramer-Douglas-Peucker using vertical tolerance `epsilon = 0.10`:

- Mark endpoints `0` and `m - 1` as kept and push `(0, m - 1)` onto a stack (store spans as two parallel integer lists or small `[a, b]` lists rather than comparing tuples).
- While the stack is non-empty, pop `(a, b)`. If `b <= a + 1`, continue. Otherwise, for each interior index `i` from `a + 1` to `b - 1`, compute the straight-line value `y_line = s[a] + (s[b] - s[a]) * (x[i] - x[a]) / (x[b] - x[a])` (or `s[a]` if `x[b] == x[a]`) and vertical distance `d = abs(s[i] - y_line)`.
- Let `best` be the first interior index achieving the largest `d`. If that largest `d > 0.10`, mark `best` as kept and push `(a, best)` and `(best, b)`.

Collect the kept vertex indices in ascending order. Require at least 4 vertices (at least 3 segments); otherwise discard the read.

For each consecutive vertex pair `(ia, ib)`, define one segment spanning `x0 = x[ia]` to `x1 = x[ib]`:

- `mean_b` = arithmetic mean of smoothed densities `s[ia]` through `s[ib]` inclusive.
- `slope` = `(s[ib] - s[ia]) / (x1 - x0) * 100000` (or `0.0` if `x1 == x0`).
- Assign one segment letter: `"B"` when `mean_b < 0.02`; else `"A"` when `abs(slope) < 0.25`; else `"P"` when `slope > 0`; else `"N"`.

#### Step 4 — fork, initiation, and termination calling

Concatenate the read’s segment letters into a string `pat` and search `pat` independently for each fork direction with `re.finditer()`. For any regex match `m`, let `lo = m.start()` and `hi = m.end() - 1` be its first and last segment indices (inclusive):

- **Rightward forks**: match `BP[PA]*N+`. Reject the match when immediately followed by `"B"` (`hi + 1 < len(pat)` and `pat[hi + 1] == "B"`). Otherwise walk `mid` downward from `hi` while `pat[mid] == "N"` so `mid` is the last segment of the leading `BP[PA]*` prefix. Set `X0 = seg[lo].x1`, `X1 = seg[mid].x1`, `X2 = seg[hi].x1`.
- **Leftward forks**: match `P+[NA]*NB`. Reject the match when immediately preceded by `"B"` (`lo > 0` and `pat[lo - 1] == "B"`). Otherwise walk `mid` upward from `lo` while `pat[mid] == "P"` so `mid` is the first segment of the trailing `[NA]*NB` suffix. Set `X0 = seg[hi].x0`, `X1 = seg[mid].x0`, `X2 = seg[lo].x0`.
- `X0` is the pulse start, `X1` is the pulse end, and `X2` is the chase end. Fork speed = `round(abs(X1 - X0) / 2)` in bases per minute (2-minute pulse).

Order the read’s kept forks by ascending `X0` using a simple swap loop (no `.sort()`, no tuple comparison). For every adjacent pair of kept forks on the read:

- leftward then rightward — one initiation spanning `min(X0_left, X0_right)` to `max(X0_left, X0_right)`.
- rightward then leftward — one termination spanning `min(X1_right, X1_left)` to `max(X1_right, X1_left)`.

Check your implementation with these fixtures before the full run. Apply Steps 2–4 without read-end trimming, using window centres `0, 1000, 2000, ...`:

- values `[0.0, 0.0, 0.0, 0.0, 0.0, 0.25, 0.50, 0.50, 0.50, 0.50, 0.50, 0.50, 0.50, 0.35, 0.20, 0.05]` give `pat = "BPAN"` and one rightward fork with `X0 = 3000`, `X1 = 11000`, `X2 = 15000`, speed `4000`.
- values `[0.10, 0.20, 0.30, 0.40, 0.20, 0.0, 0.0, 0.0, 0.0, 0.0, 0.20, 0.40, 0.30, 0.20, 0.10]` give `pat = "PNBPN"`, one leftward fork (`X0 = 6000, X1 = 3000, X2 = 0`, speed `1500`), one rightward fork (`X0 = 8000, X1 = 11000, X2 = 14000`, speed `1500`), and one initiation spanning `6000` to `8000`.

- values `[0.0, 0.0, 0.0, 0.0, 0.25, 0.50, 0.30, 0.10, 0.30, 0.50, 0.25, 0.0, 0.0, 0.0, 0.0]` give `pat = "BPNPNB"`, one rightward fork (`X0 = 2000`, `X1 = 5000`, `X2 = 7000`, speed `1500`), one leftward fork (`X0 = 12000`, `X1 = 9000`, `X2 = 7000`, speed `1500`), and one termination spanning `5000` to `9000`.
- values `[0.0, 0.0, 0.0, 0.0, 0.25, 0.50, 0.25, 0.0, 0.0, 0.0, 0.0]` give `pat = "BPNB"` and no forks (both sides touch background).
- values `[0.0, 0.0, 0.0, 0.0, 0.0, 0.0, 0.0, 0.0, 0.0, 0.0, 0.18, 0.18, 0.0, 0.0, 0.0, 0.25, 0.35]` give `pat = "BNP"` and no forks (no rising `P` segment between `B` and `N`).

#### Step 5 — output and summary

Write one six-column, tab-separated BED row per feature: contig, start, end, read id, score, strand.

- Forks: start = `min(X0, X2)`, end = `max(X0, X2)`, score = fork speed in bases per minute.
- Initiations and terminations: score = `0`.

If any intended output path already exists, pick one fresh directory for the whole run (`monty_calls_2`, `monty_calls_3`, …). Write, in this order:

1. `monty_calls/left_forks.bed`
2. `monty_calls/right_forks.bed`
3. `monty_calls/initiations.bed`
4. `monty_calls/terminations.bed`

Use `write_file()`. Join rows with newlines and end non-empty files with one final newline; write an empty string for an empty class. No headers. Keep discovery order; do not sort rows.

Finally print: total records returned, candidate reads, reads with at least one kept fork, the path and row count of each BED file, and the median fork speed in bases per minute, then `Done` as the last line.

### Supplementary Note 8: Simplified prompt for human replication-fork calling

The data and reference calls are described in Methods. The input for each condition was a subsampled dual EdU/BrdU R10 modBAM from untreated or ATR-inhibited RPE1 cells[2]. The reference calls were generated by running `DNAscent forkSense --order EdU,BrdU --markForks` at DNAscent 4.2.1 (commit `e830fe7`) on each complete subsampled modBAM and then keeping forks on alignments of at least 20 kb, the length threshold used by the prompt.

Each independent model session received the same initial request:

```
execute the instructions from Replication-fork calling from
EdU/BrdU modBAM data in the human BAM file in this directory
```

The appended prompt specified a deliberately simplified approximation of forkSense that reported leftward and rightward fork intervals without calculating a fork-stall score.

Each of GPT-6.2 Astra, Claude Opus 5.5 and Qwen3.8-27B was evaluated in ten independent sessions per condition through OpenRouter, giving sixty sessions; Supplementary Table 8 reports the run-level outcomes. All sixty sessions wrote both fork files. Fifty-eight produced identical calls within each condition. Qwen3.8-27B untreated run 6 called all 225 majority forks plus two extra forks (one leftward and one rightward), and ATR-inhibited run 7 emitted read-relative rather than reference coordinates (pooled F1 0.000).

Both the prompt-derived and reference calls showed shorter tracks under ATR inhibition (Fig. 2D and 2E).

The exact appended system prompt, used unchanged for both conditions, was:

**Appended system prompt, Supplementary Note 8**

**Replication-fork calling from EdU/BrdU modBAM data**

#### Objective

Read windowed EdU and BrdU modification densities from the indexed modBAM file in this directory and call, on every mapped alignment:

- leftward replication forks
- rightward replication forks

Method: the BAM stores a dual-analogue pulse-chase experiment in which EdU was pulsed first and BrdU second (order EdU,BrdU). A moving replication fork therefore incorporates a stretch of EdU followed immediately by a stretch of BrdU along its direction of travel. A rightward-moving fork leaves an EdU-dense segment on its left directly abutting a BrdU-dense segment on its right; a leftward-moving fork is the mirror image (BrdU-dense then EdU-dense). Compute EdU and BrdU density in fixed-count thymidine windows along each alignment, smooth across neighbouring windows, label each window by net analogue density, collapse labels into segments, trim fading segment edges, stitch short patchy gaps within each analogue, and pair adjacent EdU/BrdU segments into forks while splitting shared segments at their midpoint.

Write one six-column BED file per fork direction.

#### Sandbox rules

- No third-party libraries. Only `re` and `json` are importable; neither is needed. Use plain lists, loops, and built-ins.
- Use the sandbox helpers `ls()`, `peek()`, `window_reads()`, `write_file()`, `read_file()`, and `continue_thinking()`. Do not use `bam_mods()`.
- Do not use `assert`. Do not call `.sort()` on lists. Do not compare tuples.

- Format numbers only with f-strings such as `f"{x:.6f}"`. The `%` string formatting operator does not accept floats here and `format()` is missing.
- Wrap each per-alignment analysis in `try/except`; on error, print the read id and a short message, then continue with the next alignment.
- Variables do not persist between execution rounds. Save anything needed later to a file and redefine all parameters and helper functions in every round.
- Suggested split: Round 1 — find the BAM with `ls()`, inspect it with `peek()`, call `window_reads()` once for EdU and once for BrdU, align the two window lists per alignment, save the per-alignment window densities compactly to a text file, and end with `continue_thinking()`. Round 2 — reload the saved windows, run the fixture checks, call forks, write the two BED files, and print the final summary. Split further if a response would be too long; end every incomplete round with `continue_thinking()` and omit it only in the final round. If code fails or is truncated, retry automatically with shorter or split code.

#### Parameters

Redefine these in every round:

| Meaning | Value |
| --- | ---: |
| Output directory | `monty_calls` |
| EdU modification tag | `"e"` |
| BrdU modification tag | `"b"` |
| Thymidines per window (and per step) | 100 |
| Window operation | `"density"` |
| Minimum alignment length | 20,000 bases |
| Analogue order | EdU then BrdU |
| Smoothing window | 3 consecutive windows |
| Net-density threshold | 0.4 |
| Minimum segment span | 1,000 bases |
| Minimum segment span for edge trimming | 5,000 bases |
| Edge-trimming fraction of middle-third mean | 0.95 |
| Maximum stitch gap (same analogue) | 3,000 bases |
| Maximum gap between paired segments | 5,000 bases |

#### Step 1 — windowed EdU and BrdU densities

Call `window_reads()` twice on the BAM, with no sampling or pagination:

- once with `tag="e"`, `win=100`, `step=100`, `win_op="density"`, `min_align_len=20000`, `limit=20000`;
- once with `tag="b"` and the same other arguments.

If either call returns exactly 20,000 records, stop and report the truncation instead of analysing a partial dataset.

Each call returns one record per alignment. A record has `read_id`, `alignment_type`, an `alignment` object with `contig`, `start`, `end`, and a `mod_table` list. For the matching tag, `mod_table` holds one entry whose `data` is a list of window tuples `[win_start, win_end, win_val, mean_base_qual, ref_win_start, ref_win_end]`; `win_val` is the fraction of the 100 thymidines in the window called for that analogue, and `ref_win_start` / `ref_win_end` are the window's reference coordinates.

Skip records whose `alignment_type` is `"unmapped"`. Match the two calls' records by the string alignment key `f"{read_id}|{contig}|{start}|{end}|{alignment_type}"` so primary and supplementary alignments of the same read are analysed separately (if an identical key appears more than once in a call, keep only its first record). For each alignment present in both calls:

- Strand is `"-"` when the text `"reverse"` occurs in `alignment_type`, otherwise `"+"`.
- Take the tag entry’s `data` tuples in the returned order. Skip any tuple whose `ref_win_start` is -1. The EdU and BrdU calls share identical window boundaries in the same order, so align them by position: keep four parallel per-alignment lists — raw EdU density (`ev`, from `win_val` of the `e` call), raw BrdU density (`bv`, from `win_val` of the `b` call), window start (`ref_win_start`), and window end (`ref_win_end`). Windows are already in ascending reference order; do not sort them.
- Keep an alignment only when it has at least 5 windows.

#### Step 2 — smoothing and window labels

For each window index `i` of an alignment of `n` windows, compute smoothed densities `se[i]` and `sb[i]` as the arithmetic mean of `ev` and `bv` over indices `max(0, i - 1)` through `min(n - 1, i + 1)` inclusive (2 windows at the read ends, 3 in the interior).

Label window `i` by its smoothed net density:

- `"E"` (EdU-dense) when `se[i] - sb[i] >= 0.4`;
- `"B"` (BrdU-dense) when `sb[i] - se[i] >= 0.4`;
- `"."` (flat) otherwise.

#### Step 3 — segments, edge trimming, and gap stitching

Collapse each alignment’s labels into maximal runs of identical labels. Discard every flat (`"."`) run and every `"E"` or `"B"` run whose genomic span (`ref_win_end` of its last window minus `ref_win_start` of its first window) is less than 1,000 bases. Keep surviving segments in ascending reference order, recording each segment’s label, first window index `a`, last window index `b`, start `ref_win_start[a]`, and end `ref_win_end[b]`.

Next, trim fading edges on every kept segment whose span (`ref_win_end[b] - ref_win_start[a]`) is at least 5,000 bases:

- Let `L = b - a + 1` and compute the raw (unsmoothed) net density for each window `j` in `a..b` (`ev[j] - bv[j]` for `"E"`, `bv[j] - ev[j]` for `"B"`).
- Smooth those `L` values within the segment only using a 3-window moving average: for each local index `idx` in `0..L-1`, compute `seg_net[idx]` as the arithmetic mean over `max(0, idx - 1)` through `min(L - 1, idx + 1)` inclusive (so windows outside the segment never pull down the edges).
- Let `m1 = int(0.33 * L)` and `m2 = int(0.66 * L)`. If `m2 > m1`, compute `trim_thresh` as `0.95` times the arithmetic mean of `seg_net[m1:m2]` (slice indices `m1` up to `m2`, exclusive).
- Advance `na` upward from `a` while `na <= b` and `seg_net[na - a] < trim_thresh`. Pull `nb` downward from `b` while `nb > na` and `seg_net[nb - a] < trim_thresh`.
- If `na <= nb`, replace `(a, b)` with `(na, nb)` and update start/end to `ref_win_start[na]` and `ref_win_end[nb]`.

Then stitch patchy same-analogue segments: walk the trimmed segments in order and merge a segment into the previous segment whenever both have the same label (`"E"` and `"E"`, or `"B"` and `"B"`) and the gap between them (current segment’s start minus previous segment’s end) is less than 3,000 bases. Because segments are in ascending order, two same-label segments are adjacent only when no opposite-label segment lies between them. Update the merged segment’s `b` and `end` to those of the merged-in segment.

#### Step 4 — fork calling and midpoint splitting

Walk the stitched segments in order and accept every adjacent pair `(k, k+1)` whose labels differ (`"E"` then `"B"`, or `"B"` then `"E"`) and whose gap (segment `k+1`’s start minus segment `k`’s end) is less than 5,000 bases. Count how many accepted pairs each segment participates in (`partners[k]`, at most 2).

Emit one fork per accepted pair `(k, k+1)`:

- Fork start is `(seg[k].start + seg[k].end) // 2` when `partners[k] == 2` (shared segment), otherwise `seg[k].start`.
- Fork end is `(seg[k+1].start + seg[k+1].end) // 2` when `partners[k+1] == 2`, otherwise `seg[k+1].end`.
- `"E"` then `"B"` is a rightward fork; `"B"` then `"E"` is a leftward fork.

Check your implementation with these fixtures before the full run. Each uses 28 contiguous 500-base windows with starts `0, 500, 1000, ..., 13500` and ends `499, 999, 1499, ..., 13999`:

- EdU `[0.8]*4 + [0.0]*24` with BrdU `[0.0]*6 + [0.8]*4 + [0.0, 0.0] + [0.9]*9 + [0.5]*3 + [0.0]*4` give labels `EEEE..BBBB..BBBBBBBBBBB.....` and one rightward fork from 0 to 9999 (verifies stitching across the 2-window dip and within-segment smoothed trimming of the fading right tail).
- EdU `[0.0]*6 + [0.8]*8 + [0.0]*14` with BrdU `[0.8]*5 + [0.0]*10 + [0.8]*5 + [0.0]*8` give labels `BBBBB.EEEEEEEE.BBBBB........`, one leftward fork from 0 to 4999, and one rightward fork from 4999 to 9999 (verifies midpoint splitting of the shared EdU segment).
- EdU `[0.0]*2 + [0.8, 0.8] + [0.0]*24` with BrdU `[0.0]*6 + [0.8]*6 + [0.0]*16` give labels `..EE..BBBBBB................` and no fork, because the two-window EdU span (999 bases) is less than 1,000 bases.

#### Step 5 — output and summary

Write one six-column, tab-separated BED row per fork: contig, start, end, read id, a literal period (`.`), strand.

If any intended output path already exists, pick one fresh directory for the whole run (`monty_calls_2`, `monty_calls_3`, …). Write, in this order:

1. `monty_calls/leftForks.bed`
2. `monty_calls/rightForks.bed`

Use `write_file()`. Join rows with newlines and end non-empty files with one final newline; write an empty string for an empty class. No headers. Keep discovery order; do not sort rows.

Finally print: total records returned per tag, alignments analysed, leftward and rightward fork counts, and the path and row count of each BED file. Then print `Done` as the last line.

### Supplementary Note 9: Saved fork-calling code applied to the complete RPE1 datasets

The fork-calling sessions of Supplementary Note 8 used approximately 1-GB random subsamples. To show that code developed on a subsample with an LLM can be scaled to a complete dataset without further LLM invocation, the two code blocks of Qwen3.8-27B untreated session 1 were copied verbatim from its HTML transcript, in order, into the script `nanalogue_sandboxExecDemo_forkSense.py`, as in Supplementary Note 4; the session’s last block only printed a summary and was not copied.

The saved code was written for a subsample: it reads all records in a single `window_reads()` call, which the sessions limited to 20,000 records (with a 50 MB file-read limit). We therefore edited the script so that it calls `window_reads()` once per contig rather than once per file, raises its record limit from 20,000 to 100,000, frees each contig’s records after processing and drops the unused whole-file fetch from block 1. The fork-calling logic, its test cases and the BED output format were left unchanged. We ran the edited script once on each complete modBAM with `nanalogue-sandbox-exec`, raising only the sandbox’s record, memory, allocation and time limits. The untreated run took 50.9 min with a peak memory use of 13.4 GB, and the ATR-inhibited run took 23.7 min with 7.5 GB. On both subsamples, the edited script produced the same calls as the verbatim script.

The reference was DNAscent 4.0.3 forkSense (`--order EdU,BrdU --markOrigins --markTerminations --markForks`) run on each complete modBAM, restricted afterwards to forks on alignments of at least 20 kb. Calls were matched by the same-read interval-overlap pairing used for Supplementary Table 8 (Supplementary Table 9). Track-length distributions are shown in Supplementary Fig. 10.

Both call sets, on the complete data and on the subsamples, showed shorter replication tracks after ATR inhibition (Supplementary Table 10). For each call set, this shortening of the median track length was smaller on the complete data than on the subsample, but the bootstrap confidence intervals of the two estimates overlap. On the complete data, the median track lengths of the two call sets differed by 0.5–1.1% (Supplementary Table 9), much less than the 13.2% and 13.7% shortening that each detected after ATR inhibition.

### Supplementary Note 10: Detailed nanalogue-chat prompt for measuring methylation recovery on nascent DNA

Unlike the replication analyses of Supplementary Notes 6–8, this analysis has no dedicated tool to approximate. This note gives the detailed prompt we wrote for nanalogue-chat to measure methylation recovery on the HCT116 BrdU pulse-pair dataset of Rojat *et al.*[3] (Methods). It names nanalogue-chat's functions, such as `window_reads()` and `bam_mods()`, and the order of its rounds, which nanalogue-chat needs because variables do not persist between sandbox executions. Supplementary Note 11 gives the shorter prompt for general coding agents without nanalogue-chat.

Each nanalogue-chat session received the same initial request:

```
execute the instructions under Locus-matched CpG methylation recovery in BrdU-free stretches of
nascent DNA on the BAM files in this directory
```

The exact appended system prompt was:

**Appended system prompt, Supplementary Note 10**

**Locus-matched CpG methylation recovery in BrdU-free stretches of nascent DNA**

#### What this measures

The directory pairs a BrdU-detect BAM (`barcodeNN.detect.mod.sorted.bam`, BrdU calls under mod code `T`) with a methylation BAM (`barcodeNN.r9_5mc_5hmc.sorted.bam`, 5mC and 5hmC calls under `C+m` and `C+h`) for four HCT116 samples harvested 10, 20, 30 and 45 min after two short BrdU pulses (barcodes 06, 10, 11 and 12). Reads with a lot of BrdU are newly replicated (nascent); reads with almost none are parental. Comparing CpG methylation between the two shows how quickly methylation on new DNA catches up with the old. Every `C+m` or `C+h` call can be treated as a CpG, because the modification caller only calls methylation in CpG context.

This analysis refines a simple pooled comparison in three ways:

- **Compare like with like.** Nascent DNA is not spread evenly over the genome, and methylation varies between regions. So reads are grouped by 50 kb locus and alignment strand, parental reads are taken only from loci that also have nascent reads, and every locus counts equally in the average.
- **Avoid the BrdU itself.** BrdU in a nascent read may distort the methylation calls around it. So in nascent reads, count only calls inside 300-thymidine windows with BrdU density below 0.10.
- **Use confident calls and give an uncertainty.** Drop calls whose combined 5mC and 5hmC probability is between 25% and 75%, and give each gap a 95% bootstrap confidence interval over loci.

#### Execution discipline — read this first

Use exactly six rounds. At the end of Rounds 1 to 5, save all results to files and call `continue_thinking()`. Round 6 is the final round — no `continue_thinking()` call. Never assume any variable from a previous round is still in memory; it will not be. Always redefine parameters at the top of every round.

Keep large lists, such as read IDs and BrdU windows, in memory within a round. Write only the small per-locus count files described below, so no round has to read a large file back.

Only `re` and `json` can be imported; `random` is not available, so use the formula in Round 6 for the bootstrap. Do NOT use `assert` — use `print()` and `continue` instead. Do NOT call `sorted()` on a list of tuples. Wrap every per-read computation in a `try/except` block.

#### Parameters

Redefine these at the top of every round:

| Name | Variable | Value |
| --- | --- | --- |
| Contigs | `contigs` | chr1 to chr22, chrX, chrY |
| Window size and step (thymidines) | `win` | 300 |
| Nascent threshold (BrdU density) | `nascent_min` | 0.30 |
| Parental threshold (BrdU density) | `parental_max` | 0.10 |
| BrdU-free window threshold (BrdU density) | `free_max` | 0.10 |
| Minimum aligned length (bp) | `min_align_len` | 5000 |
| Minimum MAPQ, methylation BAM only | `mapq_min` | 20 |
| Locus size (bp) | `locus_bp` | 50000 |
| Confident call: unmethylated below, methylated at or above (raw C+m plus C+h probability) | `unmeth_max`, `meth_min` | 64, 192 |
| Minimum confident calls per locus, nascent and parental each | `min_calls` | 10 |
| Bootstrap resamples and seed | `n_boot`, `seed` | 2000, 1 |
| Records per call | `page_size` | 20000 |

#### Round 1 — discover, peek, save to files

Call `ls()` to list the BAM files, then call `peek()` on the barcode06 detect BAM and on the barcode06 methylation BAM. Write `TODO.md` with these six unchecked items and check them off as you go:

- Discover BAM files and peek at contigs and modification types
- Barcode 06: classify reads and count confident CpG calls per locus
- Barcode 10: classify reads and count confident CpG calls per locus
- Barcode 11: classify reads and count confident CpG calls per locus
- Barcode 12: classify reads and count confident CpG calls per locus
- Average over loci, bootstrap and write methylation_recovery_L3.tsv

Print the peek results and the list of contigs from the parameters that are present in both BAMs, then call `continue_thinking()`.

#### Rounds 2 to 5 — one barcode per round

Round 2 handles barcode 06, Round 3 barcode 10, Round 4 barcode 11 and Round 5 barcode 12. In each round, loop over the contigs and do the following for each one.

**Step A — classify reads on the detect BAM.** Call `window_reads()` on the detect BAM with `region=contig`, `win=300`, `step=300`, `win_op="density"`, `read_filter="primary_forward,primary_reverse"`, `min_align_len=5000` (aligned length, not read length), `limit=page_size` and `offset`. Do not filter on MAPQ here; the detect BAM has no usable MAPQ. Page through the contig: when a call returns exactly `page_size` records, call again with `offset` increased by `page_size`, until a page returns fewer. For each read, take the highest and the lowest BrdU density over all its windows (`max_density` and `min_density`). The read is nascent if `max_density >=`

`0.30` and `min_density < 0.10`, parental if `max_density < 0.10`, and skipped otherwise. A nascent read needs `min_density < 0.10` because only its BrdU-free windows are counted later. Give each classified read a locus key `f"{contig}:{tile}:{alignment_type}"`, where `tile = ((alignment start + alignment end) // 2) // 50000`. Store each classified read's `alignment_type` and locus key in two dictionaries keyed by read ID, `nascent` and `parental`. For nascent reads also store the BrdU-free windows: the reference start and end of every window with density below 0.10, skipping windows without reference coordinates (start below 0, or end not above start).

**Step B — look up the reads in the methylation BAM.** Keep only the parental reads whose locus key is also the locus key of at least one nascent read on this contig; use all of them, without sampling. Call `bam_mods()` on the methylation BAM twice, both with `region=contig`, `read_filter="primary_forward,primary_reverse"`, `mapq_filter=20`, `min_align_len=5000`, `limit=page_size` and `offset`, paging the same way: once with `read_id_set` set to the nascent read IDs, and once with `read_id_set` set to the kept parental read IDs.

**Step C — count confident CpG calls per locus.** Keep a methylation record only if its `alignment_type` equals the one stored for that read ID in Step A. The `C+m` and `C+h` tables of every read are on the + tag strand, so do not filter them by strand. For each kept record, start an empty dictionary for this read alone, then for every `(query_pos, ref_pos, prob)` triple in its `C+m` and `C+h` tables with `ref_pos >= 0`, add `prob` to that dictionary under `ref_pos`. Each key is one CpG call with summed probability `s`:

- drop the call if `64 <= s < 192`; otherwise it is confident, methylated if `s >= 192` and unmethylated if `s < 64`;
- in a nascent read, keep the call only if `ref_pos` lies inside one of that read's BrdU-free windows (`window start <= ref_pos < window end`);
- add the call to its read's locus key from Step A: one to total_nascent_calls or total_parental_calls, and, if it is methylated, also one to methylated_nascent_calls or methylated_parental_calls.

Never merge calls from different reads at the same reference position.

At the end of the round, write `loci_barcodeNN.tsv` (for example `loci_barcode06.tsv`) with a header and one row per locus key that has any calls: locus, total_nascent_calls, methylated_nascent_calls, total_parental_calls, methylated_parental_calls. Check off the barcode in `TODO.md`. Print the number of loci and the summed counts, then call `continue_thinking()`.

#### Round 6 — average over loci, bootstrap and write the table

Read the four `loci_barcodeNN.tsv` files. For each barcode, keep the loci with total_nascent_calls >= 10 and total_parental_calls >= 10, and sort them by locus key so the bootstrap is reproducible. For each kept locus compute `nascent_frac = methylated_nascent_calls / total_nascent_calls`, `parental_frac = methylated_parental_calls / total_parental_calls` and `diff = nascent_frac - parental_frac`. Then:

- `nascent_pct` = 100 × mean of nascent_frac over kept loci
- `parental_pct` = 100 × mean of parental_frac over kept loci
- `gap_pp` = 100 × mean of diff, which is nascent minus parental in percentage points
- `ci_lo_pp`, `ci_hi_pp`: a 95% bootstrap interval for `gap_pp`. Draw 2,000 resamples; each resample picks as many loci as there are kept loci, with replacement, and takes 100 × the mean of their diff. Pick each locus with this generator, restarting from `s = 1` for each barcode and continuing across that barcode's 2,000 resamples:

  ```
  s = (1664525 * s + 1013904223) % 4294967296
  index = s % number_of_kept_loci
  ```

  Sort the 2,000 resample means and take positions 50 and 1950 (counting from 0).

Write `methylation_recovery_L3.tsv`, tab-separated, with one row per barcode and the columns barcode, interval_min, loci, total_nascent_calls, methylated_nascent_calls, total_parental_calls, methylated_parental_calls, nascent_pct, parental_pct, gap_pp, ci_lo_pp, ci_hi_pp. Use interval_min 10, 20, 30 and 45 for barcodes 06, 10, 11 and 12, and fill each of the four call columns with its sum over the kept loci. Check off the last item in `TODO.md`.

#### Output shown to user

Print the table and a one-sentence plain-text summary of how the gap and its confidence interval change from 10 to 45 min.

### Supplementary Note 11: Short prompt for coding agents measuring methylation recovery on nascent DNA

We gave the task of Supplementary Note 10 to the general coding agents Claude Code and pi. They have none of nanalogue-chat's functions; they can read the BAM files with pysam, samtools or modkit, which were installed in their containers, so the detailed nanalogue-chat prompt does not apply to them. Their prompt is therefore shorter: it states the same read classes, windows, thresholds, tiles and minimum call counts as a user would without nanalogue-chat, leaving the choice of library, code structure and random-number generator to the agent. Supplementary Table 11 summarises the sessions of both prompts and Supplementary Fig. 11 shows the methylation recovery of each harness.

Each Claude Code and pi session received this prompt as its only user message:

**User message, Supplementary Note 11**

The BAM files in this directory pair a BrdU-detect file (barcodeNN.detect.mod.sorted.bam, BrdU calls under mod code T) with a methylation file (barcodeNN.r9_5mc_5hmc.sorted.bam, 5mC and 5hmC calls under C+m and C+h) for four HCT116 samples harvested 10, 20, 30 and 45 min after two short BrdU pulses (barcodes 06, 10, 11 and 12). I want to know how quickly CpG methylation on newly replicated DNA catches up with parental DNA. You can treat every C+m or C+h call as a CpG, because the modification caller only calls methylation in CpG context. Python 3 with pysam, numpy and pandas, samtools and modkit are installed; work in this directory and do not install anything else.

Use primary alignments with at least 5 kb of aligned length on chr1 to chr22, chrX and chrY. Measure BrdU along each read in the detect BAM in windows of 300 consecutive BrdU calls (step 300), where a window's density is the fraction of its calls with BrdU probability of at least 50%. The detect BAM has no usable MAPQ, so do not filter on it. Call a read nascent if its densest window is at least 0.30 and at least one window is below 0.10, and parental if every window is below 0.10. Look up the same reads in the methylation BAM, keeping primary alignments with MAPQ of at least 20 on the same contig and alignment strand.

For methylation, add the C+m and C+h probabilities at each aligned CpG of a read and keep only confident calls: methylated if the sum is at least 75%, unmethylated if it is below 25%. Nascent reads still contain the BrdU-labelled stretch itself, and BrdU may distort the methylation calls there, so in nascent reads count only calls inside windows with BrdU density below 0.10. Nascent DNA is not spread evenly over the genome, so compare like with like: assign each read to the 50 kb tile that contains its alignment midpoint, group reads by tile and alignment strand, use all parental reads from groups that also contain nascent reads, and keep groups with at least 10 confident calls in both nascent and parental reads. Average methylation over the kept groups with every group weighted equally, report the gap as nascent minus parental in percentage points, and give each gap a 95% bootstrap confidence interval by resampling groups (2,000 resamples, fixed seed).

Save one row per barcode as methylation_recovery_L3.tsv with the columns barcode, interval_min, loci, total_nascent_calls, methylated_nascent_calls, total_parental_calls, methylated_parental_calls, nascent_pct, parental_pct, gap_pp, ci_lo_pp and ci_hi_pp, where loci is the number of kept groups and the call columns are summed over them.

### Supplementary tables

#### Supplementary Table 1 | Code runs, code errors, wall time and cost of the OpenRouter sessions behind each LLM result.[a]

| Task | LLM | Code runs | Code errors | Wall time (min) | Cost (US$) |
| --- | --- | ---: | ---: | ---: | ---: |
| RNA-seq coverage | GPT-6.2 Astra | 9 (8–11) | 1.5 (0–3) | 1.2 (0.9–1.4) | 0.187 (0.136–0.289) |
| RNA-seq coverage | Claude Opus 5.5 | 11 (10–13) | 1 (0–3) | 1.6 (1.3–1.8) | 0.289 (0.206–0.337) |
| RNA-seq coverage | Qwen3.8-27B | 11.5 (9–16) | 3 (0–7) | 1.2 (0.6–4.4) | 0.039 (0.022–0.056) |
| Fiber-seq 6mA footprints | GPT-6.2 Astra | 6 (6–6) | 2 (2–2) | 1.2 (1.1–1.3) | 0.225 (0.221–0.329) |
| Fiber-seq 6mA footprints | Claude Opus 5.5 | 4 (4–5) | 0 (0–1) | 1.0 (1.0–1.3) | 0.213 (0.138–0.291) |
| Fiber-seq 6mA footprints | Qwen3.8-27B | 4 (4–6) | 0 (0–2) | 0.9 (0.5–1.4) | 0.028 (0.023–0.057) |
| Fiber-seq 5mC footprints | GPT-6.2 Astra | 6 (5–6) | 2 (1–2) | 1.2 (0.9–1.2) | 0.228 (0.216–0.249) |
| Fiber-seq 5mC footprints | Claude Opus 5.5 | 4 (4–4) | 0 (0–0) | 1.0 (0.9–1.1) | 0.218 (0.151–0.227) |
| Fiber-seq 5mC footprints | Qwen3.8-27B | 5 (4–6) | 0 (0–1) | 0.8 (0.6–2.2) | 0.024 (0.012–0.039) |
| Hereditary-cancer interrogation | GPT-6.2 Astra | 27 (24–33) | 3 (1–4) | 2.1 (1.8–6.4) | 0.315 (0.259–0.385) |
| Hereditary-cancer interrogation | Claude Opus 5.5 | 32 (27–37) | 3 (2–6) | 3.7 (3.1–6.4) | 0.803 (0.574–1.014) |
| Hereditary-cancer interrogation | Qwen3.8-27B | 29.5 (23–42) | 2.5 (1–14) | 1.2 (0.9–2.0) | 0.067 (0.037–0.089) |
| Human replication features | GPT-6.2 Astra | 9 (5–12) | 1.5 (0–4) | 2.4 (1.6–2.8) | 0.410 (0.240–0.512) |
| Human replication features | Claude Opus 5.5 | 6 (5–7) | 0 (0–1) | 2.1 (1.9–3.0) | 0.346 (0.266–0.586) |
| Human replication features | Qwen3.8-27B | 7 (6–14) | 1 (0–3) | 2.1 (1.1–2.8) | 0.068 (0.052–0.090) |
| Yeast fork speed | GPT-6.2 Astra | 5 (4–6) | 1 (1–2) | 1.6 (1.4–2.3) | 0.248 (0.215–0.374) |
| Yeast fork speed | Claude Opus 5.5 | 6 (5–7) | 2 (1–3) | 1.9 (1.6–2.0) | 0.242 (0.152–0.295) |
| Yeast fork speed | Qwen3.8-27B | 6.5 (6–12) | 1 (1–5) | 4.8 (0.7–9.0) | 0.077 (0.026–0.128) |
| RPE1 forks, untreated | GPT-6.2 Astra | 3.5 (2–6) | 0 (0–1) | 1.6 (1.5–1.9) | 0.114 (0.101–0.213) |
| RPE1 forks, untreated | Claude Opus 5.5 | 5 (3–6) | 0.5 (0–2) | 2.2 (1.5–2.6) | 0.156 (0.099–0.229) |
| RPE1 forks, untreated | Qwen3.8-27B | 6 (3–8) | 1 (0–2) | 1.9 (1.4–3.2) | 0.042 (0.014–0.095) |
| RPE1 forks, ATR-inhibited | GPT-6.2 Astra | 2.5 (2–4) | 0 (0–1) | 1.7 (1.5–1.7) | 0.104 (0.096–0.115) |
| RPE1 forks, ATR-inhibited | Claude Opus 5.5 | 5 (3–8) | 1 (0–1) | 2.4 (1.7–3.2) | 0.140 (0.119–0.201) |
| RPE1 forks, ATR-inhibited | Qwen3.8-27B | 7 (4–9) | 1 (0–3) | 2.2 (1.3–2.9) | 0.044 (0.029–0.081) |

[a] Each cell gives the median and, in parentheses, the range over the ten sessions of each model and task; tasks are listed in the order of Supplementary Tables 2–8. In `nanalogue-chat`, the model works by sending responses that the sandbox runs as Python; when a response returns an error, the error is passed back to the model, which then revises its code without user involvement. The Code runs column counts the model's responses that the sandbox ran, and the Code errors column those that returned an error, such as a Python error in the model's code, a final answer written as text rather than code, or a Python feature the sandbox does not support. Wall time runs from the launch of `nanalogue-chat` to the end of `/dump_llm_instructions` and includes the driver's own waiting: after sending each message, it waited 3 s and then checked the chat every 5 s. Up to eight sessions ran at once on a cloud computer (an Amp orb of size a1.3xlarge, with 16 virtual CPUs and 44 GB of memory), sharing its processors and memory for sandboxed code execution. Cost is the session's total of the per-request charges recorded by OpenRouter. For GPT-6.2 Astra and Claude Opus 5.5 these are the provider prices billed to the project's own API keys, and for Qwen3.8-27B they are the OpenRouter charges, which varied with the hosting provider. Across the 240 sessions, the models made 2,222 code runs, 325 of them with code errors; the 80 sessions of each model cost US$18.98 (GPT-6.2 Astra), US$23.66 (Claude Opus 5.5) and US$3.97 (Qwen3.8-27B) in total.

**Supplementary Table 2 | Cross-model outcomes for prompt-defined RNA-seq coverage generation.**[a]

| LLM/provider label | Exact model | Outcome | Comments |
| --- | --- | --- | --- |
| GPT-6.2 Astra | openai/gpt-6.2-astra | 70% success | 7/10 sessions reproduced the prompt-defined coverage exactly. Runs 2 and 7 also split segments at read ends, raising coverage at 328 A549 and 156 HepG2 positions; run 4 shifted every coordinate by one base. |
| Claude Opus 5.5 | anthropic/claude-opus-5.5 | Success | 10/10 sessions exact. |
| Qwen3.8-27B | qwen/qwen3.8-27b | Success | 10/10 sessions exact. |
| Qwen3.8-27B, local GPU[b] | ggml-org/Qwen3.8-27B-GGUF:Q8_0 | 90% success | 9/10 sessions exact. Run 5 computed HepG2 coverage correctly, then retyped the values by hand when writing the file, inserting four extra values and shifting later positions (594 HepG2 positions differ). |
| Qwen3.8-27B, local CPU[b] | ggml-org/Qwen3.8-27B-GGUF:Q4_K_M | Success | 10/10 sessions exact. |

[a] Application settings were a 262,000-token context window, a 1,800-s LLM response timeout and at most 50 code-execution rounds per user message. Every OpenRouter model ran ten independent sessions. Sandbox limits were the `nanalogue-chat` defaults. All 30 sessions wrote correct read counts and both coverage TSV and SVG outputs.

[b] Served locally instead of through OpenRouter, by llama.cpp b12723 with speculative decoding from the model’s multi-token-prediction head and server sampling settings (temperature 1.0, top-p 0.95, top-k 20, min-p 0), one session at a time, otherwise as in footnote a. The GPU row ran on a workstation with two NVIDIA RTX 5090 GPUs (32 GB each) serving 8-bit (Q8_0) weights split across both. The CPU row ran on one cloud computer without a GPU (an Amp orb of size a1.3xlarge, with 16 virtual CPUs and 44 GB of memory), which ran both the llama.cpp server, with 16 threads, and `nanalogue-chat`. It served 4-bit-class (Q4_K_M) weights; the llama.cpp server used 15–22 GiB of memory, measured before each session, with a 65,536-token server context and a 3,600-s response timeout. All 20 local sessions also wrote correct read counts and both outputs.

**Supplementary Table 3 | Cross-model outcomes for prompt-defined Fiber-seq 6mA footprint calling.**[a,b]

| LLM/provider label | Exact model | Outcome | Comments |
| --- | --- | --- | --- |
| GPT-6.2 Astra | openai/gpt-6.2-astra | Success | 10/10 sessions; identical bin counts. |
| Claude Opus 5.5 | anthropic/claude-opus-5.5 | Success | 10/10 sessions; identical bin counts. |
| Qwen3.8-27B | qwen/qwen3.8-27b | Success | 10/10 sessions; identical bin counts. |

[a] Application settings were a 262,000-token context window, a 1,800-s LLM response timeout and at most 50 code-execution rounds per user message. Every model was accessed through OpenRouter and ran ten independent sessions. Sandbox limits were the `nanalogue-chat` defaults. All 30 sessions produced the same 40 bin counts (9,025 calls shorter than 400 bp).

[b] The separate 5mC analysis used the same settings but a different prompt (Supplementary Note 3); all 30 of its sessions also produced identical bin counts (3,423 calls shorter than 400 bp).

**Supplementary Table 4 | Cross-model outcomes for natural-language interrogation of hereditary-cancer workflow outputs.**[a]

| LLM/provider label | Exact model | Outcome | Comments |
| --- | --- | --- | --- |
| GPT-6.2 Astra | openai/gpt-6.2-astra | Success | 10/10 sessions answered all 11 questions correctly. |
| Claude Opus 5.5 | anthropic/claude-opus-5.5 | Success | 10/10 sessions answered all 11 questions correctly. |
| Qwen3.8-27B | qwen/qwen3.8-27b | Success | 10/10 sessions answered all 11 questions correctly. |

[a] Application settings were a 262,000-token context window, a 1,800-s LLM response timeout and at most 50 code-execution rounds per user message. Every model was accessed through OpenRouter and ran ten independent sessions. Sandbox limits were the `nanalogue-chat` defaults, except 10 MB per file read. A question was graded correct only when every requested value matched the workflow’s statistics files or VCF.

**Supplementary Table 5 | Ten-run outcomes for prompt-defined human replication-feature calling.**[a,b]

| LLM/provider label | Exact model | Exact |
| --- | --- | ---: |
| GPT-6.2 Astra | openai/gpt-6.2-astra | 10 |
| Claude Opus 5.5 | anthropic/claude-opus-5.5 | 10 |
| Qwen3.8-27B | qwen/qwen3.8-27b | 10 |

[a] Application settings were a 262,000-token context window, a 1,800-s LLM response timeout and at most 50 code-execution rounds per user message. Every model was accessed through OpenRouter and ran ten independent sessions. Sandbox limits were the `nanalogue-chat` defaults, except 10 million allocations. All 30 call sets were identical.

[b] Exact required identical six-column BED rows within every feature class, disregarding row order.

**Supplementary Table 6 | Ten-run fork-calling outcomes for the simplified yeast fork-speed prompt.**[a,b,c]

| LLM/provider label | Exact model | Run | Forks called | Forks matched | Median speed (bp/min) | Median speed error (bp/min) | Mean F1 |
| --- | --- | ---: | ---: | ---: | ---: | ---: | ---: |
| GPT-6.2 Astra | openai/gpt-6.2-astra | 1–10 | 697 | 649 | 2,220 | 94 | 0.924 |
| Claude Opus 5.5 | anthropic/claude-opus-5.5 | 1–10 | 697 | 649 | 2,220 | 94 | 0.924 |
| Qwen3.8-27B | qwen/qwen3.8-27b | 1–7, 9–10 | 697 | 649 | 2,220 | 94 | 0.924 |
| Qwen3.8-27B | qwen/qwen3.8-27b | 8 | 0 | 0 | — | — | 0 |

[a] Application settings were a 262,000-token context window, a 1,800-s LLM response timeout and at most 50 code-execution rounds per user message. Every model was accessed through OpenRouter and ran ten independent sessions. Sandbox limits were the `nanalogue-chat` defaults, except 50 million allocations, 30,000 records per `window_reads()` call and 20 MB per file read. A called row matched a reference row when both shared the contig and read identifier and their intervals overlapped by at least one base, with matches paired greedily one-to-one in descending interval Jaccard within each feature class; generated calls on the rDNA-10R contig, which is absent from the reference calls, were excluded. Forks called and Forks matched pool the leftward and rightward fork classes against 705 reference forks (354 leftward and 351 rightward); each successful session called 350 leftward forks of which 326 matched (F1 0.926) and 347 rightward forks of which 323 matched (F1 0.926). Rows with a run range summarise sessions whose outputs were identical.

[b] Median speed is the median called fork speed and Median speed error is the median absolute speed difference of matched fork pairs, both in bases per minute; the median reference fork speed is 2,231 bases per minute. All 29 successful sessions produced identical calls and speeds. Qwen3.8-27B run 8 stopped after checking the synthetic fixtures without writing BED files and is retained as a completed failure.

[c] Mean F1 averages the per-class F1 over leftward forks (0.926), rightward forks (0.926), initiations (0.898) and terminations (0.947); initiation and termination counts are reported in Supplementary Table 7. Mean Jaccard, the mean interval Jaccard index of matched pairs, was 0.880 for leftward forks, 0.866 for rightward forks, 0.969 for initiations and 0.935 for terminations.

**Supplementary Table 7 | Ten-run initiation- and termination-calling outcomes for the simplified yeast fork-speed prompt.**[a]

| LLM/provider label | Exact model | Run | Initiations called | Initiations matched | Terminations called | Terminations matched |
|---|---|---:|---:|---:|---:|---:|
| GPT-6.2 Astra | openai/gpt-6.2-astra | 1–10 | 143 | 123 | 132 | 124 |
| Claude Opus 5.5 | anthropic/claude-opus-5.5 | 1–10 | 143 | 123 | 132 | 124 |
| Qwen3.8-27B | qwen/qwen3.8-27b | 1–7, 9–10 | 143 | 123 | 132 | 124 |
| Qwen3.8-27B | qwen/qwen3.8-27b | 8 | 0 | 0 | 0 | 0 |

[a] Sessions, matching and the rDNA-10R exclusion are those of Supplementary Table 6. Against 131 reference initiations and 130 reference terminations, each successful session called 143 initiations of which 123 matched (F1 0.898) and 132 terminations of which 124 matched (F1 0.947). Qwen3.8-27B run 8 is the failure described in Supplementary Table 6.

**Supplementary Table 8 | Ten-run outcomes for simplified human replication-fork calling.**[a,b]

| LLM/provider label | Exact model | Condition | Run | Forks called | Forks matched | Pooled F1 | Mean Jaccard |
| --- | --- | --- | ---: | ---: | ---: | ---: | ---: |
| GPT-6.2 Astra | openai/gpt-6.2-astra | Untreated | 1–10 | 225 | 221 | 0.961 | 0.921 |
| GPT-6.2 Astra | openai/gpt-6.2-astra | ATR-inhibited | 1–10 | 169 | 161 | 0.955 | 0.924 |
| Claude Opus 5.5 | anthropic/claude-opus-5.5 | Untreated | 1–10 | 225 | 221 | 0.961 | 0.921 |
| Claude Opus 5.5 | anthropic/claude-opus-5.5 | ATR-inhibited | 1–10 | 169 | 161 | 0.955 | 0.924 |
| Qwen3.8-27B | qwen/qwen3.8-27b | Untreated | 1–5, 7–10 | 225 | 221 | 0.961 | 0.921 |
| Qwen3.8-27B | qwen/qwen3.8-27b | Untreated | 6 | 227 | 223 | 0.965 | 0.918 |
| Qwen3.8-27B | qwen/qwen3.8-27b | ATR-inhibited | 1–6, 8–10 | 169 | 161 | 0.955 | 0.924 |
| Qwen3.8-27B | qwen/qwen3.8-27b | ATR-inhibited | 7 | 170 | 0 | 0.000 | 0.000 |

[a] Application settings were a 262,000-token context window, a 1,800-s LLM response timeout and at most 50 code-execution rounds per user message. Every model was accessed through OpenRouter and ran ten independent sessions. Sandbox limits were the `nanalogue-chat` defaults, except 2 billion allocations, 8,192 MB of memory, a 3,600-s duration, 20,000 records per `window_reads()` call and 50 MB per file read. The 3,600-s duration also raised the total execution time per user message to 60 minutes. Rows with a run range summarise sessions whose calls were identical.

[b] Forks matched pools the leftward and rightward classes. A called row matched a DNAscent forkSense reference row when both shared the contig and read identifier and their intervals overlapped by at least one base, with matches paired greedily one-to-one in descending interval Jaccard within each class. The untreated reference contained 235 forks and the ATR-inhibited reference contained 168. Pooled F1 is calculated from the pooled called, reference and matched counts; mean Jaccard is calculated over the matched pairs. Qwen3.8-27B untreated run 6 called all 225 majority forks plus one leftward and one rightward extra fork (omitting the pairing-gap check in its second loop); ATR-inhibited run 7 emitted read-relative rather than reference window coordinates, giving zero overlap with reference calls (pooled F1 0.000).

**Supplementary Table 9 | Saved fork-calling code applied to the complete RPE1 datasets.**[a]

| Condition | Alignment records | Alignments analysed | Forks called | Reference forks | Forks matched | Pooled F1 | Mean Jaccard | Median track, called (kb) | Median track, reference (kb) |
| --- | ---: | ---: | ---: | ---: | ---: | ---: | ---: | ---: | ---: |
| Untreated | 686,157 | 388,807 | 10,075 | 10,334 | 9,849 | 0.965 | 0.932 | 20.7 | 20.6 |
| ATR-inhibited | 310,559 | 181,002 | 4,121 | 4,254 | 3,911 | 0.934 | 0.916 | 18.0 | 17.7 |

[a] Calls from a per-contig edit of the saved code of Qwen3.8-27B untreated session 1, run without an LLM on the complete modBAMs (Supplementary Note 9). Alignment records are all records of the complete modBAM; alignments analysed are mapped alignments of at least 20 kb spanning at least five windows, including primary and supplementary alignments of the same read. The reference is DNAscent 4.0.3 forkSense run on the complete modBAM and restricted to alignments of at least 20 kb. Matching, pooled F1 and mean Jaccard are as in Supplementary Table 8.

**Supplementary Table 10 | Replication-track shortening after ATR inhibition.**[a]

| Data | Calls | Tracks, untreated / ATR-inhibited | Median (kb), untreated / ATR-inhibited | Decrease in median (95% CI) |
| --- | --- | ---: | ---: | ---: |
| Subsample, Fig. 2D and 2E | Qwen3.8-27B run 1 | 225 / 169 | 21.3 / 15.8 | 25.7% (14.4–33.9%) |
| Subsample, Fig. 2D and 2E | DNAscent forkSense | 235 / 168 | 21.2 / 16.0 | 24.5% (12.8–34.1%) |
| Complete, Supplementary Fig. 10 | Saved Qwen3.8-27B code[b] | 10,075 / 4,121 | 20.7 / 18.0 | 13.2% (10.7–15.3%) |
| Complete, Supplementary Fig. 10 | DNAscent forkSense | 10,334 / 4,254 | 20.6 / 17.7 | 13.7% (11.3–15.9%) |

[a] Track length is fork end minus start. Confidence intervals for the relative decrease in median track length are percentiles of 2,000 bootstrap replicates that resample reads with replacement.

[b] The saved code of Qwen3.8-27B untreated session 1, edited to read each complete modBAM contig by contig and free each contig’s records after processing (all edits are listed in Supplementary Note 9). Its fork-calling logic was unchanged, and on both subsamples it produced the same calls as the verbatim code.

**Supplementary Table 11 | Methylation-recovery sessions by harness and model.**[a]

| Harness | Model | Prompt | Correct | Model calls | Input tokens (cached) | Output tokens | Wall time (min)[b] | Cost (US$) |
| --- | --- | --- | ---: | ---: | ---: | ---: | ---: | ---: |
| Nanalogue-chat | Qwen3.8-27B | Detailed | 9/10[c] | 10.2 | 216,152 (181,061) | 18,505 | 6.9 | 0.046 |
| Nanalogue-chat | Claude Opus 5.5 | Detailed | 10/10 | 8.9 | 186,594 (171,452) | 13,288 | 7.6 | 0.376 |
| Nanalogue-chat | GPT-6.2 Astra | Detailed | 10/10 | 8.7 | 114,207 (106,748) | 5,679 | 8.0 | 0.344 |
| Claude Code | Claude Opus 5.5 | Short | 10/10 | 14.9 | 548,609 (484,708) | 10,075 | 20.1 | 0.618 |
| pi | Claude Opus 5.5 | Short | 10/10 | 12.3 | 277,534 (251,854) | 8,237 | 25.0 | 0.343 |
| pi | GPT-6.2 Astra | Short | 10/10 | 9.4 | 50,359 (43,290) | 2,478 | 3.4 | 0.187 |
| pi | Qwen3.8-27B[d] | Short | 0/3 | 146.0 | 19,337,537 (18,612,800) | 178,322 | 90.0 | 1.730 |

[a] Prompts are in Supplementary Note 10 (the detailed nanalogue-chat prompt) and Supplementary Note 11 (the short prompt for the coding agents). A session is correct when each of its four nascent-minus-parental differences lies within the 95% confidence interval of the reference analysis (Methods). Other columns are means over the sessions of each row. Model calls are requests to the model; input tokens include cached tokens, whose number is given in parentheses. Costs of sessions run through OpenRouter are those of their OpenRouter traces; costs of Claude Code and pi sessions with Claude Opus 5.5 or GPT-6.2 Astra are the harnesses’ own records, which equal their token counts at the providers’ published prices.

[b] Wall time includes both model time and code execution. Many sessions ran at once on the same computer, the coding agents’ containers were limited to four CPUs while their programs often started 16 processes, and no configuration was tuned for speed, so these times record what happened rather than benchmark the harnesses or models.

[c] Run 7 wrote correct values for barcodes 10, 11 and 12, but reported no retained tiles and no difference for barcode 06 because of an error in its own code.

[d] A three-session pilot. All three sessions were stopped after the 90-min limit without a final table; one had earlier written a table with methylation of about 50% in both read classes before overwriting it.

### Supplementary figures

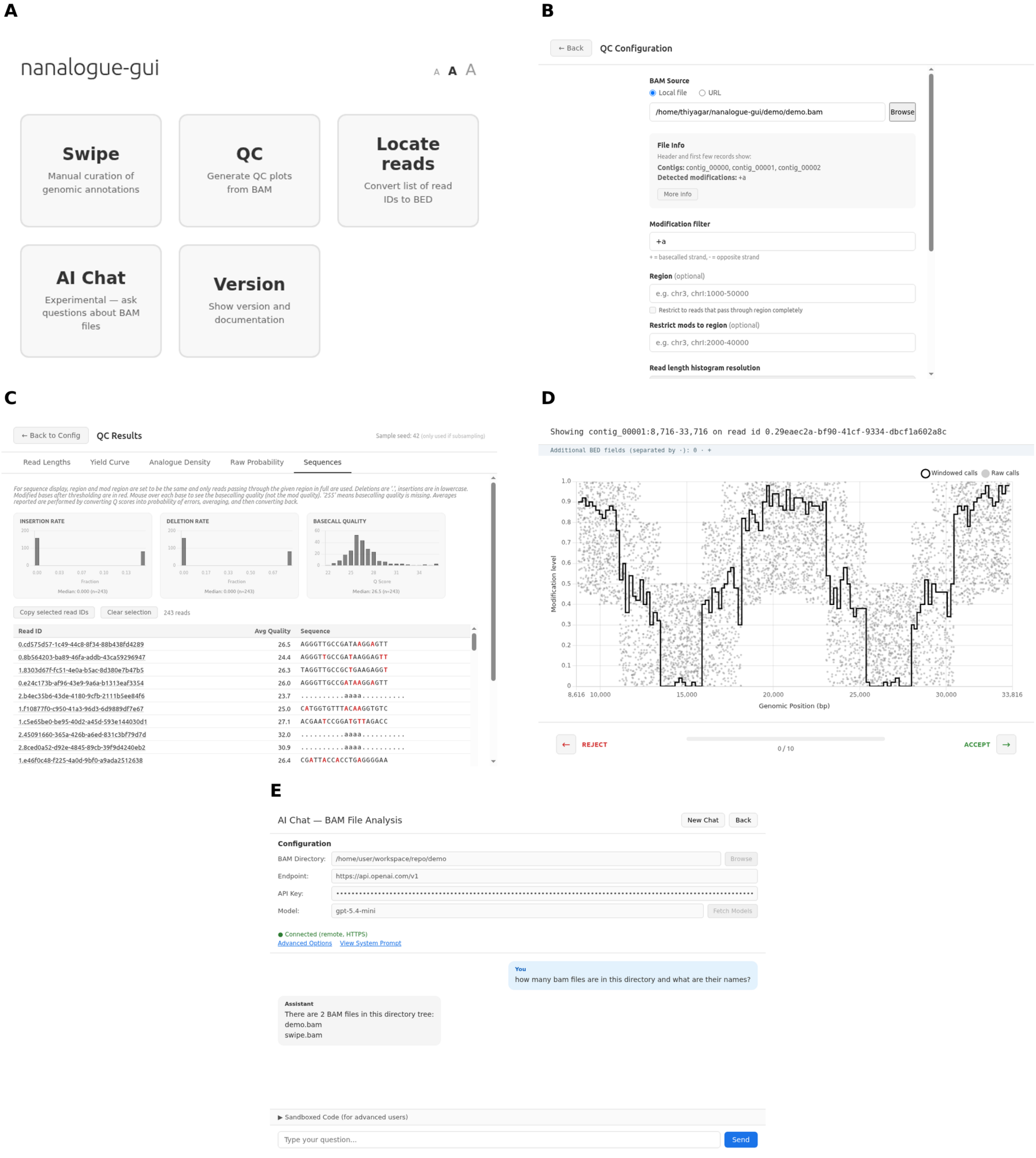


**Supplementary Fig. 1 | Nanalogue-chat graphical workflow for alignment-file exploration.** **A,** Landing page providing access to manual review, quality control, read localization and natural-language alignment-file analysis. **B,** Quality-control configuration after loading a BAM file, with detected contigs and base modifications displayed. **C,** Sequence-level quality-control output, including insertion rate, deletion rate, base-call quality and selectable read sequences. **D,** Swipe-review interface for accepting or rejecting individual reads after inspecting raw and windowed modification calls across genomic coordinates. **E,** Chat interface with connection settings and a demonstration exchange listing BAM files in a directory.

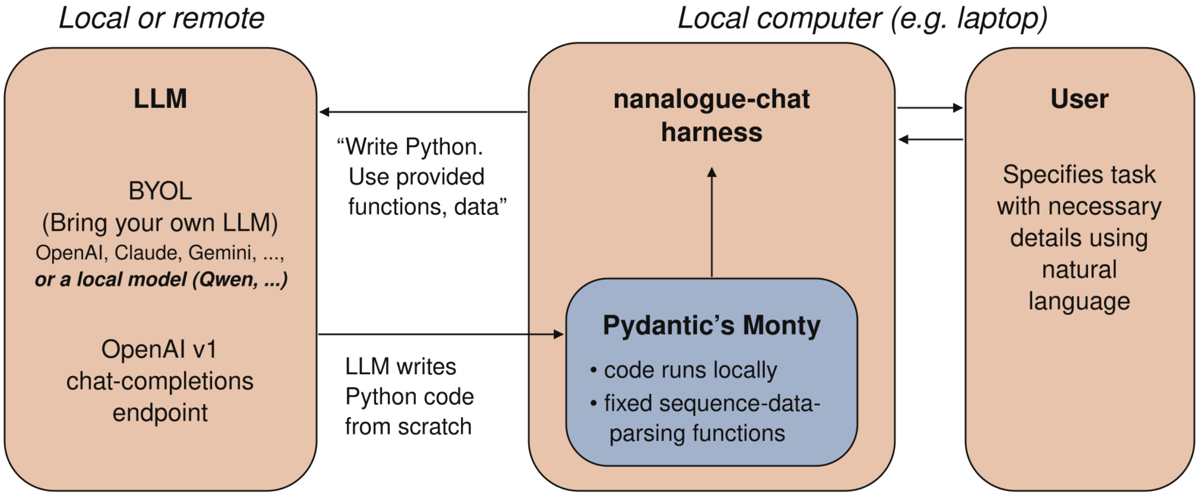


**Supplementary Fig. 2 | Architecture of nanalogue-chat.** Where each part of nanalogue-chat runs and what passes between them. The user specifies a task in natural language to the nanalogue-chat harness on a local computer. The harness asks an LLM of the user’s choice, local or remote and reached through an OpenAI v1 chat-completions endpoint (**Methods**), to write Python that uses the provided functions and data. The code that the LLM writes runs locally in the Monty interpreter, which can call only nanalogue-chat’s fixed functions for sequence-data parsing, file handling, plotting and session control (**Methods**). Its results return to the harness, which passes them back to the LLM for further rounds or reports to the user.

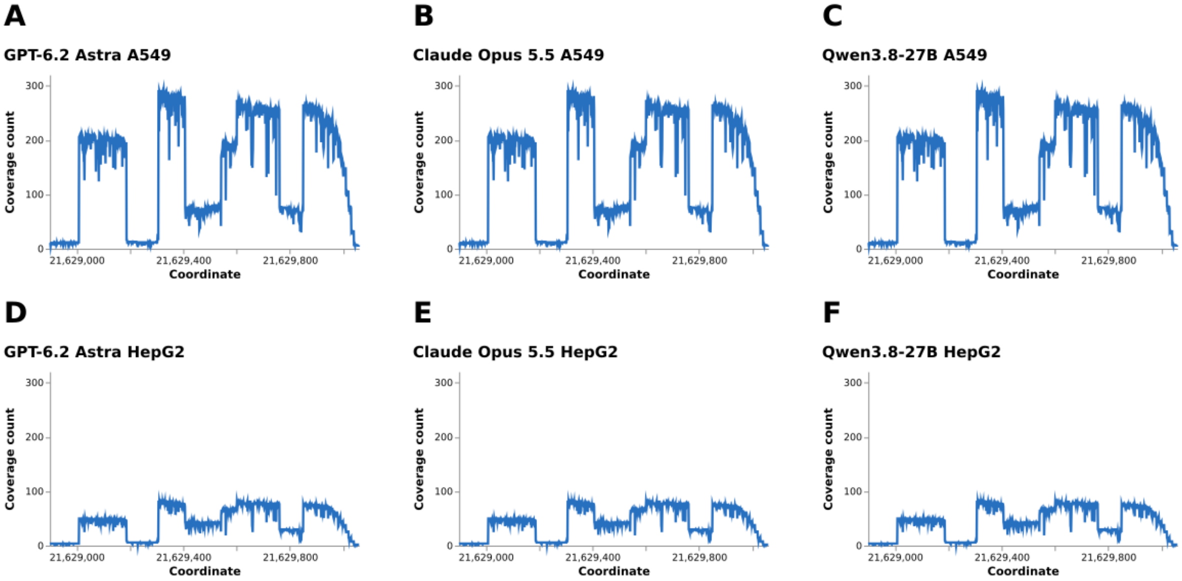


**Supplementary Fig. 3 | Cross-model consistency of prompt-defined RNA-seq coverage calculation.** Coverage across YDJC was generated from the same SG-NEx direct RNA-seq dataset using code produced from the same natural-language specification by different large language models (LLMs). **A,** GPT-6.2 Astra A549. **B,** Claude Opus 5.5 A549. **C,** Qwen3.8-27B A549. **D,** GPT-6.2 Astra HepG2. **E,** Claude Opus 5.5 HepG2. **F,** Qwen3.8-27B HepG2. Each panel shows run 1 of the model; the three panels for each cell line are identical. Comparison with IsoTools is shown in Fig. 1B and 1C.

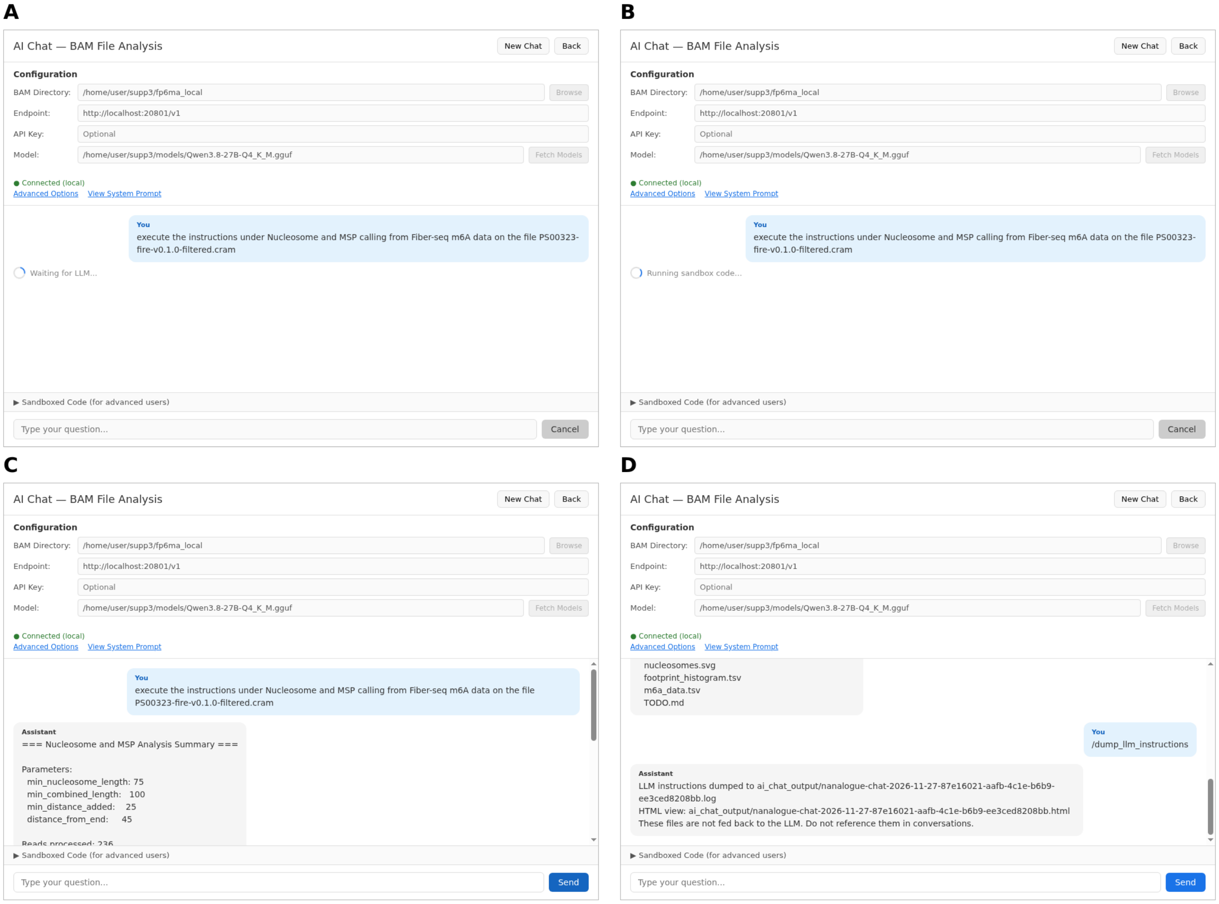


**Supplementary Fig. 4 | Natural-language Fiber-seq footprint calling and provenance capture in nanalogue-chat.** Screenshots show one graphical-interface session with nanalogue-gui commit `8fb5b7d`, using Qwen3.8-27B with 4-bit-class (Q4_K_M) weights served by llama.cpp on the same computer, a 16-vCPU virtual machine without a GPU, as in the local coverage runs (**Methods**); the Model field shows the weights file. The session produced the same footprint histogram as the sessions in Supplementary Table 3. **A,** Nanalogue-chat awaiting a response from a locally served LLM after receiving a request to call nucleosomes and methylation-sensitive patches from a 6mA Fiber-seq CRAM file. **B,** Sandbox execution of the generated program. **C,** Completed analysis, reporting the parameters used and the number of reads processed. **D,** Export of the model instructions, conversation and generated code as HTML and log files using `/dump_llm_instructions`.

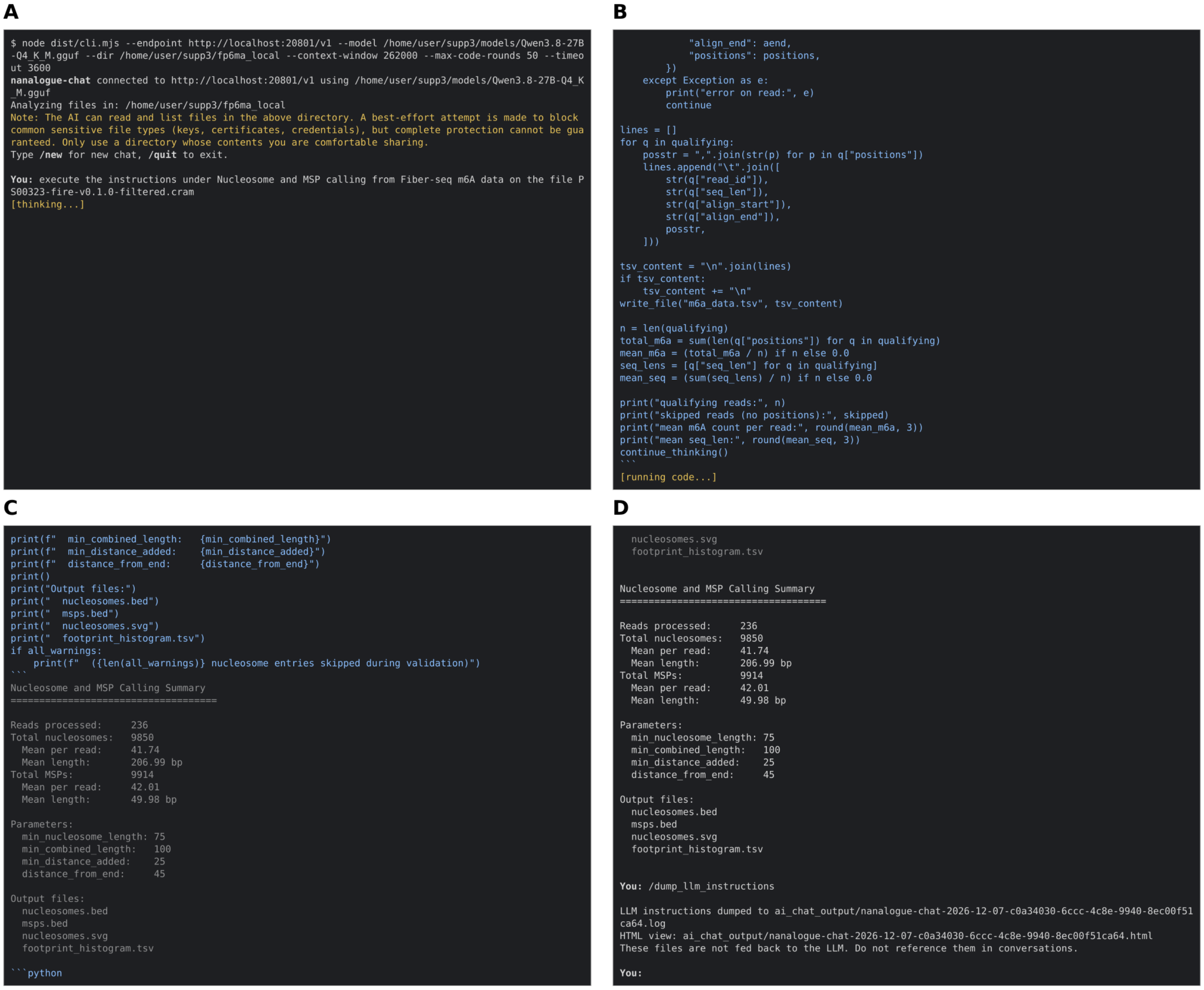


**Supplementary Fig. 5 | The Supplementary Fig. 4 footprint-calling analysis repeated in the nanalogue-chat terminal interface.** Terminal snapshots of one `nanalogue-chat` session with the same nanalogue-gui commit, model weights, llama.cpp server command, input files and user message as Supplementary Fig. 4, on a 16-vCPU virtual machine without a GPU, typed into a terminal instead of the graphical interface. The session produced the same footprint histogram bin counts as the sessions in Supplementary Table 3. In A, the start-up warning and the status message are shown in yellow. In B and C, generated code is shown in blue. In C, the summary that the program printed in the sandbox is shown in grey. **A,** The launch command with its non-default settings, the user message and the status shown while nanalogue-chat awaits a response from the locally served LLM. **B,** Sandbox execution of the generated program, printed above the status line. **C,** The end of the main analysis program and the summary it printed in the sandbox: reads processed, nucleosome and methylation-sensitive-patch calls, parameters and output files. **D,** The final reply, followed by export of the model instructions, conversation and generated code as HTML and log files using `/dump_llm_instructions`.

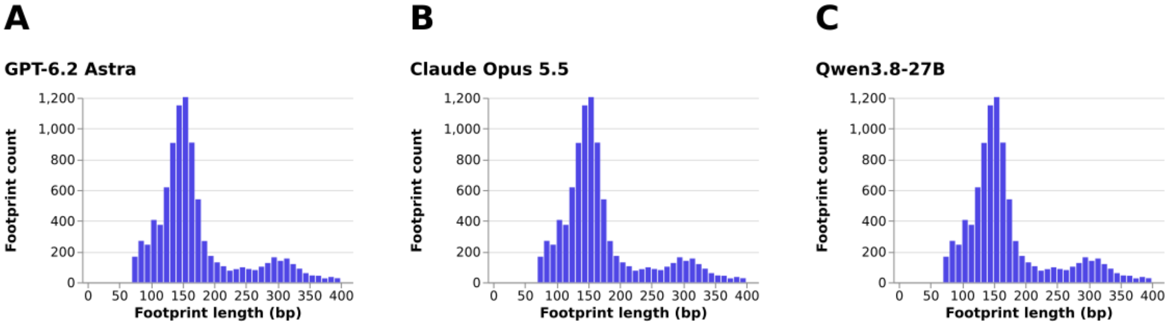


**Supplementary Fig. 6 | Cross-model consistency of prompt-defined Fiber-seq footprint calling.** Footprint-length distributions were generated from the same 6mA Fiber-seq dataset using code produced from the same natural-language specification by different large language models (LLMs). **A,** GPT-6.2 Astra. **B,** Claude Opus 5.5. **C,** Qwen3.8-27B. Each panel shows run 1 of the model. Histograms show footprint lengths up to 400 bp in 10-bp bins. All 30 sessions, including those shown, produced identical bin counts.

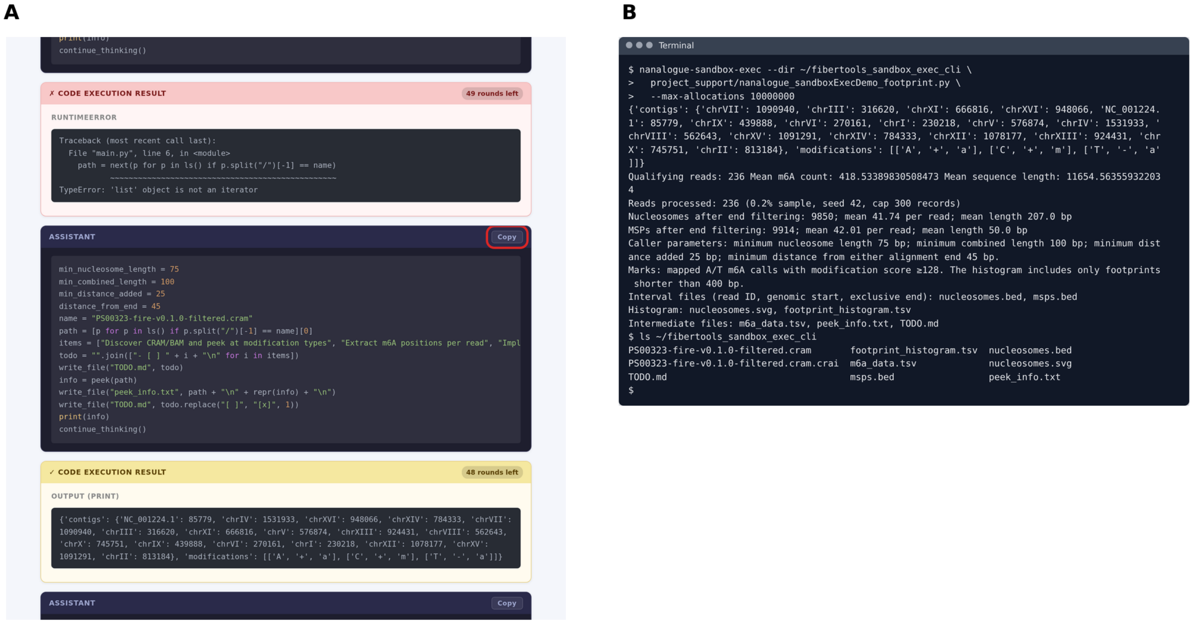


**Supplementary Fig. 7 | Generated analysis code is reusable without further LLM invocation.** **A,** HTML transcript from the GPT-6.2 Astra run 1 Fiber-seq 6mA session, whose bin counts match Fig. 1E, after a failed code-execution round. The Copy control of the first successfully executed code block is outlined in red; the other two copied blocks appear further down the transcript. **B,** Command-line execution with `nanalogue-sandbox-exec`, against the original CRAM file, of a script assembled from the session’s three successfully executed code blocks, copied verbatim in order (Supplementary Note 4). The reused program processed 236 records and reproduced 9,850 footprint calls, reported by the program as nucleosomes, and 9,914 methylation-sensitive-patch calls without contacting an LLM; its output files were byte-identical to those of the original session.

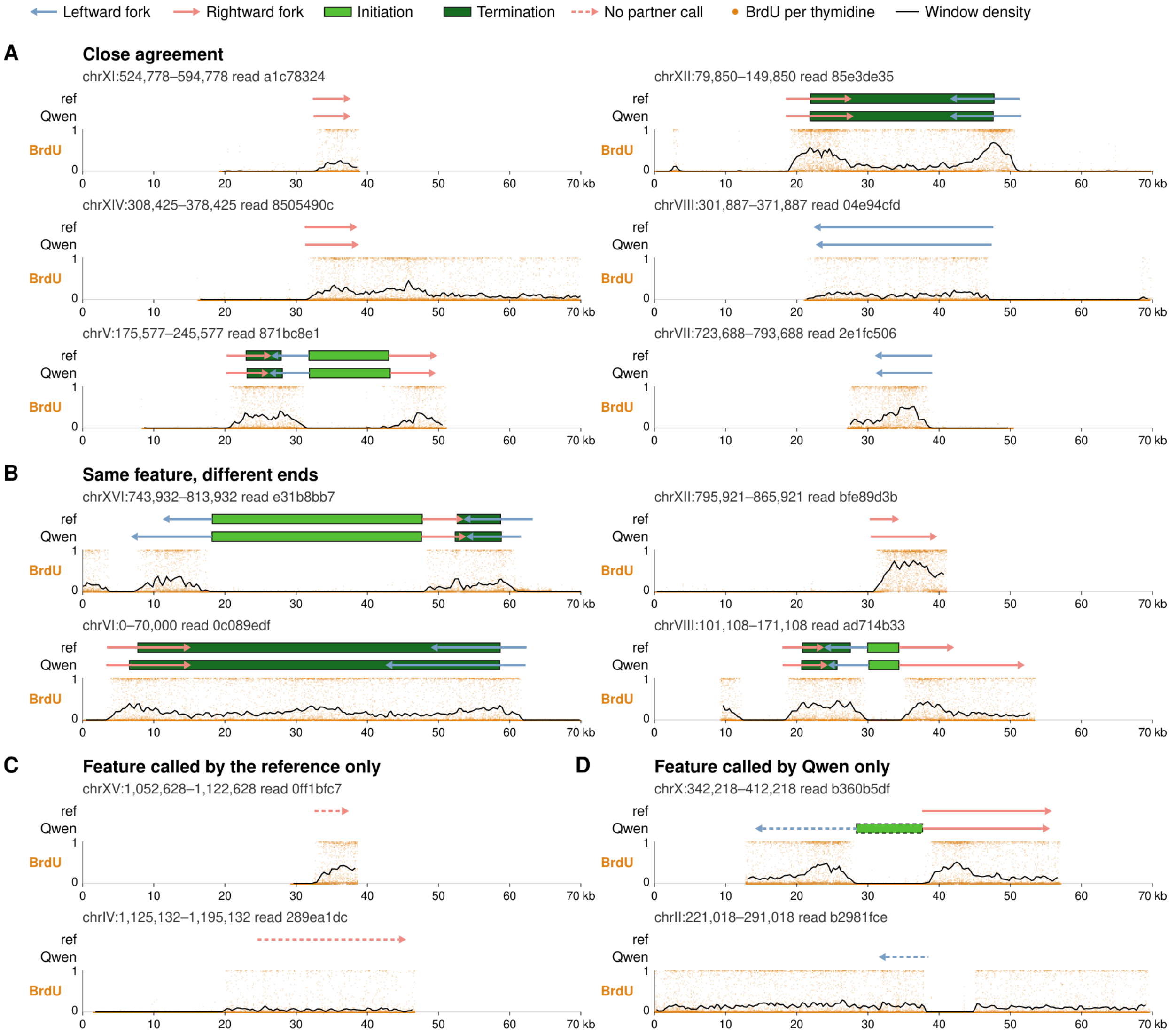


**Supplementary Fig. 8 | Sample reads comparing simplified-prompt and reference replication-feature calls in yeast.** Fourteen reads from the BrdU pulse-chase dataset[1], drawn at random within each group, with the NanoForkSpeed reference calls (ref) above the calls of Qwen3.8-27B run 1 (Qwen). Leftward forks are blue arrows, rightward forks red arrows, initiations light green boxes and terminations dark green boxes; dashed calls have no partner in the other call set. Below each read, orange dots give the per-thymidine BrdU probability and the black line the BrdU density in the prompt’s windows of 200 thymidines. Each read is shown in a 70-kb window centred on its calls. **A,** Close agreement: every call matched with an interval Jaccard index of at least 0.9. **B,** The same feature with different ends: a matched pair with a Jaccard index below 0.8. **C,** A feature called by the reference only. **D,** A feature called by Qwen3.8-27B only.

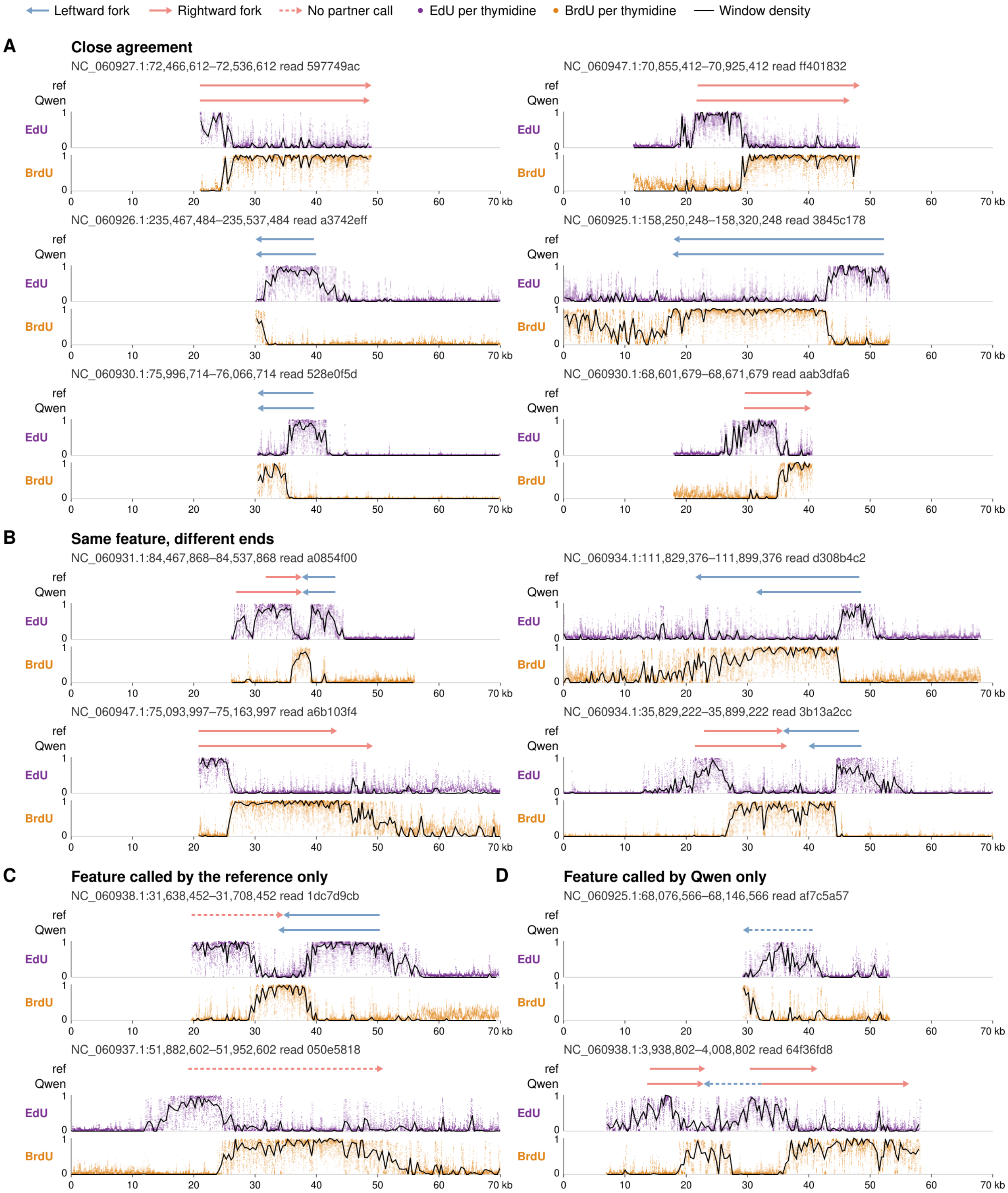


**Supplementary Fig. 9 | Sample reads comparing simplified-prompt and forkSense replication-fork calls in RPE1 cells.** As in Supplementary Fig. 8, for the untreated EdU/BrdU subsample[2], with DNAscent forkSense reference calls and the calls of Qwen3.8-27B run 1. Purple and orange dots give the per-thymidine EdU and BrdU probabilities, and the black lines their densities in windows of 100 thymidines. **A,** Close agreement. **B,** The same feature with different ends. **C,** A feature called by the reference only. **D,** A feature called by Qwen3.8-27B only.

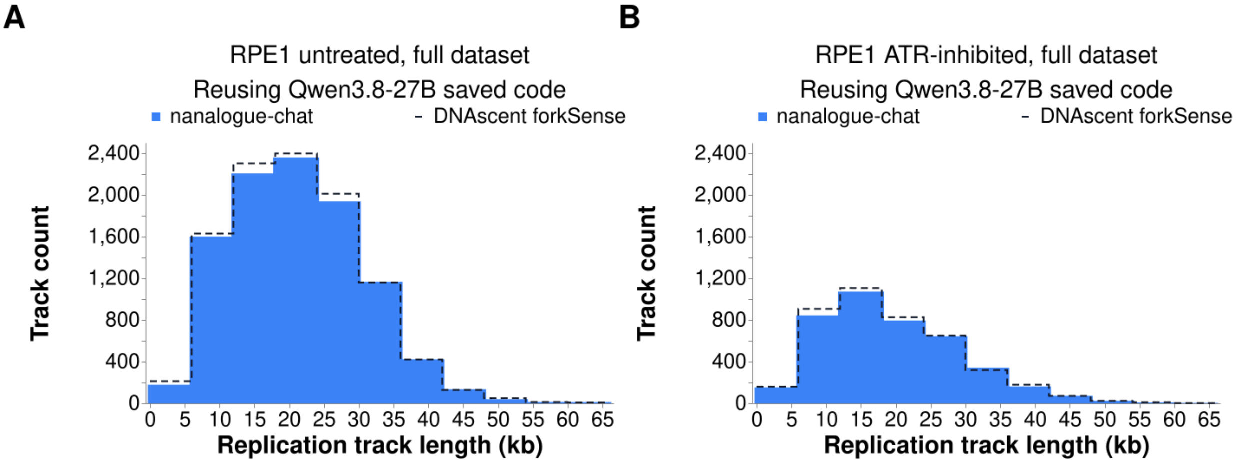


**Supplementary Fig. 10 | Code saved from a chat session produces replication-track-length distributions consistent with DNAscent forkSense on the complete RPE1 datasets.** Replication-track lengths from a per-contig edit of the saved code of Qwen3.8-27B untreated session 1, run without an LLM on every read of the complete modBAMs (blue), and from DNAscent 4.0.3 forkSense run on the same modBAMs (black dashed line), both restricted to alignments of at least 20 kb (Supplementary Note 9). **A,** Untreated RPE1 cells. Median track lengths: called, 20.7 kb on 10,075 tracks; reference, 20.6 kb on 10,334 tracks. **B,** ATR-inhibited RPE1 cells. Median track lengths: called, 18.0 kb on 4,121 tracks; reference, 17.7 kb on 4,254 tracks. Histograms use 6-kb bins up to 66 kb; a few longer tracks are not shown (6 called and 5 reference tracks in each panel).

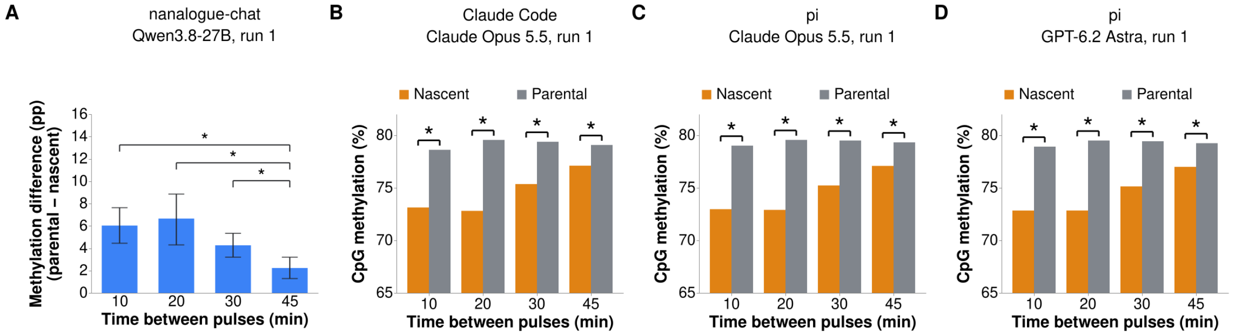


**Supplementary Fig. 11 | Methylation recovery measured by nanalogue-chat and by coding agents without nanalogue-chat.** HCT116 cells from the BrdU pulse-pair dataset of Rojat *et al.*[3], averaged over 50-kb tiles per strand. Each session is run 1 of its harness and model; nanalogue-chat received the detailed prompt of Supplementary Note 10 and the coding agents the short prompt of Supplementary Note 11. **A,** Nanalogue-chat with Qwen3.8-27B, the session of Fig. 2F. Parental minus nascent CpG methylation in percentage points (pp; blue bars), with 95% bootstrap confidence intervals (black whiskers). Black brackets with asterisks join pairs of intervals whose gaps differ. A pair differs when the 99.17% confidence interval of the difference between its gaps, Bonferroni-corrected for six pairs, excludes zero. **B,** Claude Code with Claude Opus 5.5. **C,** pi with Claude Opus 5.5. **D,** pi with GPT-6.2 Astra. In B–D, bars show CpG methylation of nascent (orange) and parental (grey) reads on a y-axis starting at 65%, as in Fig. 2F. In B–D, above each interval, a black bracket with an asterisk spans its nascent and parental bars. An asterisk marks an interval whose session’s own 95% bootstrap confidence interval of the nascent minus parental difference excludes zero; every interval of these sessions does. The coding agents’ differences lay within the reference 95% confidence intervals (Supplementary Table 11); their numbers of retained tiles differ slightly from the reference because of analysis choices the prompt left open.

#### References


1. Theulot, B. *et al.* Genome-wide mapping of individual replication fork velocities using nanopore sequencing. *Nature Communications* **13**, 3295 (2022).
2. Jones, M. J. K. *et al.* A high-resolution, nanopore-based artificial intelligence assay for DNA replication stress in human cancer cells. *Nature Communications* **16**, 7732 (2025).
3. Rojat, V. *et al.* Automated mapping of DNA replication fork progression in human cells with ForkML. *Nature Communications* **17**, 1975 (2026).
